# Engage-and-release visits to transcriptional clusters enable hyperactivation of zygotic genes

**DOI:** 10.64898/2026.11.29.770050

**Authors:** Irina Wachter, Aaron Gadzekpo, Roshan Prizak, Ewa Anna Oprzeska-Zingrebe, Agnieszka Pancholi, Tim Klingberg, Süheyla Eroğlu-Kayıkçı, Elisa Kämmer, Vasily Zaburdaev, Lennart Hilbert

## Abstract

Enhancer–promoter contacts implement the control logic of developmental gene expression. Cohesin-mediated loop extrusion is thought to establish such contacts, yet stem cells and embryos maintain enhancer–promoter networks largely without it. Super-enhancer-associated transcriptional clusters enriched in RNA polymerase II (Pol II) may mediate such contacts. We imaged eight genes interacting with such clusters across five stages of zebrafish germ layer specification. Across 40 gene-stage combinations, Pol II recruitment predicted closer gene–cluster approach, and transcriptional activity greater distance. Pseudo-time reconstruction suggested that highly induced genes adhere to clusters, until activation triggers release. Polymer simulations reproduced this engage-and-release mechanism when gene-adjacent high-affinity chromatin and activation-induced repulsion from clusters were assumed. Genome-wide analysis supported this model and revealed that enhancer-like chromatin at genes accompanies cluster contact, and H3K4me3 activation. Engage-and-release may thus explain cohesin-independent hyperactivation of zygotic genes in early development and, unlike cohesin-mediated looping, leads to genes moving away from enhancers upon activation.

## Introduction

In developing embryos, stem cells need to rapidly yet reliably modulate the activity of extensive sets of genes to correctly control cell fate decisions. The underlying control logic that instructs embryonic transcription relies heavily on enhancers. Enhancers are genomic elements that can bind transcription factors and exert control over target genes across large genomic distances by forming three-dimensional (3D) loops [85, 97, 91, 40, 119, 36, 139, 66]. Such loops occur predominantly within topologically associating domains (TADs), contiguous genomic regions spanning up to ≈1 Mb of sequence length. The formation of TADs is attributed to chromatin loop extrusion by the cohesin motor protein complex between convergent CTCF motifs at the domain boundaries [74, 108, 107]. Live-cell nanoscopy at distal-enhancer-regulated genes in mouse embryonic stem cells (mESCs) has since directly resolved promoter–enhancer encounters within about 100 nm, which are driven by cohesin-mediated loop extrusion and trigger a transcriptional burst [21]. In human and mouse embryos, however, TADs are only weakly defined immediately after fertilization and are established gradually over the first cleavage divisions [30, 60, 34, 19]. Acute degradation of cohesin in mESCs, a widely used model of mammalian embryonic pluripotency, left about 80% of enhancer–promoter contacts intact, while loops anchored at convergent CTCF motifs were lost [56]. The loops that persisted were predominantly promoter–enhancer and promoter–promoter contacts with a median size of about 100 kb. Transcription of the genes associated with the persisting loops remained largely unperturbed. Similar cohesin- and loop-extrusion-independent enhancer–promoter contacts and regulatory activity have also been observed upon depletion of the cohesin loader NIPBL [46, 1], during post-mitotic genome re-establishment [68, 1], and in human cells [124]. In two animal models of vertebrate embryonic development – medaka and zebrafish – cohesin-mediated, CTCF-anchored loops are not detectable until around the onset of gastrulation, after the initial cell fates are specified [59, 86, 134]. This survey illustrates that an extensive network of promoter–enhancer contacts exists in early embryos that is instructive for embryonic transcription, can bridge genomic distances well above 10 kb, and relies on complementary mechanisms other than cohesin-mediated loop extrusion.

A candidate mechanism for cohesin-independent looping is the formation of protein clusters on regulatory elements, indicated by a combination of sequencing and imaging techniques. Comprehensive 3D genome contact mapping by Hi-C showed early on that ≈ 30% of the identified loops bridge enhancer–promoter pairs in an activity-correlated fashion [108]. Most anchors of these loops are bound by CTCF and cohesin [108]. Acute degradation of cohesin then eliminated all loop domains, while compartment domains and histone marks persisted [107]. Despite the complete loss of loop domains, only a small minority of genes changed expression [107]. The loop anchors that survived cohesin degradation were enriched for super-enhancers, which co-localized into pairwise links and higher-order hubs within and across chromosomes [107]. Higher-resolution Micro-C in mESCs later resolved a large class of promoter–enhancer and promoter–promoter contacts that lack the CTCF and cohesin signature and largely persist after cohesin depletion [56]. Ligation-free contact mapping confirmed long-range and inter-chromosomal contacts between highly transcribed regions and super-enhancers in mESCs [4, 5, 104]. At the anchor points of such contacts, transcription factors, coactivators, RNA polymerase II (Pol II), and RNA are enriched [112, 135, 103, 70, 146]. Live-cell imaging directly revealed transcription factors and cofactors assembling on genomic elements, including super-enhancers, into dynamic clusters that transiently interact with active genes [25, 39, 82, 24]. In early embryos, clusters of pioneer factors such as Nanog or Zelda progressively mature by recruiting Pol II and coactivators, and serve as anchor points of long-range gene–enhancer contacts that precede and enable transcriptional activation during later cell fate specification [65, 22, 40, 57]. Clusters of transcriptional and regulatory machinery assembled on regulatory elements, here referred to as transcriptional clusters, thus emerge as a complement to loop extrusion for folding genomic loci into a looped 3D conformation [26, 15, 94, 109, 61, 129].

Whether such clusters can mechanically fold chromatin depends on their physical properties. For dense clusters enriched in the low-complexity domain proteins and coactivators involved in transcription control, liquid-like properties were shown [112, 24, 10, 41]. These properties support a conceptualization of chromatin-associated clusters as liquid-like phases interacting with specific genomic regions [54, 111, 80, 96]. Such clusters form specifically at regulatory genomic regions such as super-enhancers, involving typical epigenetic marks such as H3K27ac, and contribute to transcriptional activation [13, 44, 117, 27, 130, 51, 116, 141]. Condensates formed at super-enhancers can then act as “bridges” that draw genomic regions containing promoters and enhancers into a shared condensate, without requiring stable tethers formed by stoichiometric molecular interactions [148, 3]. Such condensate-mediated adhesion has been demonstrated experimentally, both for transcription factor condensates acting on DNA and between strands of chromatin [101, 84, 121, 145]. Prominent transcriptional clusters enriched in Pol II are a conserved feature of stem cells and progressively disperse during cell fate specification [24, 62]. These clusters form below the protein concentrations required for canonical liquid-liquid phase separation (LLPS). They arise by surface condensation at regulatory genomic regions, followed by a coalescence of the coated regions into a larger condensate that encloses the regulatory chromatin [93, 84, 118, 62]. The current state of research thus provides not only condensate-mediated adhesion as a biophysical mechanism for embryonic enhancer–promoter contacts but also specifies this two-step condensation as the regime of operation [52, 102].

Despite these findings and conceptual advances, direct evidence for condensate-mediated adhesion as a driver of gene regulation in a developing embryo remains sparse. Here, we combine single-locus imaging of 8 differentially regulated genes across 5 stages of early zebrafish development with pseudo-time reconstruction of gene–cluster visits, molecular dynamics simulations, and integrative bioinformatics. We find that individual embryonic genes enter, at defined developmental stages, into a state of transcriptional hyperactivation that is enabled by a two-step regulatory process at super-enhancer-associated transcriptional clusters. First, an enhancer-like, promoter-proximal region mediates adhesion of the induced gene to the cluster. Second, the high activator concentrations within the cluster drive transcriptional activation, which renders the gene body repulsive to the cluster. The gene is thereby released, and transcription proceeds once the gene has left the proximity of the cluster. For the zygotic genes studied here, transcriptional hyperactivation is thus achieved not by sustained contact with a super-enhancer-associated cluster, but by transient adhesion that is terminated by transcriptional activation itself. Genes can also activate without cluster contact. In these cases they do not reach comparable transcriptional output.

## Results

### Developmental changes in Pol II recruitment, transcriptional activity, and gene–cluster proximity are tightly coupled

To cover the transition from pluripotency to first cell type specification, we experimentally sampled 5 developmental stages covering zebrafish embryo germ layer induction (3.7–5.3 hpf by standard staging, see Fig. 1B). The protein-level abundance of CTCF increases following fertilization and is still climbing at 6 hpf (Fig. S1, using published proteomics data [28]). By contrast, the pioneer transcription factors Nanog, Pou5f3, and Sox19b plateau after 2 hpf; cohesin, Pol II and Mediator remain stable without detectable change (Fig. S1). In other words, the barrier protein CTCF that positions loop extrusion is still accumulating across our observation window while the proteins required for condensate-based contacts are already at steady abundance, justifying our focus on condensate-mediated adhesion as a driver of early zygotic gene regulation.

**Fig. 1:**
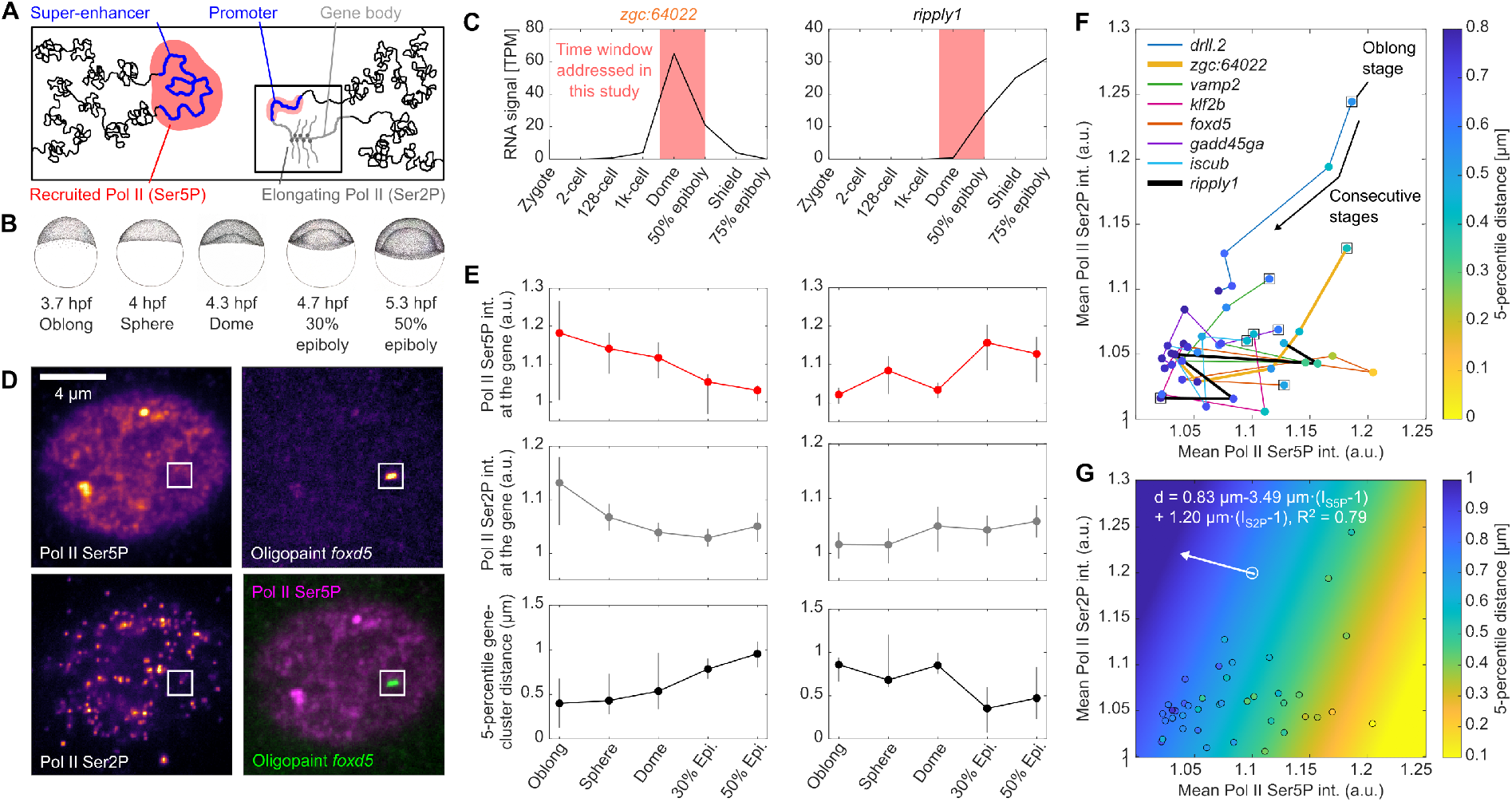
Microscopy-based assessment of transcriptional control state and gene–cluster visits over 5 stages of early embryonic development. A) Schematic illustration of the interaction of genes with super-enhancer-associated transcriptional clusters. B) Stages of zebrafish embryonic development assessed in this study. C) Transcript levels quantified by RNA-seq, in Transcripts Per Million (TPM). *zgc:64022* and *ripply1* shown to represent contrasting courses of zygotic transcript accumulation. For all 8 genes, see Fig. S2. D) Representative multi-channel micrograph showing a mid-nuclear optical section of a nucleus in a sphere-stage zebrafish embryo. The box highlights the oligopaint DNA FISH label indicating the location of the gene *foxd5*. E) Normalized fluorescence intensity for elongating RNA polymerase II (Pol II Ser2P) and for recruited RNA polymerase II (Pol II Ser5P) at the location of the genes *zgc:64022* and *ripply1* together with the 5-percentile gene–cluster distance (*d*, centroid-to-centroid distances relative to the nearest prominent Pol II cluster). Error bars are bootstrap 95% confidence intervals (500 resampling steps). Nuclei and gene detection counts see Tab. 2. Overview for all genes see Fig. S3 F) Overview map of Pol II Ser5P and Ser2P levels for all genes and stages. The oblong stage is marked with a box, and further stages for the same gene connected by color lines. The gene–cluster distance *d* is encoded in data point color. Nuclei and gene detection counts see Tab. 2. G) A linear, multi-variate fit approximates the gene–cluster distances *d* for all genes and stages: *d* = 0.83 µm + 1.20 µm·(*I_S_*_2_*_P_* − 1) − 3.49 µm·(*I_S_*_5_*_P_* − 1); *R*^2^ = 0.79, adjusted *R*^2^ = 0.78, RMSE = 0.089 µm, *F* (2, 37) = 69.2, *p* = 3 × 10*^−^*^13^. Coefficient 95% confidence intervals: *c_S_*_5_*_P_* −4.10 to −2.88 µm, *c_S_*_2_*_P_* +0.52 to +1.88 µm. See Fig. S5 for cross-validation. Bootstrap resampling of loci within each condition (500 resamples) preserved the sign of *c_S_*_5_*_P_* in 100% and of *c_S_*_2_*_P_* in 99.6% of replicates. White arrow indicates direction of steepest increase in *d*.

We assessed the proximity of genes to clusters by oligopaint DNA FISH. To capture a broad range of transcriptional control states occurring during this zygotic transition, we labeled 8 genes whose RNA transcripts are not detected prior to zygotic genome activation and undergo marked but mutually different changes in RNA levels (Fig. 1C, for all genes see Fig. S2). Additionally, we selected for a high promoter signal of serine-5-phosphorylated Pol II in published ChIP-seq data, indicative of genes subject to Pol II recruitment and pause control (Fig. S4). Oligopaint-labeled genes appeared as clearly defined spots (Fig. 1D). Image data affected by cross-talk or FISH background labeling were excluded on the basis of automated criteria (see Methods and Tab. 2.

**Tab. 1:**
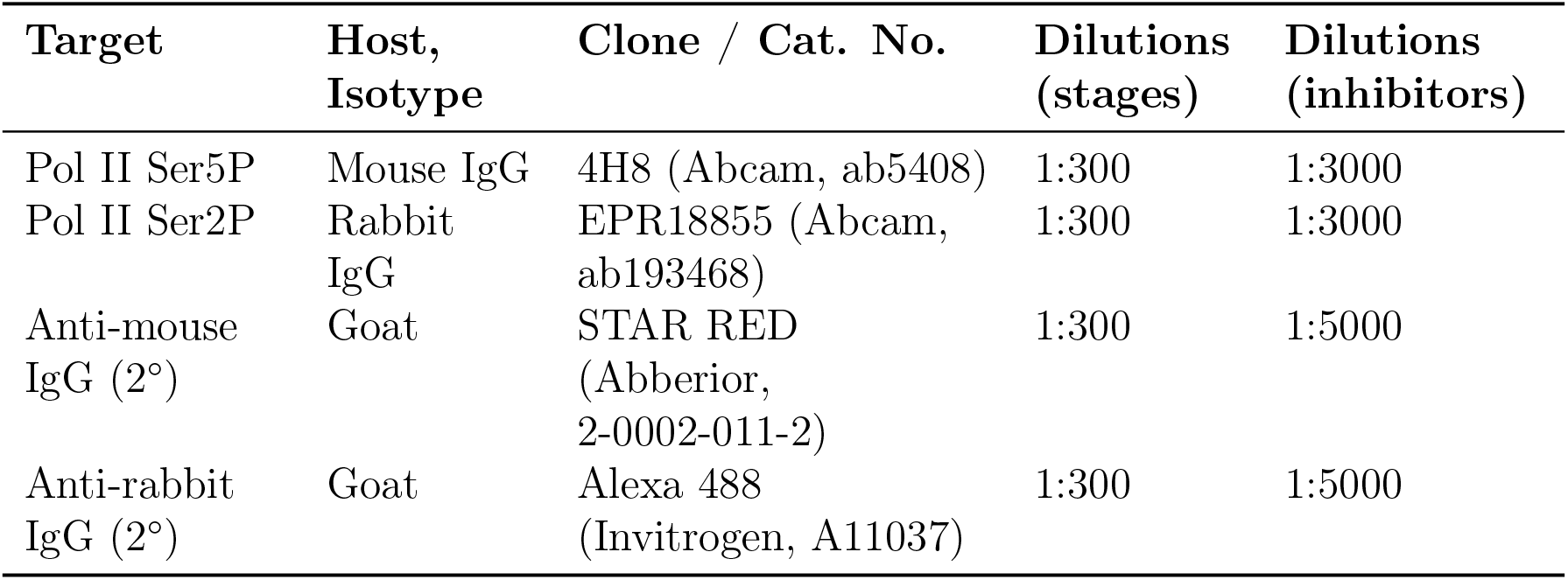
Antibody combination for Pol II Ser5P/Ser2P immunofluorescence combined with oligopaint DNA FISH, with dilution sets used across experiments.

**Tab. 2:** Number of analyzed nuclei and detected gene loci (oligopaint foci) per experimental condition, after quality control. A total of 743 of 937 acquired image stacks were retained.

| Stage | Gene | Nuclei | Gene loci |
|---|---|---|---|
| Oblong | *drll.2* | 129 | 200 |
| Oblong | *foxd5* | 169 | 182 |
| Oblong | *gadd45ga* | 126 | 189 |
| Oblong | *iscub* | 158 | 237 |
| Oblong | *klf2b* | 101 | 139 |
| Oblong | *ripply1* | 191 | 231 |
| Oblong | *vamp2* | 250 | 315 |
| Oblong | *zgc:64022* | 190 | 210 |
| Sphere | *drll.2* | 162 | 236 |
| Sphere | *foxd5* | 238 | 247 |
| Sphere | *gadd45ga* | 217 | 331 |
| Sphere | *iscub* | 135 | 224 |
| Sphere | *klf2b* | 123 | 155 |
| Sphere | *ripply1* | 219 | 291 |
| Sphere | *vamp2* | 282 | 283 |
| Sphere | *zgc:64022* | 272 | 344 |
| Dome | *drll.2* | 251 | 395 |
| Dome | *foxd5* | 252 | 315 |
| Dome | *gadd45ga* | 180 | 303 |
| Dome | *iscub* | 230 | 286 |
| Dome | *klf2b* | 197 | 248 |
| Dome | *ripply1* | 198 | 204 |
| Dome | *vamp2* | 260 | 276 |
| Dome | *zgc:64022* | 327 | 304 |
| 30% Epiboly | *drll.2* | 213 | 323 |
| 30% Epiboly | *foxd5* | 236 | 342 |
| 30% Epiboly | *gadd45ga* | 225 | 353 |
| 30% Epiboly | *iscub* | 149 | 205 |
| 30% Epiboly | *klf2b* | 195 | 343 |
| 30% Epiboly | *ripply1* | 229 | 345 |
| 30% Epiboly | *vamp2* | 199 | 279 |
| 30% Epiboly | *zgc:64022* | 335 | 362 |
| 50% Epiboly | *drll.2* | 261 | 408 |
| 50% Epiboly | *foxd5* | 368 | 543 |
| 50% Epiboly | *gadd45ga* | 127 | 218 |
| 50% Epiboly | *iscub* | 216 | 338 |
| 50% Epiboly | *klf2b* | 171 | 267 |
| 50% Epiboly | *ripply1* | 167 | 244 |
| 50% Epiboly | *vamp2* | 158 | 222 |
| 50% Epiboly | *zgc:64022* | 247 | 283 |
| **Total** |  | **8353** | **11220** |

To monitor transcriptional clusters and transcription activity, we exploited the distinct phosphorylation states of the Pol II C-terminal domain for immunofluorescence labeling of recruited and elongating Pol II. Transcription by Pol II is controlled at two principal steps, initiation and pause release, which are marked by distinct phosphorylation states of the C-terminal heptad repeat of the largest Pol II subunit, RPB1 [35, 10, 120]. The heptad repeat serine 5 is phosphorylated by CDK7 as Pol II engages the promoter, so that Ser5P reports promoter-proximally paused Pol II as well as diffusible Pol II that has been released after initiation but retains the Ser5P mark. Serine 2 is phosphorylated by CDK9 of P-TEFb upon pause release, so that Ser2P reports elongating Pol II. As seen in previous work [93, 62], recruited Pol II (Pol II Ser5P) formed several prominent clusters (segmented volume of at least 0.08 µm^3^, see Methods), placed in a background of numerous smaller and less intense spots (Fig. 1D). These clusters, which we refer to as Pol II clusters from here on, are enriched not only in recruited Pol II, but also pluripotency factors [65, 100, 128] and form at H3K27ac-marked regulatory regions, including super-enhancers [93, 62]. Smaller Ser5P spots were not considered, as they include Pol II recruited to individual promoters and engaged in gene bodies [93]. Elongating Pol II (Pol II Ser2P) was visible in numerous spots distributed throughout the cell nucleus, which can indicate transcription of a single gene by one or several Pol II complexes (Fig. 1D). Changes in the Pol II Ser2P signal at the location of the marked genes over the course of development (Fig. 1E) were consistent with RNA-seq data for genes with large changes (Fig. 1C, for all genes, see Figs. S3 and S2). Some differences in exact magnitude and timing are expected, because RNA-seq reports accumulated transcript rather than ongoing transcriptional activity. Furthermore, collecting Ser2P signal based on signal from tiled oligopaint probes can include effects from genes nearby the target gene the probe set was centered on (Tab. S1). We therefore use the Pol II Ser2P signal as a measure of elongating Pol II at the locus surrounding a given gene.

Gene position relative to Pol II clusters, levels of recruited Pol II at the gene, and transcriptional activity all changed smoothly over the 5 developmental stages (Fig. 1E, for all genes see Fig. S3). Further, each of the 8 genes exhibited a different pattern of changes, arguing against systematic technical biases. To extract systematic patterns, we devised a “gene map” visualization that pools the 8 genes and 5 developmental stages (Fig. 1F). The horizontal and vertical axes display the mean level of recruited Pol II (*I_S_*_5_*_P_*) and elongating Pol II (*I_S_*_2_*_P_*) at the location of the gene, respectively. Over the course of development, the different genes traverse different regions of the gene map (Fig. 1F). As a third variable of interest, we displayed gene–cluster proximity (*d*, 5-percentile distance, centroid-to-centroid) by a color-encoding, similar to an elevation map. This color-encoded display visually suggests that the “bottom right” of the map contains genes with low transcriptional activity in close proximity to Pol II clusters. The “top center” is populated by genes that are, on average, less close to Pol II clusters and achieve the highest transcriptional activity. The “bottom left” is populated by genes with low transcriptional activity, which are also furthest away from Pol II clusters. We tested this visual impression by fitting a linear function,

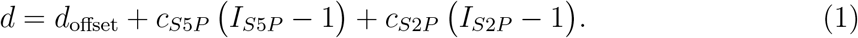

The fitting results showed that high levels of recruited Pol II at the gene predict closer approach to clusters (*c_S_*_5_*_P_ <* 0) and high levels of elongating Pol II predict greater distance (*c_S_*_2_*_P_ >* 0, see Fig. 1G). This relation accounted for the majority of the variation in gene–cluster distance across all 8 genes and 5 developmental stages (*R*^2^ = 0.79; leave-one-gene-out cross-validation *R*^2^_CV_ = 0.75, Fig. S5). The gene–cluster proximities predicted by this model were significantly correlated with zygotic transcript accumulation in published data [9]. Specifically, we estimated RNA production rates in the regions covered by our oligopaint DNA FISH labeling (Tab. S1) via the incremental build-up of metabolically labeled RNA over the same developmental stages (Fig. S6, see Methods). RNA production rates were negatively correlated with the distance predicted from Ser5P and Ser2P enrichment (Spearman *ρ* = −0.41, *p*_Holm_ = 0.032) and, comparably, with the measured gene–cluster distance (*ρ* = −0.46, *p*_Holm_ = 0.028). These results show that across the assessed genes and developmental stages, genes located more closely to clusters accumulate zygotic transcripts faster, and that proximity is closely coupled to high levels of recruited Pol II and mildly reduced by ongoing transcriptional activity.

### Hyperactive genes approach Pol II clusters and are released upon transcriptional activation

To explore the underlying process that couples transcription control and gene–cluster proximity, a temporally resolved assessment seems ideal. To recover temporal information from oligopaint DNA FISH fixed-sample data, we computationally sorted oligopaint DNA FISH images along a cyclic pseudo-time coordinate *s* (approach validated against live-imaging in [45]). Note that for genes that enter into proximity to Pol II clusters, this proximity occurred only during a short period centered at *s* ≈ 0.5 (Fig. 2A). During this period of proximity, distances of several 100 nm occur, corresponding to contact with the interface of Pol II clusters that themselves reach diameters of a few 100 nm (Fig. 2B) [93]. Before this period of proximity (*s <* 0.5), the gene gradually approaches the cluster and a mild increase in the level of recruited Pol II at the gene can be seen (Fig. 2A,B). The Pol II Ser5P level peaks when the distance between gene and cluster is lowest at *s* ≈ 0.5. After this period of proximity (*s >* 0.5), the gene moves away from the cluster and Pol II Ser5P intensity decreases. Only during and after release from the cluster does the level of Pol II Ser2P increase, indicating the beginning of transcript elongation after release and prolonged transcript elongation without continued gene–cluster proximity.

**Fig. 2:**
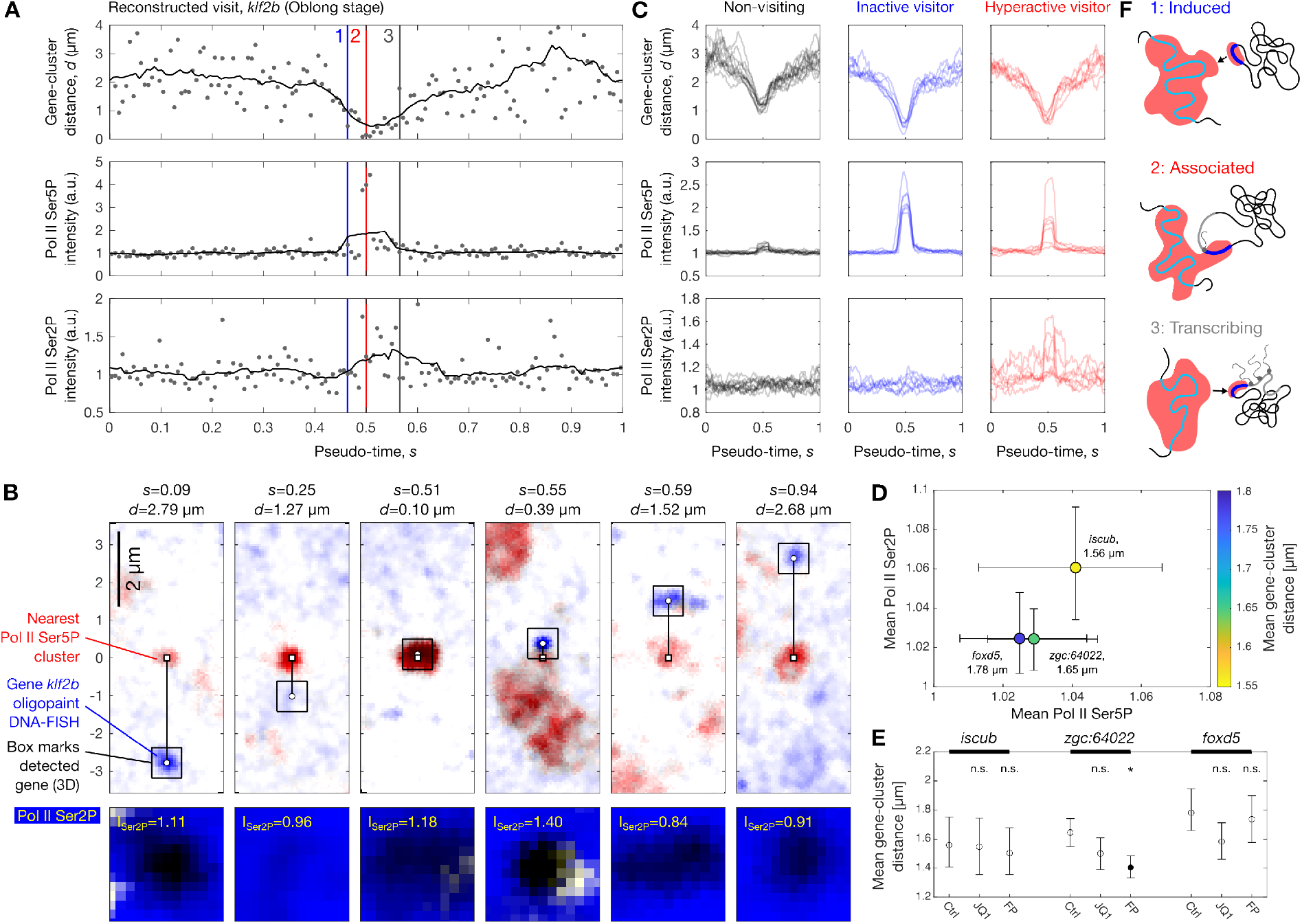
Pseudo-time reconstruction of gene–cluster visits and transcriptional activation. A) Reconstructed pseudo-time courses of recruited Pol II level (Pol II Ser5P), elongating Pol II level (Pol II Ser2P), and gene–cluster distance (*d*, centroid-to-centroid) for the gene *klf2b* at the oblong stage. Solid black lines are local averages along pseudo-time. B) Example observations with the gene in a z-section close to the nearest cluster were selected and xy-rotated around the cluster for illustrative purposes. Images are centered on the Pol II cluster in x, y and z direction. The gene detected at *s* = 0.25 lies outside the shown z-section. Small inset boxes are 1 µm square. C) The pseudo-time courses of all gene-stage conditions were gated into “non-visiting” (*I_S_*_5_*_P_* ≤ 1.05 and *I_S_*_2_*_P_ <* 1.075, *n* = 12), “inactive visitor” (*I_S_*_5_*_P_* ≥ 1.125 and *I_S_*_2_*_P_ <* 1.075, *n* = 7), and “hyperactive visitor” (*I_S_*_5_*_P_* ≥ 1.075 and *I_S_*_2_*_P_* ≥ 1.075, *n* = 7) based on their position in the gene map (Fig. 1G). The gates isolate extremes of the gene map, 14 conditions falling in the intermediate region between the gates were not pooled. Time courses locally averaged as in A. D) Gene map placement of the genes *iscub*, *zgc:64022*, and *foxd5* in the untreated control condition of the chemical perturbation experiment. To compensate for changes in Pol II cluster morphology, gene–cluster distance is quantified as surface distance *d*_surf_ from oligopaint-labeled genes to the nearest prominent Pol II cluster. Mean with 95% bootstrap confidence intervals, 500 bootstrap resamples. E) *d*_surf_ upon treatment with JQ1 or flavopiridol (FP) for 30 min. Shown are mean values over all detected loci of a condition, with 95% bootstrap confidence intervals. * – *P <* 0.05, n.s. – not significant (*P* ≥ 0.05), based on the rank shift against the control of the same gene, permutation-tested, 10,000 resamples, two-tailed, Holm multiple testing corrected. Effect sizes, including the Hodges–Lehmann shift and its confidence interval, see Tab. 4. F) Sketch of gene–cluster engagement by condensate-mediated adhesion between the gene and a super-enhancer, followed by transcriptional activation and release of the gene from the cluster.

Because our gene map (Fig. 1G) suggested different modes of gene–cluster interaction, we pooled trajectories for gene-stage conditions that represent the different main regions of the gene map. Conditions with low levels of recruited Pol II and transcription (Pol II Ser2P) showed the closest proximity at *s* ≈ 0.5, but stayed 1 µm or more from any prominent cluster throughout (Fig. 2C). Concluding that no gene–cluster visits were apparent, we refer to the genes in this condition as non-visiting genes. Conditions with high levels of recruited Pol II and low levels of transcription consistently showed the clearest approach to clusters, with locally averaged trajectories reaching to within ≈ 500 nm. We refer to the genes in this condition as inactive visitor genes. Conditions with intermediate-to-high levels of recruited Pol II and high levels of transcription also showed close approach to clusters, with locally averaged trajectories reaching only to within ≈ 750 nm, representing a more transient approach. We refer to the genes in this condition as hyperactive visitor genes. Note that a given gene can change between the three conditions over the course of development (Fig. 1E,F). We chose the wording “hyperactive” because these genes reach higher levels of elongating Pol II than both non-visiting and inactive visitor genes. Transcriptional hyperactivation therefore seems to require a close approach to prominent Pol II clusters that is, however, not as close and not as long-lived as for inactive visitor genes. These results support an interpretation that transcriptional activation itself releases the gene from the cluster. Reduced proximity of hyperactive visitor genes could alternatively indicate that transcriptional activation is not coupled to cluster proximity at all. The non-visiting condition argues against such an uncoupling, since those genes stay 1 µm or more from any prominent cluster and do not reach comparable transcript levels.

To test whether Pol II pause release indeed permits the release of visitor genes from Pol II clusters, we chemically blocked pause release. We selected three genes that span a range of cluster association. The protocol modifications required for the perturbation experiments can shift the measured Pol II phosphorylation levels relative to the gene map in Fig. 1G (protocol changes see Methods). We therefore reassessed the relative Pol II phosphorylation levels of these three genes within the perturbation experiment itself (Fig. 2D). The gene *iscub* exhibited the highest level of elongating Pol II (Pol II Ser2P) and was most closely associated with Pol II clusters in the unperturbed state. The gene *zgc:64022* was not as closely associated with Pol II clusters and showed a lower level of Pol II Ser2P. The gene *foxd5* was not closely associated with Pol II clusters and had the lowest level of Pol II Ser2P. Upon treatment with flavopiridol (FP), which inhibits CDK9, the kinase that licenses Pol II pause release, *zgc:64022* shifted closer to prominent Pol II clusters (Fig. 2E). The shift was assessed on the distance to the cluster surface (*d*_surf_, see Methods). It amounts to a Hodges–Lehmann shift of −165 nm (95% CI [−290, −44] nm, *p*_raw_ = 0.007, *p*_Holm_ = 0.042, Tab. 4). The same treatment markedly reduced Pol II Ser2P levels in zebrafish embryo nuclei [93, 62], confirming effective inhibition of pause release. The other two genes did not show a statistically significant shift (Tab. 4). A second treatment, JQ1, displaces enhancer-associated activators (BET proteins) from acetylated chromatin. While this treatment produced a comparable shift, again specifically for *zgc:64022* (Fig. 2E), the shift was not statistically significant after multiple testing correction (Hodges–Lehmann shift of −139 nm, 95% CI [−270, −6] nm, *p*_raw_ = 0.033, *p*_Holm_ = 0.163, Tab. 4). Blocking pause release therefore shifts a gene with intermediate cluster association toward the stronger association seen for visitor genes. This result is consistent with pause release as the step that ends a visit. Based on our statistical analysis, a contribution of BET proteins is not excluded.

The pseudo-time reconstruction and inhibition experiments support a model with two key steps, summarized in Fig. 2F. First, recruited Pol II accumulates at the promoter of an induced gene and supports adhesion of the gene to a Pol II cluster. Second, after transcriptional activation, the gene is released and transcription continues after release.

### Hyperactivation on the basis of gene–cluster adhesion emerges from combining a promoter-proximal affinity region with a low activation rate

Previous observations of developmental genes that visit transcriptional clusters [24, 93, 29] point toward a “hit-and-run” model [17]. In this model, a transient contact between the promoter and an enhancer-associated cluster triggers transcriptional activation. Transcription then continues after the contact has ended. In the hit-and-run model, the end of the contact is not specified as a regulated step. Our pseudo-time reconstruction and the inhibition of pause release instead indicate that the contact is terminated by the transcriptional activation that the contact itself produces.

To test whether condensate-mediated adhesion and activation-dependent release can together produce such visits, we constructed a simplified “shoe box” simulation. In this simulation, two chain polymers, one containing a super-enhancer (SE) and one containing a gene with an adjacent promoter-proximal affinity region (P, adjustable length *L_p_*, 10– 30 kb) were attached at distally opposed walls (Fig. 3A). Core promoters typically span less than a kilobase. The region of 10–30 kb therefore represents the combined extent of sequence elements near the gene that can nucleate a condensate, such as proximal enhancers, CpG islands, or promoter-proximal tethering elements [92, 69, 78]. The box length of 1.56 µm yields a chromatin-depleted pocket of 0.5–1.0 µm along the long axis, as chromatin microdomains line the box walls and take up the remaining space. Pockets of this size occur in nuclei of pluripotent zebrafish embryos, inside of which genes can interact with prominent Pol II clusters [53, 93, 3]. Recruited Pol II and co-partitioning transcriptional activators were included as monomeric particles (S5P). We use the number of S5P particles near the gene as a measure of the local activator level. These particles have an affinity for the SE and P regions, and they condense on both regions by surface condensation [93, 84]. Position and extent of such a surface condensate follow the affinity landscape of the underlying polymer [84]. The condensate at the high-affinity region next to the gene stays small, in line with the small and short-lived Pol II clusters observed at induced genes in cells [23]. The large condensate at the super-enhancer represents the prominent Pol II cluster [24, 62]. When the two condensates touch and fuse, the high-affinity region adheres to the super-enhancer [130, 52, 3].

**Fig. 3:**
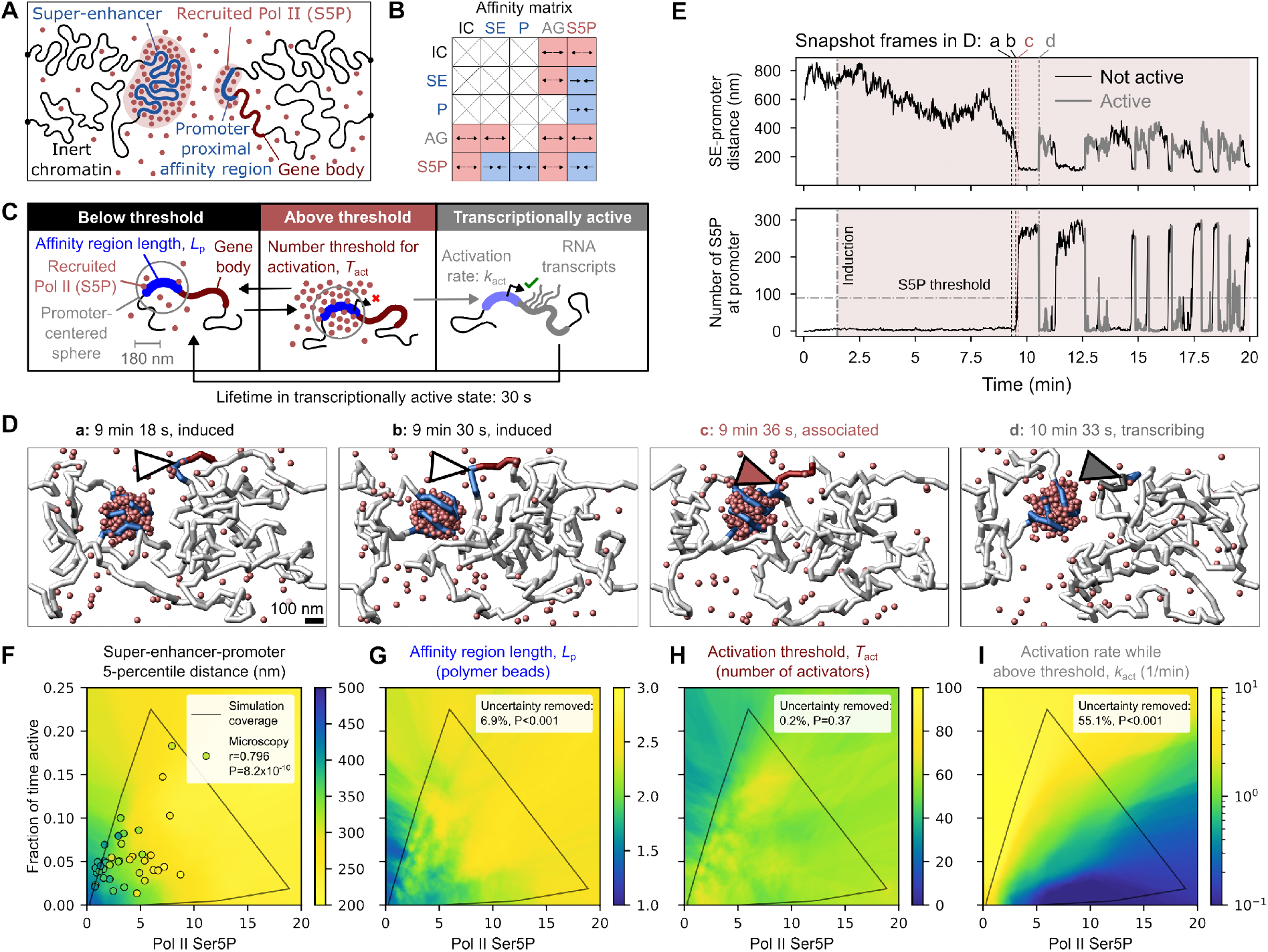
Simulations reveal that a promoter-proximal affinity region and a low activation rate result in condensate-mediated adhesion and subsequent transcriptional activation. A) Layout of the shoe box model. One chain polymer carries a centrally placed super-enhancer (SE). The second chain polymer carries a centrally placed promoter-proximal affinity region (P, adjustable length *L_p_*, 10–30 kb) and an adjacent gene body. All other parts of both chains are inert chromatin (IC). Recruited Pol II (S5P) is represented by mobile particles. B) Affinity matrix of the model components. Blue, attraction. Red, repulsion. Crossed, no specific interaction. Active gene (AG), comprising the affinity region and the gene body while the gene is transcriptionally active. C) Regulatory and affinity relations at core of the model. D) Example snapshots of a gene–cluster visit followed by transcriptional activation. Arrows point toward the gene and the promoter-proximal affinity region. E) Time courses of the SE–promoter distance (top) and of the number of S5P particles within 180 nm of the promoter (bottom). Red shading, induced state following the 90-s relaxation period. Gray segments, transcriptionally active state. Dash-dotted line, activation threshold. F) Simulated 5-percentile SE–promoter distance, interpolated across the gene map spanned by the Pol II Ser5P level (Eq. 10) and the fraction of time active (Ser2P readout). Circles, microscopy data from Fig. 1F,G, rescaled to the mean and standard deviation of the simulation data and otherwise unmodified. *r*, Pearson correlation between measured and simulation-predicted 5-percentile distance. G-I) Interpolated values of the design parameters *L_p_*, *T*_act_, and *k*_act_ across the same gene map. Percentages give the share of uncertainty about the respective parameter that is removed by knowing the combined Ser5P and Ser2P readouts (see Methods and Table S2). In F-I, outlines indicate the convex hull of the simulated data points (for scatter plots, see Fig. S7).

Our simulations combined a reaction network with LAMMPS simulations using customized Lennard-Jones potentials parametrized to represent cellular chromatin (see Methods). The affinities between the different particle types were derived from previous experimental observations (Fig. 3B and Methods) and implemented in the form of switchable interaction potentials. From the beginning of a given simulation, S5P particles begin to associate with the super-enhancer region, resulting in formation of a super-enhancer-associated cluster. After an initial relaxation period of 90 s of physical time, the gene is shifted into an induced state, introducing the attractive interactions between the promoter-proximal affinity region and the S5P particles (Fig. 3C). Transcriptional activation can now occur via two sequential steps. When the number of S5P particles within 180 nm of the promoter exceeds an activation threshold (*T*_act_), transcriptional activation becomes possible in principle. The actual transcription activation then occurs as a second step: the activation rate (*k*_act_) is stochastically evaluated during all simulation steps for which the threshold is exceeded. Once activated, the gene remains active for a fixed time *t*_act_ of 30 s, fitting with our previous estimates of the duration of a transcription cycle involving a gene–cluster visit [45]. During this active period, the gene body and the promoter-proximal affinity region are marked as “active gene” (AG) and become repulsive to all other particles, implementing the previously observed repulsion of genes upon transcriptional activation [44, 51, 93, 126]. Upon completion of this active period, the gene and interaction affinities are reset into the induced state (Fig. 3C).

These simulations can, indeed, produce transient gene–cluster visits followed by transcription activation and release of the gene (Fig. 3D). Prior to gene–cluster contact, low but increased counts of S5P (≈ 15–60) in the counting sphere of the promoter indicate formation of a small condensate at the affinity region (Fig. 3E, a and b). As the promoter closely approaches the SE (≈ 100 nm), a secondary, marked increase in S5P count occurs (*>* 200, Fig. 3E, c). Only now, in close proximity to the super-enhancer, transcriptional activation of the gene occurs (Fig. 3E, d). Activation is immediately followed by release of the gene seen as an increase in distance to the super-enhancer while transcription is still ongoing. Over the full simulated period of 20 min, the gene engaged with the cluster repeatedly, and each engagement ended with transcriptional activation (Fig. 3E). The sequence of events matches our observations in the pseudo-time analysis and refines the hit-and-run model by rendering the gene repulsive to the cluster material upon activation, thereby terminating the gene–cluster contact. We refer to this model variant as engage-and-release.

To more comprehensively test simulation outcomes against experimental results, we sampled simulations over 330 different combinations of *L_p_*, *k*_act_, and *T*_act_ (see Methods). These parameter combinations represented different gene designs, which we used to generate a gene-map. Outcomes for the different gene designs were positioned in the gene-map according to the fraction of time active (Ser2P readout) and the mean number of Pol II Ser5P around the gene body. The resulting triangular gene map matched our experimental results (Fig. 3F). Further, the 5-percentile SE–promoter distance decreased with Pol II Ser5P and increased with Pol II Ser2P (Fig. 3F), confirming agreement with experimental observations both in terms of transcription control and gene–cluster association.

An analysis of the influence of the different model parameters now allows us to identify how the different properties of a gene can result in the different cases of regulation. Simulated genes that were assigned a longer promoter-proximal affinity region, *L*_p_, occupied positions of high Pol II Ser5P and high Pol II Ser2P in the gene map (Fig. 3G). To quantify how strongly *L*_p_ is tied to the position in the gene map, we computed the mutual information between the two readouts and *L*_p_ (see Methods). This measure states how much of the uncertainty about which value of *L*_p_ a simulated gene was given is removed by knowing the position of the gene in the map. Knowing the position removed 6.9% of this uncertainty (*P <* 0.001, Table S2). We thus conclude that a longer affinity region favors the formation of a small condensate next to the gene, in line with a central role as a “docking region” required for adhesion to Pol II clusters. Our simulations therefore imply that the gene–cluster contacts typical of inactive and hyperactive visitor genes are favored by sequence elements that support condensate formation near the gene. At the same time, these elements alone do not firmly confine a gene’s category.

Intuitively, we expected that the activation threshold, *T*_act_, would largely explain differences in transcriptional activation. However, simulated genes that were assigned a low activation threshold, *T*_act_ *<* 30, occupied only positions of low Pol II Ser5P and high Pol II Ser2P (Fig. 3H). Such low thresholds lie within the range of Ser5P counts reached by the condensate at the affinity region alone (≈ 15–60, Fig. 3E). These low thresholds therefore permit activation without cluster contact. Genes that were assigned higher thresholds (40–80) occupied all other regions, without a systematic pattern (Fig. 3H). These values exceed most counts reached at the affinity region alone but remain far below the counts reached during cluster contact (*>* 200). Any threshold in this range therefore restricts activation to periods of cluster contact. Consistently, knowing the position of a gene in the gene map removed no uncertainty about *T*_act_ beyond chance (0.2%, *P* = 0.37, Fig. 3H and Table S2). Contrary to our initial expectation, the threshold thus acts as a switch that makes activation contact-dependent, and its precise value is otherwise of little consequence.

In search of an alternative mechanism, we considered models of gene regulation where activation signals are integrated over time rather than being dependent primarily on crossing a minimal activation threshold, aligning with previous findings in zebrafish and *Drosophila* embryos [31, 32]. In our simulations, a requirement of integration over time would be reflected in a lowered *k*_act_, the rate of transcriptional activation once the activation threshold is exceeded. Simulated genes that were assigned a high activation rate, *k*_act_, occupied positions of low Pol II Ser5P, and genes given progressively lower values of *k*_act_ occupied positions of progressively higher Pol II Ser5P (Fig. 3I). Knowing the position of a gene in the gene map removed 55.1% of the uncertainty about *k*_act_ (*P <* 0.001), the largest share among the three design parameters (Table S2). This outcome confirms the initially counter-intuitive suspicion that hyperactive visitor genes activate with a lower rate *k*_act_. This low activation rate requires a sustained high activator level, which is provided by contact with the super-enhancer-associated cluster.

Our simulations thus reveal how gene properties jointly determine regulatory behavior. A long promoter-proximal affinity region (high *L_p_*) allows condensate formation next to the gene, which mediates cluster adhesion and separates visitor from non-visiting genes. *T*_act_ must exceed the S5P counts typically reached at the affinity region alone, so that activation depends on cluster contact, but gene regulation is otherwise insensitive to its specific value. Instead, *k*_act_ acts as a key control parameter of transcriptional activation in combination with *L_p_*. High *k*_act_ enables activation from sporadic threshold crossings in non-visiting genes. Lower *k*_act_ in visitor genes imposes the requirement of extended periods of elevated activator levels. This requirement is fulfilled via the condensate-mediated gene–cluster adhesion that occurs for high *L_p_*. Note that *L_p_* primarily governs Pol II recruitment and retention near the gene rather than elongation efficiency directly. This role is consistent with *L_p_* shifting gene positions along the Pol II Ser5P axis of the gene map, whereas *k*_act_ additionally shifts gene positions diagonally toward higher Pol II Ser2P and lower Pol II Ser5P values. Additionally, Pol II Ser5P as well as Pol II Ser2P alone carried only a fraction of the information about *L*_p_ and *k*_act_ that could be obtained when considering both values jointly (Table S2). Our simulations therefore portray recruitment and elongation as inherently interacting properties, which agrees with the conclusions from our experimental data.

### Hyperactive genes combine the epigenomic features of cluster association with those of transcriptional activation

To ask whether gene–cluster visits relate to transcriptional control across early embryonic genes more broadly, we reconstructed the gene map from published sequencing data around dome stage, covering 8,897 zygotic genes (see Methods). Recruited Pol II at a given gene was taken from Pol II Ser5P ChIP-seq (Fig. S4) and transcript elongation activity from RNA-seq levels (Fig. S2), reproducing the two axes of the microscopy-based map. In place of the measured gene–cluster distance, we summed Hi-C interaction frequencies between each gene and Pol II Ser5P peaks within a deliberately wide window of ±5 Mb, chosen to cover the genomic neighborhood rather than a predefined set of candidate contacts (Fig. 4A, see Methods). We refer to this sum as the Hi-C contact score. The Hi-C contact score includes Pol II clusters associated with super-enhancers (Fig. S8D, L). It reports the aggregate of these interactions rather than the occupancy of any individual contact, as appropriate for a stage at which loop foci are not yet resolved in zebrafish Hi-C data [86]. The resulting gene map showed higher gene–cluster association for higher levels of recruited Pol II and lower association for higher levels of transcription (Fig. 4B), matching both our microscopy data (Fig. 1G) and our simulation results (Fig. 3F). Note that class assignments in this sequencing-based map refer to the dome stage. The gene *foxd5*, for example, is non-visiting at the sphere stage and a hyperactive visitor gene at the dome stage (Fig. 1G, SI Fig. S3).

**Fig. 4:**
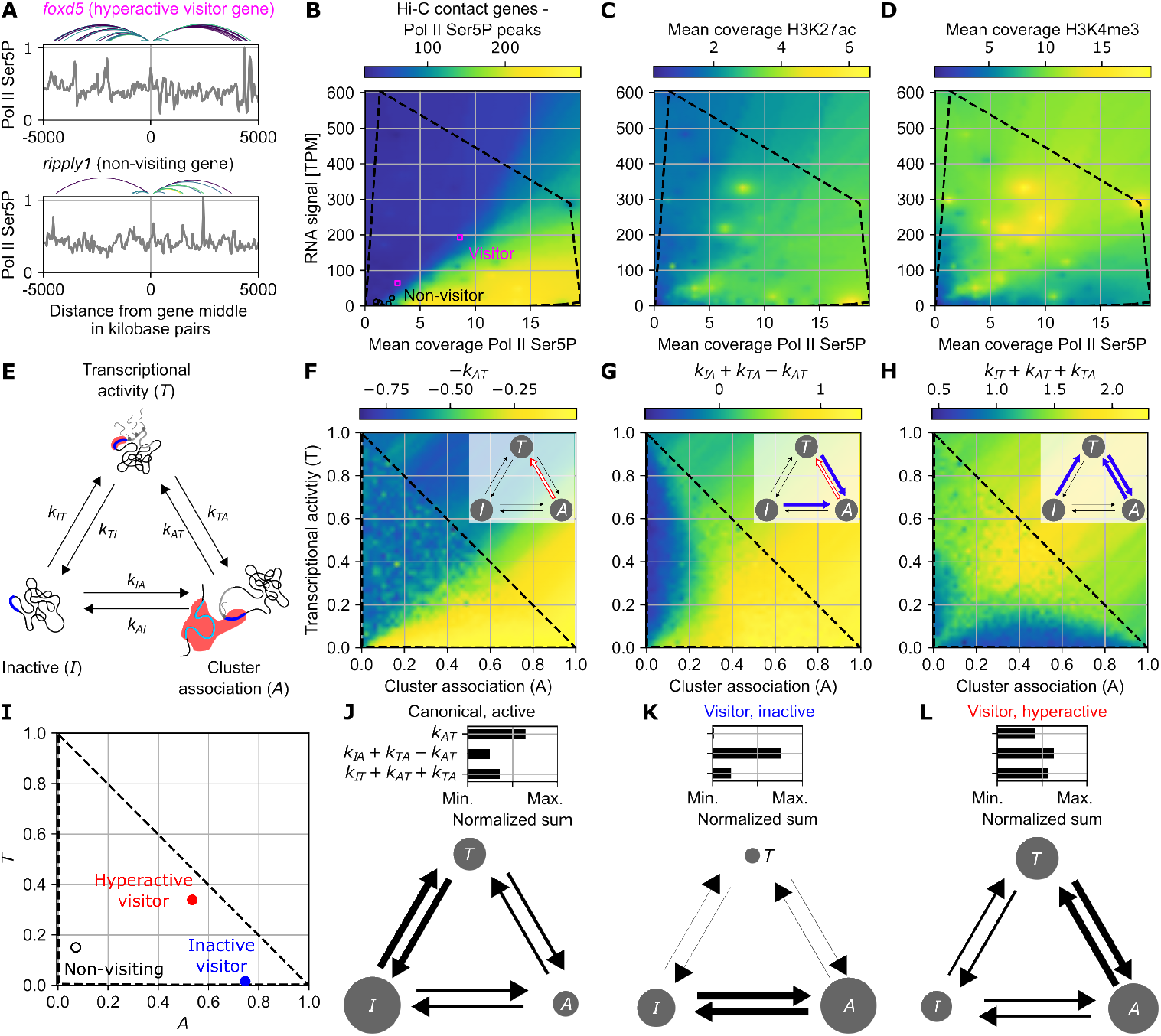
Epigenetic and genomic features correlate with gene–cluster association and transcriptional activation. A) Pol II Ser5P coverage in a 10-Mb window around *foxd5* and *ripply1* at the dome stage. Hi-C interaction indicated by arcs between gene and detected Pol II Ser5P peaks. B) RNA-seq versus Pol II Ser5P coverage map calculated for 8,897 genes at dome stage. The analysis included genes for which transcript RNA is not maternally loaded, so that transcript levels indicate zygotic transcription. Pol II Ser5P coverage and all additional one-dimensional sequencing data was averaged in a window containing the gene length extended by 1 kbp. We built a sequencing based gene map by plotting all 8,897 genes using their RNA and Pol II Ser5P signals, coloring each point by the Hi-C contact score, and interpolating the values into a heat map. The Hi-C contact score is the summed Hi-C interaction in a 15-kb window between genes and Pol II Ser5P peaks within 5 Mb. Overlaid markers show the positions of the imaged genes in this sequencing-based map. C, D) colors indicate mean H3K27ac and H3K4me3 coverage (both within gene length ± 1 kb). E) In the three-state model, 6 rates drive the transitions between inactive gene (*I*), cluster-associated gene (*A*) and transcriptionally active gene (*T*). F-H) Colors indicate the value of the rate combination given above each panel, interpolated across the sequencing-based gene map. Dashed lines indicate the convex hull around the data points. Insets illustrate rates entering with a positive sign (blue filled arrows), with a negative sign (red outlined arrows), or not at all (thin black arrows). I) Positions in the gene map of the three control scenarios shown in (J-L). J–L) Representative steady-state probabilities and probability fluxes for three control scenarios. Bar charts show contributions of highest-ranking rate combinations; Min. and Max. indicate the full range of all three-state gene designs. Circle areas indicate the probability in each state. Arrow widths are proportional to probability fluxes, rescaled per panel to same maximum width.

We used this gene-map analysis to assess how genomic and epigenetic features relate to transcription control and gene–cluster association. Coverage of H3K27ac, a mark usually associated with active enhancers, around the gene (annotated region extended by 1 kbp upstream and downstream) increased in the direction of higher Pol II Ser5P levels typical of inactive visitor genes (Fig. 4C). This relation is in line with previous work, showing that Pol II Ser5P clusters form at H3K27ac-marked super-enhancers [24, 117, 93, 62].

H3K4me3, a marker often associated with transcribed genes [115, 8, 50, 49, 58], was highest in gene map regions that combine elevated Pol II Ser5P and high RNA levels (Fig. 4D), i.e., in the region where hyperactive genes are expected. We assessed 9 further features: ChIP-seq coverage of the pluripotency factors Nanog, Pou5f3, and Sox19b; DNA methylation as captured by BS-seq; chromatin accessibility by ATAC-seq; the number of Pol II Ser5P ChIP-seq peaks surrounding each gene; the GC content of genes; the overlap of genes with CpG-islands; and Hi-C interaction between genes and ROSE super-enhancers (Fig. S8A-L). These additional features all resulted in patterns resembling the patterns already seen for the Hi-C contact score and H3K27ac, suggesting coordinated effects on gene–cluster visits and transcriptional hyperactivation.

To understand how the assessed features shape transcription control, we proposed different transcription control scenarios in a theoretical model, which we then compared against the gene maps derived from experimental data. To theoretically represent transcriptional activation and the possibility of genes to associate with clusters, we defined three states: an inactive (I), a cluster-associated (A), and a transcriptionally active (T) state (Fig. 4E). A given gene can transition between all of these states according to a three-state cyclic Markov model (Fig. 4E). The relative probabilities of these transitions are represented by six rate constants. In this model, a direct transition from inactive to transcriptionally active (*I* → *T*) represents canonical transcriptional activation without association of the gene with a cluster. A transition from inactive to cluster-associated (*I* → *A*) followed by a transition from cluster-associated to transcriptionally active (*A* → *T*) represents a gene–cluster visit followed by transcriptional activation. To densely sample from all possible regulatory scenarios, we randomly sampled rate constants and solved for steady-state probabilities 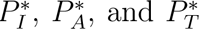 in the three model states. For each set of rates, a gene-map location was determined by equating 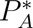 with Pol II Ser5P levels and 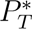 with transcript elongation activity, filling a triangular space defined by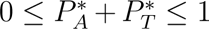, similar to the zygotic gene distributions obtained from sequencing data (Fig. S9). Different regulatory scenarios were now defined by different linear combinations of model rates. For each scenario, a gene map showing in which areas of the map the scenario strongly applies was obtained by the same methods used for sequencing-based data, see for example Fig. 4F.

To assign genomic and epigenetic features to specific regulatory scenarios, we ranked a list of candidate scenarios’ gene maps against the gene maps built from experimental data using a pattern similarity metric (see Methods). The strength of a pattern’s match is inferred by the absolute value of the metric, whereas a positive or negative sign indicates whether the feature increases in the same or in the opposite direction as the rate combination across the gene map. A negative match to a rate is therefore equivalent to a positive match to the same rate multiplied by −1. The Hi-C contact score was matched best by the rate of transitioning from cluster association to transcriptional activity, *k_AT_*, with a negative sign. We therefore denote this scenario as −*k_AT_*, meaning a repression of detachment for genes that are associated with a cluster (Fig. 4F). This outcome for the very feature from which gene–cluster association was estimated serves as a successful sanity check of our approach. The combination −*k_AT_* was also the best match for ChIP-seq of the pluripotency transcription factors Pou5f3 and Sox19b, for high GC content, and for low DNA methylation (BS-sequencing), placing these features on the side of gene–cluster association rather than of transcriptional activation (Fig. S8M). High H3K27ac ChIP-seq signal was matched best by a different rate combination, +*k_IA_* + *k_TA_* − *k_AT_*, (Fig. 4G), representing again a blockade of activation specifically in the cluster-associated state combined with a strong drive into this cluster-associated state. ATAC-seq signal and ChIP-seq signal for the pluripotency factor Nanog shared this assignment (Fig. S8M). High H3K4me3 ChIP-seq signal was matched best by +*k_IT_* + *k_AT_* + *k_TA_* (Fig. 4H, S8M), which combines direct, canonical activation that does not involve the cluster-associated state with rapid exchange between cluster association and transcriptional activity, consistent with this mark labeling promoters of transcriptionally active genes. The finding that three rate combinations reoccur as the best matches supports our previous assessment that three gene map patterns capture a coordinated effect of the assessed genomic and epigenetic features. Two distinct feature sets thus emerge. Open chromatin, high levels of the enhancer-associated H3K27ac mark, high GC content, low DNA methylation, and pioneer factor binding bring a gene into cluster association and hold it there without activation. The activation-associated mark H3K4me3, in contrast, drives the conversion of cluster association into transcription. Hyperactive genes carry both feature sets, whereas inactive visitor genes carry only the first and non-visiting genes can carry only the second. Finally, our approach allows an abstracted explanation of how the regulatory scenarios combine to establish the three gene classes we have found over the course of early embryonic development (Fig. 4I). For non-visiting genes, the rate combination +*k_AT_* is weighted most highly (Fig. 4J). This outcome is the sign inverse of the rate combination that matched the Hi-C contact score, thus representing a strong drive for genes to activate once associated with clusters. This initially counter-intuitive outcome must be considered in combination with low weights for *k_IA_* + *k_TA_* − *k_AT_* representing a drive for genes to associate with clusters and low weights for *k_IT_* + *k_AT_* + *k_TA_* representing a drive for genes to activate irrespective of gene–cluster association. Due to this combination, even though genes would strongly activate if they were to associate with clusters, the entry into the cluster-associated state is rare. As visits to the cluster-associated state are suppressed, the gene primarily activates directly, though only at a low level because the value of *k_IT_* is low. Correspondingly, for non-visiting genes, the probability flux runs almost entirely between the inactive and the active state, with a negligible occurrence of the cluster-associated state (Fig. 4J). The second case, inactive visitor genes, results almost purely from the drive for genes to associate with clusters (*k_IA_* + *k_TA_* − *k_AT_*), leading to pronounced residence in the cluster-associated state and probability flux only between the inactive and the cluster-associated state, representing visits without actual transcription activation (Fig. 4K). The third case, hyperactive visitor genes, combines all rate combinations in equal measure, representing a combination of a high cluster-association drive together with a high transcriptional activation drive (Fig. 4L). The result of this combination is a rapid exchange between the cluster-associated and the transcriptionally active state, fitting well with the observation of repeated visits, each followed by transcriptional activation. Hyperactivation thus emerged only when a drive into cluster association was combined with an activation drive, resulting from a combination of all genomic and epigenetic features. Either drive alone yielded a gene that either visited clusters without activating, or activated without visiting a cluster.

To illustrate the applicability of our results using concrete example genes, we first addressed *foxd5*, which bears all features of a hyperactive visitor gene: high H3K27ac levels (highest among 8 assessed genes, 99.34-percentile genome-wide; rankings are given within the 8 genes assessed by microscopy, with percentiles relative to all 8,897 zygotic genes), high H3K4me3 levels (highest, 99.90-percentile), low methylation (lowest, 0.22-percentile) and elevated GC content (third-highest, 64.83-percentile, Fig. S11). Consistent with expectations from our model for a hyperactive visitor gene, *foxd5* shows high RNA output (highest, 99.83-percentile of all genes) and an elevated but not extreme Hi-C contact score (fourth-highest, 62.84-percentile, Fig. S11). As expected, our microscopy data shows *foxd5* as a gene that closely approaches Pol II clusters at the dome stage (230 nm, Fig. S11A). The contrasting case of a non-visiting gene is provided by *ripply1*, which exhibits the largest gene–cluster distance of all genes assessed by microscopy (850 nm, Fig. S11A). *ripply1* ranks low among the 8 assessed genes in H3K27ac (second-lowest; 87.10-percentile genome-wide) and H3K4me3 (lowest; 78.26-percentile), high in methylation (third-highest; 12.42-percentile) and low in GC content (second-lowest; 28.58-percentile, Fig. S11). As expected, *ripply1* also shows a lower Hi-C contact score (lowest, 22.38-percentile) and lower RNA levels (second-lowest, 67.37-percentile, Fig. S11). The assessment thus portrays *foxd5* and *ripply1* as *bona fide* examples of a hyperactive visitor gene and a non-visiting gene, in line with our model expectations in all aspects that were assessed: epigenetics, transcription profiling, Hi-C contact scores, and microscopy-based gene–cluster interaction.

## Discussion

Our findings support an engage-and-release model of zygotic gene regulation, in which developmental genes transiently adhere to super-enhancer-associated Pol II clusters and are released upon transcriptional activation (Fig. 5). This constitutes a refined variant of the hit-and-run model [17], by additionally specifying that cluster dissociation is driven by transcriptional activation itself. Activation-driven release makes each visit self-limiting, because the condensate that holds the gene at the cluster also supplies the activators. Once activation occurs, the transcriptional state of the gene renders it repulsive and abolishes the adhesion. Under cohesin-driven loop extrusion, tethering and activation rest on separate mechanisms, so activation does not sever the loop and transcript production continues throughout the association (Fig. 5A) [21]. Under condensate-mediated engage-and-release, by contrast, transcript elongation proceeds after the gene dissociates from the cluster, so each visit yields a single, discrete episode of transcription. Within this framework, non-visiting genes can be distinguished from inactive visitor genes and from hyperactive visitor genes (Fig. 5B, Fig. 3E). Inactive visitor genes remain stalled at the cluster without activating, while hyperactive visitor genes sustain high output through repeated, short engagements rather than prolonged contact. Consistent with such rapid cycling, live imaging in zebrafish embryos shows Pol II clusters responding repeatedly to gene visits within tens of seconds [45]. This engage-and-release mechanism thus provides a rapid, self-limiting mode of transcriptional control well suited to early embryos, where newly activated zygotic genes must reach high output with temporal precision before cohesin-mediated TADs are established.

**Fig. 5:**
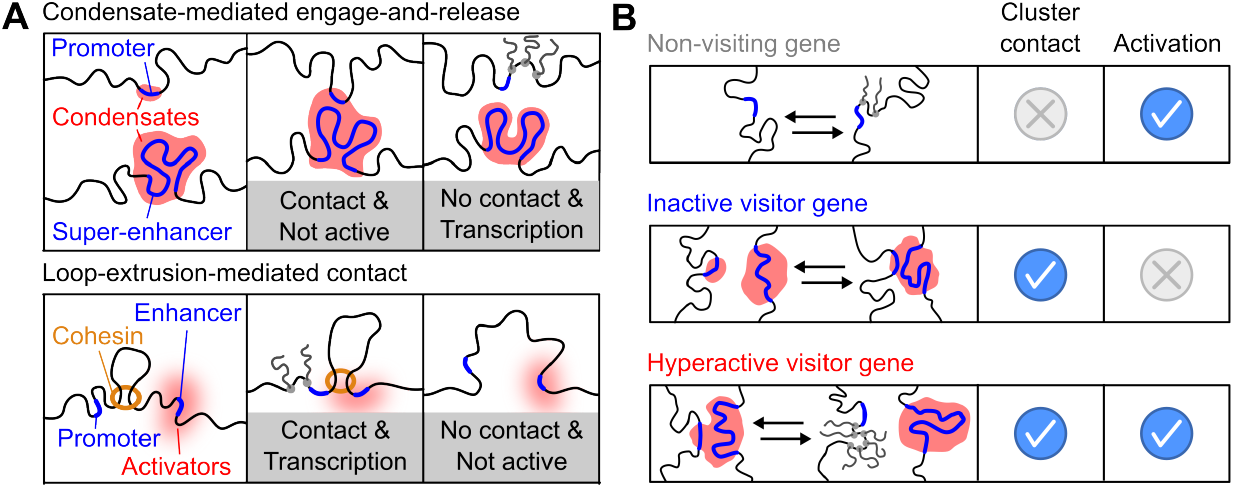
Engage-and-release model of zygotic gene regulation and comparison with cohesin-mediated looping. A) Mechanistic contrast between condensate-mediated engage-and-release (top) and cohesin-mediated loop extrusion (bottom) [21]. Under condensate-mediated adhesion, the condensate that holds the gene also supplies the activators, so activation ends the contact and transcription proceeds after release. Under cohesin-mediated looping, tethering and activation rest on separate mechanisms, so transcription continues while the contact lasts and stops when the loop is lost. B) The three gene classes. Non-visiting genes activate without contacting super-enhancer-associated Pol II clusters. Inactive visitor genes adhere to clusters but do not activate and remain at the cluster. Hyperactive visitor genes combine both steps, engaging the cluster transiently and being released upon activation. The two right-hand columns state for each class whether cluster contact and transcriptional activation occur.

Our model offers additional insight on a recurring observation: how 3D enhancer–promoter proximity relates to transcriptional output differs between systems [2, 136, 139, 43]. In some systems, gene activation was accompanied by increased enhancer–promoter proximity, and small changes in distance produced large changes in expression [20]. In mESCs, burst size and burst frequency at the *Sox2* locus both increased when a Pol II condensate came within 1 µm of the gene, while basal bursting persisted when the condensate was further away [29]. In the same study, the position of the condensate predicted gene expression better than the distance to the enhancer [29]. Direct imaging in mESCs revealed enhancer–promoter pairs that stayed associated for several minutes at distances of ≲ 100 nm [21]. Transcript production continued throughout the association, so that output followed proximity directly. In other systems, gene activation was instead accompanied by decreased proximity to the enhancer [7, 42]. In synthetic systems, transcriptional upregulation depended on forming productive enhancer–promoter contacts rather than on increasing contact frequency [47]. Chromatin tracing in the *Drosophila* brain recently showed that enhancer–promoter proximity distinguishes transcriptionally active from inactive neurons, but does not predict transcriptional output across active neuronal subtypes [79].

In our model, these observations follow from the two-step engage-and-release mechanism. Adhesion to the cluster is required for activation, so proximity separates competent from inactive genes. Activation then releases the gene, so proximity among active genes reflects the balance between adhesion and release rather than output alone. Live imaging supports the transient nature of the productive contact. In *Drosophila* embryos, Pol II clusters form before transcription and disperse during sustained elongation [22]. A synthetic enhancer–promoter pair is activated by transient rather than sustained contacts [138]. At the *Sox2* locus in mESC, enhancer- and promoter-associated assemblies of OCT4 and BRD4 merge only transiently at bursting alleles and separate again, and transcriptional bursting does not require sustained direct contact [71]. These observations match the sequence reconstructed here, as well as the gene–cluster rearrangements previously observed at the scale of a few seconds [45]. Finally, moving a *Sox2* enhancer closer to its promoter increased the frequency of transcriptional bursts rather than the amount of transcript per burst [127], as expected if each burst is triggered by a discrete visit.

Our simulations further indicate which gene properties produce visitor behavior. The activation threshold had to exceed the activator levels typically reached at the promoter-proximal affinity region alone, which restricts activation to periods of cluster contact. Beyond this requirement, the threshold value had little systematic influence. Instead, hyperactive visitor genes required an activation rate markedly lower than that of non-visiting genes. This appears paradoxical, as hyperactive genes produce more transcript. The paradox resolves when considering previous work showing that a cluster provides a local activator concentration that is buffered against fluctuations [63], in which repeated binding of activators integrate over time into an effectively continuous activation signal [31, 48, 32, 87]. A low activation rate then prevents activation by brief concentration fluctuations away from the cluster, while the extended exposure during a visit makes activation likely. Once activation has occurred, transcription itself dissolves the contact, so that sustained transcriptional output and sustained cluster contact exclude each other. With a high activation rate, genes would activate without visiting clusters, and visitor behavior would be lost. Hyperactivation with tight regulatory control can thus be obtained by a promoter-proximal region that supports adhesion, combined with a low intrinsic activation rate. A low activation rate is therefore a requirement of the mechanism rather than an inefficiency of these promoters. That the activation rate can be a property that is separate from a promoter’s ability to engage the enhancer is supported by the finding that promoter-intrinsic sequence features determine how much activation a given enhancer contact produces [123].

Our findings point to Pol II pause release as the step that ends a visit. Inhibiting CDK9, the kinase that licenses pause release, shifted a gene with intermediate cluster association closer to the clusters, whereas a gene already in close association and a gene not closely associated at this stage did not shift significantly. This result complements the finding that transcription bodies, which are prominent Pol II clusters in the early zebrafish embryo, sequester CDK9 [128]. If pause release is licensed predominantly at the cluster, activation during a visit, followed by release, is the expected sequence. Sequestration would also limit the activation of genes that do not visit clusters. A comparable logic operates in olfactory receptor choice, where a single receptor gene is recruited to a super-enhancer hub, while all others remain repressed [76, 83]. The same logic operates at distal-enhancer-regulated genes in mESCs, where the burst is licensed by the high local concentration of general transcription factors that clustering at the enhancer creates, and not by the nuclear abundance of those factors [21]. Transcriptional clusters may thus not only enable hyperactivation of visitor genes, but also serve to restrain genes that are not recruited to clusters. This repressive control logic seems well-suited to maintain quiescence of fate-specific genes during pluripotency.

Which features allow a gene to visit clusters? Our simulations place the capacity for adhesion in an extended, high-affinity region next to the gene. In previous studies of surface condensation on DNA that was not chromatinized, position and extent of a condensate are encoded by binding motifs in the DNA sequence [84]. In chromatin, equivalent information is carried by epigenetic features. Our genome-wide analysis links cluster association with high GC content, low DNA methylation, high H3K27ac, high chromatin accessibility, and high pioneer factor binding in and around the gene. High expression additionally required H3K4me3. This chromatin signature mirrors previous findings in zebrafish, indicating that H3K27ac on hypomethylated promoters primes genes before zygotic genome activation and actively transcribed genes additionally acquire H3K4me3 [140]. Among the features linked to cluster association, GC content and CpG density are fixed in the genome sequence, whereas DNA methylation, H3K27ac, chromatin accessibility and pioneer factor binding change over the stages studied here. For example, the gene *foxd5* switches from non-visiting to hyperactive visitor within a single stage transition, from the sphere to the dome stage. The developmental timing of visitor behavior is therefore carried by the regulated chromatin features, while the sequence features determine which genes can acquire visitor behavior at all.

Related features have been implicated in long-range regulation in other systems. Orphan CpG islands carry the chromatin signature of unusually strong enhancers [6], and CpG islands that are protected from DNA methylation amplify the activity of distal enhancers and determine how responsive target genes are to these enhancers [72, 92]. In *Drosophila* embryos, promoter-proximal tethering elements couple the transcription of distant genes [69]. In mice, a range extender element placed next to limb enhancers increased their regulatory range by up to an order of magnitude [14]. Direct evidence comes from the *Sox2* gene, whose activation by its distal control region depends on an enhancer-like element next to the *Sox2* promoter and is largely insensitive to depletion of cohesin or the cohesin cofactor NIPBL, even though *Sox2* –control-region contact frequency itself is reduced [46, 78]. Transplanting this enhancer-like element close to the promoter of another gene likewise reduced the dependence on cohesin [46]. Further findings indicate generality beyond specific elements. In mESCs exiting mitosis, the loops linked to active promoters, strong enhancers and H3K27ac bookmarking re-form without cohesin and gene reactivation largely bypasses cohesin [68]. Most cis-regulatory contacts re-form after mitosis without the cohesin loader NIPBL, and gene activation is only mildly impaired [1]. Enhancer–promoter contacts are instead reduced upon depletion of Pol II or Mediator [142, 106]. Loop extrusion nevertheless contributes at specific loci, as NIPBL is required for the expression of cell identity genes close to super-enhancers [98]. Taken together, these findings indicate that short regulatory elements next to promoters or enhancers provide a modular means to establish long-range contacts that are largely independent of loop extrusion. Our results suggest condensate-mediated adhesion as an underlying mechanism, consistent with a view of both promoters and enhancers as constituents of shared transcriptional clusters [147].

Our study has limitations that point to possible future work. First, temporal sequences were reconstructed from fixed samples by pseudo-time ordering. Although this approach was validated against live imaging of Pol II clusters [45], live imaging of single genes in zebrafish embryos would allow direct confirmation – but to our knowledge has not yet been demonstrated. Second, even though the genome-wide analysis proved conclusive, the analysis relies on proxies, namely summed Hi-C contacts with Pol II Ser5P peaks for cluster contact and RNA levels for elongation activity. Third, Pol II Ser5P marks both promoter-paused Pol II and Pol II within clusters. Our size criterion separates prominent clusters from smaller Ser5P spots, but the Ser5P level measured at a gene does not separate the two contributions. Beyond these limitations, it remains open why some Pol II clusters are repeatedly visited by genes while others are hardly visited [93]. Clusters may differ in which genes they regulate, in line with the sequence- and compatibility-based selectivity of enhancers for promoters [139], for example through charge patterning in transcription factor disordered regions [75] or distinct genomic binding sites [32]. Fourth, our simulations vary a restricted set of gene properties. The affinity region varies in length only, so effects of the density or sparse patterning of transcription factor binding sites within the affinity region remain untested [117, 69, 123]. The cluster always forms at a super-enhancer, so that clusters of conventional enhancers remain untested [112], and the genome-wide features come from one developmental context [24, 62]. Finally, our model requires adhesion via a shared condensate, but it does not require liquid-liquid phase separation (LLPS). In our model, clusters form by surface condensation at concentrations below the saturation concentration required for LLPS in the surrounding nucleoplasm [93, 62, 84]. Growth into a three-dimensional cluster does not reintroduce a requirement for bulk saturation either, because the enclosed regulatory chromatin sustains the condensate in the regime of polymer-assisted condensation [118]. While our study therefore does not propose canonical LLPS as a mechanism, it nevertheless remains debated whether canonical LLPS enhances transcriptional activation *in vivo* [114, 125].

In conclusion, our findings support a model in which transient adhesion to super-enhancer-associated Pol II clusters is a central regulatory mechanism during early embryogenesis. Our work points toward a broader principle, in which the physical properties of transcriptional condensates and the sequence and chromatin features of promoter regions jointly determine when, how often, and how strongly individual genes are activated during development.

## Materials and Methods

### Design and production of DNA FISH oligopaint probes

The target genes and oligopaint probe sequences used in this study match those of our previous work [45] (Tables S2–S4 therein), and were produced and applied following our established oligopaint DNA FISH protocol [93]. The 8 genes for DNA FISH labeling were chosen based on the following criteria:

- Pol II Ser5P ChIP-seq enrichment in the promoter region, based on published data [143], with peaks called using the modified MACS2 implementation [38];
- low maternal loading, as identified based on stage-resolved, published RNA-seq data [132];
- different changes of RNA-seq transcript levels over the developmental stages in the different genes (Fig. S2).

Briefly, for each gene, a set of more than 800 probes with a length of 32 hybridizing nucleotides was designed that hybridize uniquely to regions of the zebrafish genome centered on the genes of interest. The design was carried out using the OligoLego program [88] and aimed for a density of 4 probes per kb, resulting in regions covered by each gene’s probe set in the range from 120–252 kb. The scripts employed in the gene selection, full sequence information on the probes included in the library and ordered oligopools (Twist Bioscience), as well as sequences of production primers are provided in our previous work [45].

After obtaining the ordered oligopool library and production primers, the production of oligopaint DNA FISH probes was carried out exactly as described in our previous work [93]. The protocol included an initial whole-library amplification by PCR, selective amplification of the probe set templates for a given gene by PCR, *in vitro* transcription from these selectively amplified templates, followed by reverse transcription under addition of a fluorescently labeled primer, resulting in Alexa 594-labeled DNA FISH hybridization probes.

### Zebrafish and experimental procedures

#### Zebrafish husbandry

All zebrafish husbandry complied with EU directive 2010/63/EU and German animal-protection law (Tierschutzgesetz §11, Abs. 1, No. 1), under the supervision of the Regierungspräsidium Karlsruhe, Baden-Württemberg, Germany (Aktenzeichen 35-9185.64/BH KIT). Embryos for all experiments were collected from spontaneous matings of adult zebrafish. After collection, embryos were dechorionated using Pronase and rinsed three times in E3 embryo medium and once in 0.3× Danieau’s solution. Embryos were then held in 0.3× Danieau’s solution at 28.5 °C in agarose-coated Petri dishes or six-well plates.

#### Whole-embryo preparation

Embryos were allowed to develop to the target stages (oblong, sphere, dome, 30% epiboly, and 50% epiboly). At each stage, batches of 5 embryos were placed in 2 mL Eppendorf tubes containing 1 mL of fixative (0.3× Danieau’s solution, 2% formaldehyde, 0.2% Tween-20) and fixed overnight at 4 °C. The following day, samples were rinsed three times in PBST (PBS with 0.1% Tween-20), and the animal caps were detached from the yolk with two fine forceps. Recovered animal caps were returned to a tube and either processed immediately or stored at 4 °C.

#### Sample permeabilization

Animal caps were permeabilized in 1 mL of freshly prepared permeabilization mix (PBS with 0.5% Triton X-100) for 15 min at room temperature, then rinsed once in PBST for 5 min and incubated in 0.1 N HCl for 5 min. Samples were next washed twice in 2× SSCT (5 min each), incubated in 2× SSCT with 50% formamide for 5 min at room temperature, and finally equilibrated in 2× SSCT with 50% formamide for 20 min at 60 °C. Animal caps were then without delay subjected to oligopaint DNA FISH and subsequent immunostaining.

#### Oligopaint FISH with Immunofluorescence

During the oligopaint DNA FISH procedure, a hybridization buffer was used, which was prepared at 4× stock concentration, the stock containing 40% dextran sulfate (w/v), 8× standard saline-sodium citrate buffer (SSC), and 0.8% Tween-20 (v/v) in technical water.

During the first step of the protocol, a hybridization mix was freshly prepared to a volume of 100 µL per sample, containing 50 µL formamide, 25 µL hybridization buffer, 2 µL RNase A (20 µg*/*µL), 1 µL of the oligopaint DNA FISH probe labeled with Alexa 594, and 22 µL technical water, resulting in an effective concentration of 10 nM of the oligopaint probe in the final mixture. The liquid still present in the tubes containing animal caps was removed and replaced by this hybridization mix. The samples were then kept at 90 °C for three minutes for denaturation, followed by a hybridization step at 37 °C overnight. From the moment of adding the hybridization mix, the samples were kept in dark by covering with aluminum foil.

Next the samples were washed four times with pre-heated 2× SSCT at 60 °C, followed by two wash steps with 2× SSCT at room temperature, each 5 minutes. Prior to immunostaining the samples were washed three times with PBST for 5 minutes each time. Afterwards the samples were blocked in 4% BSA in PBST for at least 30 minutes at room temperature. A primary antibody mixture was spiked into the samples and incubated overnight at 4 °C. On the next day the samples were washed three times with PBST, once with 4% BSA in PBST and the secondary antibody solution was applied over night at 4 °C. Finally the samples were washed three times with PBST.

For the mounting the animal caps were transferred in Vectashield onto a micro-slide, covered with a glass cover slip (#1.5 selected) and sealed with nail polish.

For each gene and developmental stage, two independent experimental repeats were carried out, resulting in a total of 3–6 embryos for which data were recorded and analyzed per gene-stage combination. The total number of detected nuclei and detected gene loci are given in Tab. 2.

#### Microscopy – iSIM

Microscopy data from Zebrafish embryos were recorded using a VisiTech iSIM high-speed super-resolution confocal microscope based on the instant-SIM principle, built on a Nikon Ti2-E stand. A Nikon 100x Oil Immersion objective (NA 1.49, SR HP Apo TIRF 100xAC Oil) and excitation lasers at 405, 488, 561, and 640 nm were used. Two Hamamatsu ORCA Flash4.0 V3 cameras were used for acquisition. In a given experimental repeat, the illumination and acquisition setting were kept constant.

### Microscopy-based analysis of transcription clusters and gene–cluster visits

#### Image import and organization

Confocal *z*-stacks acquired at multiple stage positions were read from the microscope .nd2 files and re-saved as individual three-dimensional image stacks, one per imaged field, each stored together with its lateral pixel size and axial *z*-step. Every stack was tagged with its experimental condition, defined by the combination of developmental stage (Oblong, Sphere, Dome, 30% Epiboly, and 50% Epiboly) and labeled gene (*drll.2*, *foxd5*, *gadd45ga*, *iscub*, *klf2b*, *ripply1*, *vamp2*, and *zgc:64022*), yielding 40 conditions in total. Each stack contained three fluorescence channels: elongating Pol II (phosphorylated on Serine 2 of the C-terminal domain heptad repeat, Pol II Ser2P), recruited Pol II (phosphorylated on Serine 5, Pol II Ser5P), and the oligopaint DNA FISH signal marking the genomic locus of the gene of interest. All segmentation and quantification described below were carried out on the full three-dimensional stacks.

#### Segmentation of cell nuclei

Nuclei were delineated on the recruited Pol II (Ser5P) channel, whose diffuse nucleoplasmic signal fills the nuclear volume. The channel was first passed through a difference-of-Gaussians band-pass filter, formed by subtracting a strongly smoothed copy (Gaussian kernel *σ* = 10 µm, capturing slowly varying cytoplasmic background) from a lightly smoothed copy (Gaussian kernel *σ* = 1.0 µm, suppressing pixel noise). The filtered volume was binarized at the intensity threshold that maximizes the between-class variance of the foreground and background intensity histograms (Otsu’s method). Candidate nuclei were obtained as 18-connected voxel components and were accepted only if their volume exceeded 40 µm^3^ and their three-dimensional solidity (the ratio of object volume to the volume of its convex hull) exceeded 0.7; these two criteria remove debris, incompletely imaged nuclei at the stack margins, and cells in prophase and cell division, characterized by concave boundaries.

#### Segmentation of Pol II clusters and gene loci

Pol II clusters and foci representing oligopaint DNA FISH-labeled genes were segmented inside the accepted nuclear masks.Clusters of recruited Pol II were segmented from the Ser5P channel after enhancement with a high-pass filter, formed by subtracting a smoothed copy of the image (Gaussian kernel *σ* = 0.5 µm) from the raw image. Segmentation then used a per-nucleus robust-background threshold, set at the mean plus 3.0 standard deviations of the intensities within that nucleus. A single Pol II cluster is frequently resolved by the microscope into several nearby but not directly touching voxel components, which the connected-component labeling would otherwise count as distinct objects. To recover the underlying cluster, the detected components were consolidated by density-based spatial clustering (DBSCAN) applied to their centroid coordinates. Components whose centroids lay within a linking distance of 0.5 µm were grouped, and the voxels of all components in a group were combined into one cluster. A minimum-points parameter of 1 was used, so that isolated components were kept as single-object clusters rather than being discarded as noise; the procedure therefore performs a single-linkage merge at the linking distance without removing any signal. Merged clusters were retained for analysis if their volume was equal to or greater than 0.08 µm^3^. We refer to these retained clusters as prominent Pol II clusters. Smaller Ser5P objects were not considered in any gene–cluster distance analysis. Gene loci were segmented from the oligopaint channel using a difference-of-Gaussians band-pass filter (small kernel *σ* = 0.07 µm, large kernel *σ* = 0.3 µm) and a per-nucleus threshold at the mean plus 5 standard deviations, consolidated in the same way as Pol II clusters but with a shorter linking distance of 0.2 µm, and retained as foci if larger than 0.05 µm^3^. Defining the thresholds relative to the intensity statistics of each individual nucleus makes the segmentation robust to nucleus-to-nucleus and field-to-field variation in staining and illumination.

For each segmented cluster and gene locus we recorded morphology quantifiers volume, solidity, and elongation, the last defined as the ratio of the major to the minor axis length of the object cross-section in its central plane. Channel intensities (Ser5P, Ser2P, and oligopaint) were quantified as the median voxel intensity within each object mask and were then divided by the median intensity of the whole nucleus in the same channel for normalization. Intensities are therefore reported throughout as a dimensionless enrichment relative to the nuclear background (a value of 1 denoting no enrichment), which allows direct comparison across nuclei, conditions, and imaging sessions. Each gene locus was assigned to the Pol II cluster closest to it, and the gene–cluster distance *d* was computed as the Euclidean distance between the two object centroids. This centroid-to-centroid distance *d* is used for all analyses except the inhibitor experiments.

#### Conventional and content-aware quality control

Segmented stacks passed through a three-stage quality-control procedure before being pooled by condition. In the first, canonical stage, every three-dimensional stack was inspected visually and discarded if it was compromised by dirt, tissue damage, or otherwise aberrant signal. The second, content-aware stage guarded against spurious oligopaint detections and channel cross-talk: a diploid nucleus that has completed DNA replication before division is expected to display at most four labeled foci for a single locus, so any stack containing one or more nuclei with more than four detected foci was removed in its entirety, preventing a small number of mis-segmented nuclei from biasing a condition. The third stage was a distribution-based control on cluster intensities. Pooling the prominent Pol II clusters (volume ≥ 0.08 µm^3^) across all stacks, we determined the 5- and 95-percentiles of cluster Ser5P and Ser2P enrichment as global reference limits; a stack was retained only if fewer than 20% of its clusters fell outside these limits in any single channel, which excludes fields with systematically shifted staining or acquisition while tolerating ordinary biological spread. After all three stages, 743 of the 937 acquired image stacks were retained. The resulting numbers of analyzed nuclei and detected gene loci for each of the 40 conditions are listed in Tab. 2.

### Statistical assessment of a linear relation between Pol II state and gene–cluster distance

#### Condition-level statistics and their uncertainty

For each of the 40 gene-stage combinations we computed the mean Pol II Ser5P and Ser2P enrichment at the oligopaint-labeled locus and the 5-percentile gene–cluster distance *d*. The latter is the value below which the closest 5% of gene–cluster distances fall for a given gene and stage. This metric captures the distance of closest approach, which is the quantity of interest for gene–cluster visits, while remaining insensitive to the many detected loci that lie far from any cluster. 95% confidence intervals were obtained by resampling the detected loci within each condition with replacement (500 bootstrap resamples) and recomputing all three statistics from each resample. Because distance and intensity are measured from the same locus, resampling was performed jointly for all properties, preserving within-condition correlation.

#### Plane fit

The 5-percentile distance was modelled as a linear function of the Pol II Ser5P and Pol II Ser2P enrichment,

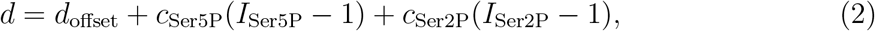

with both enrichment values offset by 1, the general nucleus background level, so that *d*_offset_ is the fitted distance in the absence of enrichment. The parameters *d*_offset_, *c*_Ser5P_, and *c*_Ser2P_ were estimated by ordinary least squares over the 40 conditions. We report *R*^2^, adjusted *R*^2^, the residual standard error, the overall *F* test, and 95% confidence intervals on each coefficient.

#### Bootstrap of the fit

To propagate measurement uncertainty into the fitted relation, the plane was refitted to each of the 500 bootstrap replicates of the complete 40-condition dataset. We report the median and central 95% interval of *R*^2^ and of each coefficient across replicates, together with the proportion of replicates in which each coefficient retained its sign.

#### Leave-one-gene-out cross-validation

The 40 conditions are not independent: the 5 stages of a given gene form a single developmental trajectory. To test whether the fitted relation generalizes across genes rather than accommodating each gene separately, we withheld all 5 conditions of one gene, fitted the plane to the remaining 35 conditions, and predicted the 5 withheld conditions. Repeating this for all 8 genes yielded a held-out prediction for every condition, from which we computed a cross-validated coefficient of determination,

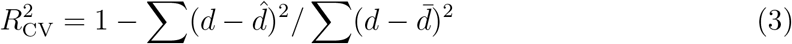

and the corresponding RMSE. We additionally report the range of fitted coefficients across the 8 folds as a measure of stability. Because the sampling distribution of an extreme quantile (such as the 5-percentile distance, *d*) is skewed, uncertainties in *d* are reported as bootstrap percentile intervals rather than symmetric standard errors, and residuals were not standardized against them.

#### Pseudo-time reconstruction of gene–cluster visits

Because oligopaint DNA FISH requires fixation and therefore captures each gene copy at a single instant, we reconstructed the temporal course of a gene–cluster visit computationally, by ordering the fixed observations of a condition along a cyclic pseudo-time coordinate. Each gene–cluster pair was represented by a ten-component feature vector: the gene–cluster distance; the oligopaint, Ser5P, and Ser2P enrichments measured at the gene locus; the Ser5P, Ser2P, and oligopaint enrichments measured at the associated cluster; and the cluster volume, solidity, and elongation. Principal component analysis was performed on the pooled feature vectors of all conditions, and the observations of a chosen target condition were projected onto the first three principal components. To consistently define the cyclic coordinate, the principal components were reordered to place those carrying the largest loadings on gene–cluster distance and on cluster elongation first, and the projection plane was recentered on a fixed reference point (*PC*_1_ = −2*, PC*_2_ = −0.2) and rotated so that the direction from this point toward the centroid of the 50 observations with the smallest gene–cluster distance pointed along the positive horizontal axis. Each observation was then mapped to an angle in this plane using the two-argument arctangent. The angles were sorted and rescaled to a pseudo-time coordinate *s* spanning the interval [0, 1]. Due to the preceding rotation operation, the closest approach of a given gene to Pol II clusters was registered to *s* ≈ 0.5. Pseudo-time courses of recruited Pol II, elongating Pol II, and gene–cluster distance were summarized by a moving average along *s*, and confidence intervals were estimated by bootstrap resampling of the median (*n* = 500 resamples) within a sliding window of width 0.1 in *s*. For the grouped display in Fig. 2C, individual gene-stage conditions were classified by their mean oligopaint-locus Pol II enrichments into “non-visiting” (*I*_S5P_ ≤ 1.05 and *I*_S2P_ *<* 1.075; *n* = 12 conditions), “inactive visitor” (*I*_S5P_≥ 1.125 and *I*_S2P_ *<* 1.075; *n* = 7), and “hyperactive visitor” (*I*_S5P_ ≥ 1.075 and *I*_S2P_ ≥ 1.075; *n* = 7).

### Comparison with metabolically labeled RNA-seq

#### Source data

Zygotic transcript levels were taken from published 3’ mRNA SLAMseq time course data [9]. For these data, zebrafish embryos were injected with 4-thiouridine at the one-cell stage and total RNA was collected at nine timepoints between 0.75 h and 5.5 h post fertilization, in two independent biological replicates, together with three uninjected (−4sU) control samples. We obtained raw and processed data from the Gene Expression Omnibus under accession GSE185283 (https://www.ncbi.nlm.nih.gov/geo/query/acc.cgi?acc=GSE185283). We used the per-counting-window tables produced by SLAM-DUNK (*_perCW.tsv.gz) for the *Danio rerio* platform GPL18413, together with the series matrix file mapping GSM accessions to sampling timepoint and treatment. Counting windows correspond to the stage-specific mRNA 3’ end annotation on GRCz11 [55] generated in the published work [9]. Gene identifiers and nomenclature history were resolved against ZFIN [16]; in particular *drll.2* (ZFIN ZDB-GENE-060531-125, Ensembl ENSDARG00000035150) appears in the SLAMseq annotation under its previous symbol *si:dkey-261j4.4*.

#### Quantification of zygotic transcript levels

For a set *S* of counting windows, reads and nucleotide-conversion counts were summed across *S* and the T*>*C conversion rate computed as 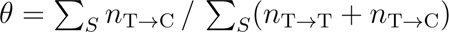. The labeled (zygotic) fraction was obtained by rescaling *θ* between a background and a full-labeling rate,

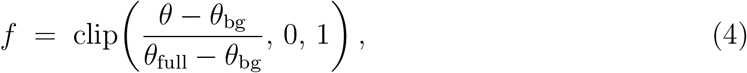

where *θ*_bg_ = 5.0 × 10*^−^*^4^ is the transcriptome-wide conversion rate in the three uninjected control samples and *θ*_full_ = 0.0873 is the conversion rate of the pure zygotic reference genes *vox*, *ved* and *vent* at ≥ 4.5 h post fertilization, consistent with the median per-gene rate of approximately 7.9 % reported in the original publication [9]. Zygotic transcript level was then expressed as library-size-normalized labeled reads, 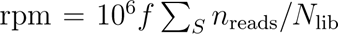, with *N*_lib_ the total counting-window reads of that sample.

#### Definition of the labeled region

Each oligopaint probe set tiles 120–252 kb centered on its target gene, so the Pol II signal measured at a labeled locus reflects the whole labeled region rather than the target gene alone. We therefore quantified transcription over the entire region. Because the coordinates recorded in the probe design file are not on GRCz11 for all targets — four target genes fall outside their stated interval and one is assigned to a different chromosome, consistent with design against an earlier assembly — each labeled region was reconstructed on GRCz11 as the annotated position of the target gene ± half the measured oligo span of that probe set. All annotated counting windows falling entirely inside this interval were pooled. Region membership is reported in Supplementary Table S1. Results are reported both for the pooled region (primary) and for the target gene alone (reference).

#### Production rates

Replicate levels were averaged and linearly interpolated onto the imaged stages, placed on the SLAMseq time axis at oblong (3.7 hpf, times matched to original publication), sphere (4.0 hpf), dome (4.5 hpf), 30% epiboly (5.0 hpf), based on the staging timepoints of the original publication [9]. The 50% epiboly stage (5.5 hpf) was used to obtain data, but not placed in the analysis outcomes, because differences between consecutive stages were calculated and no later stage after 5.5 hpf was available in the data set. The zygotic production rate at a stage was taken as the forward difference to the next stage divided by the elapsed time,

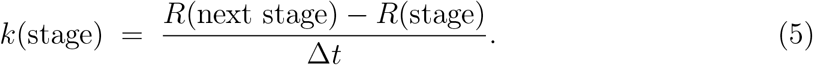

No smoothing, curve fitting or truncation of negative values was applied. Negative rates occur where degradation exceeds synthesis within an interval; since 3’ mRNA sequencing measures accumulated transcript rather than nascent RNA, *k* is a net accumulation rate and not a pure synthesis rate.

#### Predicted gene–cluster distance

Predicted distances were computed from the multivariate linear relation fitted to the imaging data,

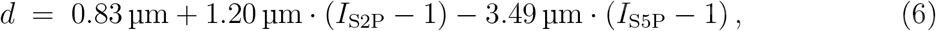

using the per-condition mean Pol II Ser5P and Ser2P enrichments.

### Statistics

Association between production rate and gene–cluster distance was assessed by Spearman rank correlation (*ρ*), chosen because the rate distribution is strongly skewed and contains large negative excursions. Observations were pooled across genes and stages without centering (*n* = 28; seven genes × four stages). *ripply1* was excluded because its labeled region does not exceed 1 rpm at any timepoint, so its rate is numerically zero throughout; 50% epiboly was excluded because 5.5 hpf is the final sample of the series and no forward interval exists for the calculation of RNA production. The two tests within each quantification form one Holm–Bonferroni family and were corrected separately; the target-gene analysis is reported as a robustness reference rather than a second primary analysis:

| Quantification | Distance | *ρ* | *p* | *p*<sub>Holm</sub> |
|---|---|---|---|---|
| *Labeled region* (primary) |  |  |  |  |
|  | measured | −0.460 | 0.0138 | 0.0277 |
|  | predicted | −0.407 | 0.0315 | 0.0315 |
| *Target gene only* (reference) |  |  |  |  |
|  | measured | −0.635 | 0.0003 | 0.0006 |
|  | predicted | −0.578 | 0.0013 | 0.0013 |

### Chemical perturbation of gene–cluster visits

#### Inhibitor treatment of whole Zebrafish embryos

We treated zebrafish embryos with the chemical inhibitors flavopiridol (concentration 10 µM in 0.3× Danieau’s solution, stock concentration 12.5 mM) and JQ-1 (concentration 10 µM, stock concentration 50 mM). We started the 30-min treatment so that embryos could be collected and fixed at sphere stage; control-treated embryos were kept in parallel and collected at the same time point at the sphere stage. At this concentration and treatment duration, flavopiridol effectively suppresses Pol II Ser2P in zebrafish embryos [93, 62].

Combined staining by indirect immunofluorescence and oligopaint DNA FISH was carried out for the genes *iscub*, *zgc:64022*, and *foxd5*. The oligopaint probe sets and antibody combinations were identical, but antibodies were more strongly diluted based on experimental experience from the experiments without inhibitors (Tab. 1). For each gene, two independent experimental repeats were carried out, with at least 10 embryos in total per gene and inhibitor combination. Per embryo, 5 volumetric stacks were recorded at non-overlapping positions. The number of detected nuclei and oligopaint foci is shown in Tab. 3.

**Tab. 3:**
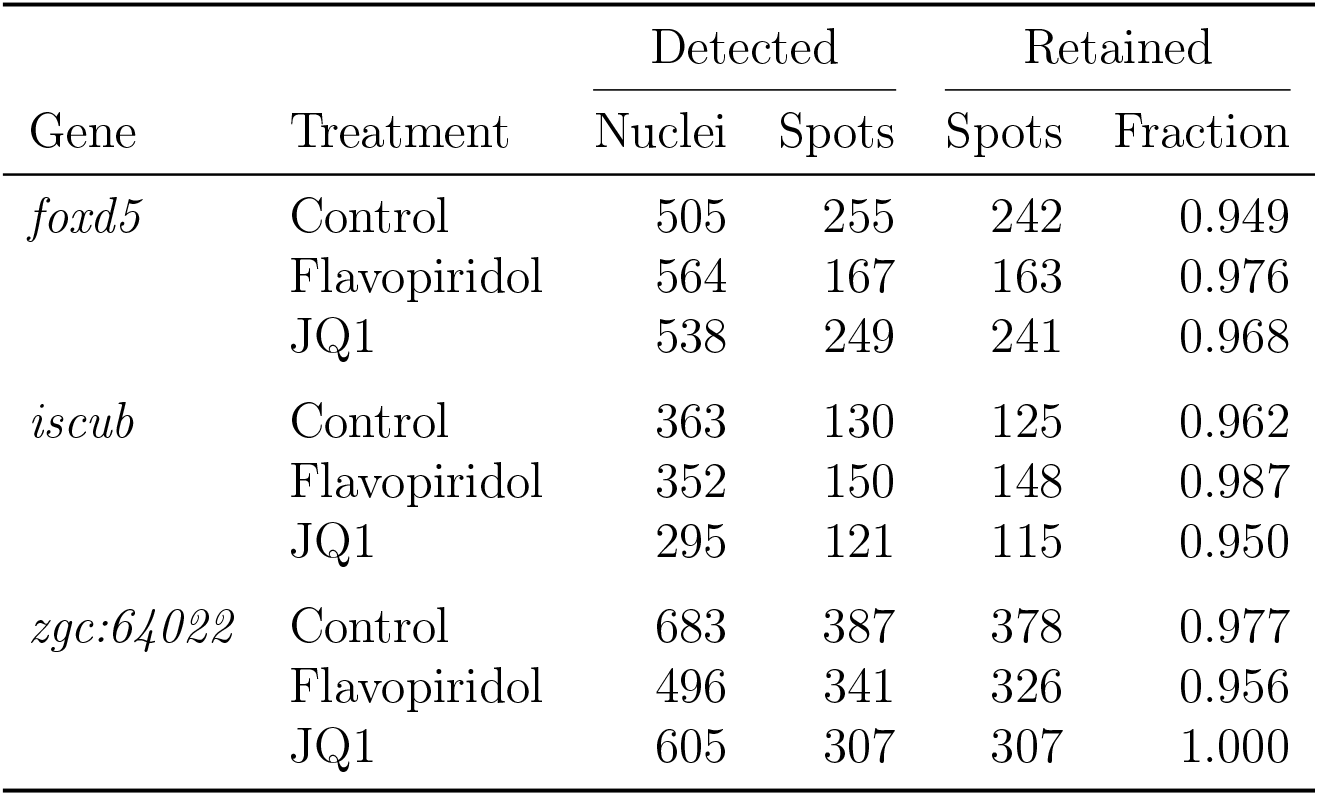
Segmented nuclei, detected oligopaint spots, and spots admitted to the statistical comparison, per gene and treatment condition at sphere stage. Spots were retained if the volume of their parent nucleus fell within [40,500] µm^3^ and the nucleus contained at least one prominent Pol II Ser5P cluster. The volume bounds exclude merged nuclei and fragments arising from segmentation, and the same absolute thresholds were applied to every condition.

|  |  | Detected |  | Retained |  |
| Gene | Treatment | Nuclei | Spots | Spots | Fraction |
|---|---|---|---|---|---|
| *foxd5* | Control | 505 | 255 | 242 | 0.949 |
|  | Flavopiridol | 564 | 167 | 163 | 0.976 |
|  | JQ1 | 538 | 249 | 241 | 0.968 |
| *iscub* | Control | 363 | 130 | 125 | 0.962 |
|  | Flavopiridol | 352 | 150 | 148 | 0.987 |
|  | JQ1 | 295 | 121 | 115 | 0.950 |
| *zgc:64022* | Control | 683 | 387 | 378 | 0.977 |
|  | Flavopiridol | 496 | 341 | 326 | 0.956 |
|  | JQ1 | 605 | 307 | 307 | 1.000 |

**Tab. 4:** Shift in gene–cluster distance under inhibitor treatment, relative to the control of the same gene. Distances were measured from each oligopaint spot to the surface of the nearest prominent Pol II Ser5P cluster (*d*_surf_), and the two distributions were compared by a two-sample rank test. *P*_closer_ is the probability that a randomly drawn treated locus lies nearer a cluster than a randomly drawn control locus, so that 0.5 indicates no shift and values above 0.5 indicate a shift toward clusters. The Hodges–Lehmann estimator (HL) is the median of all pairwise differences between treated and control distances, in µm, so that negative values indicate a shift toward clusters. Both statistics use every detected locus rather than a summary of the distribution. Confidence intervals are bootstrap percentile intervals over loci. *p*-values are from 10^4^ label permutations, two-sided, and were corrected for multiple testing across the six gene–treatment contrasts by the Holm procedure.

| Gene | Treatment | *P*<sub>closer</sub> | 95% CI | HL [µm] | 95% CI | *p* | *p*<sub>Holm</sub> |
|---|---|---|---|---|---|---|---|
| *foxd5* | Flavopiridol | 0.510 | [0.452, 0.568] | −0.032 | [−0.218, 0.156] | 0.729 | 1.000 |
|  | JQ1 | 0.546 | [0.494, 0.596] | −0.147 | [−0.315, 0.020] | 0.081 | 0.324 |
| *iscub* | Flavopiridol | 0.522 | [0.451, 0.590] | −0.062 | [−0.278, 0.152] | 0.532 | 1.000 |
|  | JQ1 | 0.516 | [0.444, 0.591] | −0.052 | [−0.285, 0.172] | 0.669 | 1.000 |
| *zgc:64022* | Flavopiridol | 0.558 | [0.516, 0.601] | −0.165 | [−0.290, −0.044] | **0.007** | **0.042** |
|  | JQ1 | 0.547 | [0.502, 0.590] | −0.139 | [−0.270, −0.006] | **0.033** | 0.163 |

The estimation of gene–cluster distances was adjusted to compensate for changes in Pol II Ser5P cluster morphology, specifically unfolding and splitting of clusters in response to JQ1 and rounding-up of clusters in response to flavopiridol [93, 62]. Specifically, a signed Euclidean distance transform was applied to a segmentation mask image composed of all masks of prominent Pol II Ser5P clusters within the segmentation mask of a given nucleus. The distance was then extracted as the value of that image at the position of the centroid of the segmentation mask of a given oligopaint focus. We refer to this distance as the gene–cluster surface distance, *d*_surf_, to distinguish it from the centroid-to-centroid distance *d*. For the following analysis, only nuclei with at least one prominent Pol II Ser5P cluster and in a nuclear volume range [40, 500] µm^3^ were considered to overcome biasing changes from inhibitor treatment. The removal rates in this procedure were 5.01% or less (Tab. 3).

#### Statistical comparison of gene–cluster distances

Each inhibitor treatment was compared against the control treatment of the same gene. Comparisons were carried out separately for each gene, so that no assumption of a common effect across genes was required. The distributions of gene–cluster distances are broad and right-skewed, and a difference of means would be sensitive to the extended tail of loci far from any cluster. We therefore used a two-sample rank comparison (Mann–Whitney), which is determined by the ordering of the pooled observations and not by the magnitude of the largest distances.

Two effect sizes are reported. The first, *P*_closer_, is the probability that a randomly drawn treated locus lies nearer a cluster than a randomly drawn control locus, with tied values counted as one half. Writing 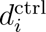 for the gene–cluster distance of control locus *i* and 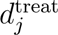 for that of treated locus *j*, and with *n*_ctrl_ and *n*_treat_ the respective numbers of loci,

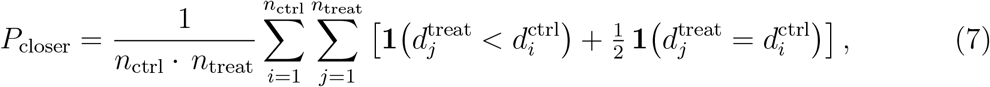

where **1**(·) is the indicator function, equal to one if its argument is true and zero otherwise. Every pair of one control and one treated locus therefore contributes once, and *P*_closer_ is the Mann–Whitney *U* statistic normalized by the number of such pairs. A value of 0.5 indicates no shift, and values above 0.5 indicate a shift toward clusters. The second is the Hodges–Lehmann estimator, the median of all pairwise differences between treated and control distances, which expresses the same shift in micrometers and, as a median, is not displaced by individual outlying loci. Both statistics use every detected locus. Confidence intervals for both were obtained as percentile intervals from 2, 000 bootstrap resamples of loci within each condition.

Significance was assessed by permutation. The two conditions of a comparison were pooled, randomly re-split into groups of the original sizes *n*_ctrl_ and *n*_treat_, and the rank statistic recomputed, for 10^4^ permutations. Holding the group sizes fixed ensures that any dependence of the statistic on sample size enters the null distribution in the same way as it enters the observed value. Two-sided *p*-values were computed as (1 + *k*)*/*(1 + *B*), where *k* is the number of permutations reaching or exceeding the observed statistic in absolute value and *B* is the number of permutations, so that no *p*-value is reported as exactly zero. Permutation *p*-values agreed with a tie-corrected normal approximation of the rank statistic to within 0.001 in all comparisons.

Individual oligopaint foci were treated as independent observations, as analyzed previously [45], because foci are sampled across many nuclei and embryos and each locus interacts locally with its immediate chromatin microenvironment. The family of tests comprises the six combinations of three genes and two inhibitors, and *p*-values were corrected across this family for multiple testing by the Holm step-down procedure. Both raw and corrected *p*-values are reported in Tab. 4.

### Molecular dynamics simulation of gene–cluster visits

#### Simulation framework and time units

To examine how the observed gene–cluster behaviors emerge from a small set of physical affinities, we implemented a coarse-grained molecular-dynamics model in LAMMPS, driven by a Python control layer that implements reactions. Chromatin is represented by bead–spring polymers. Each bead represents a 10 kb segment and neighboring beads are joined by harmonic bonds. Recruited Pol II (Ser5P) and RNA-binding proteins (RBPs) are implemented as single point particles. The size of individual chromatin beads as well as point particles is set purely by the repulsion range of their pairwise potential rather than by an explicit hard sphere. Particle motion is implemented as Newtonian dynamics in reduced Lennard-Jones units with a timestep of Δ*t* = 0.005, under a Langevin thermostat (reduced temperature 1, damping 0.5) that supplies thermal motion and drag. After a unit time interval in LAMMPS (200 time steps of length Δ*t*), the Python layer is activated: all particle positions and defined observables (see below) are recorded, particle state transitions are evaluated (“reactions”, see below), and new particle positions and states are written to an LAMMPS instruction file. Each production trajectory comprises 2000 unit-time Python steps. The reduced-unit clock unit time is transferred to physical time by matching against the process of chromatin decompaction following cell division. Zebrafish chromosomes progress from the condensed telophase state to an evenly chromatin-filled interphase nucleus within ∼ 5 min. In the simulations, an even distribution of chromatin is achieved within ∼ 500 unit time steps, so that we calibrate the unit time Python step to 0.6 s. In consequence, a full 2000-step trajectory corresponds to ∼ 20 min of real time.

#### Model components and particle numbers

The chromatin polymer comprises 370 beads (*σ*), where one bead represents 10 kb of sequence and is assigned an effective diameter *σ* = 60 nm, consistent with the physical size–length scaling measured for active chromatin by super-resolution imaging [11] and standard imaging-based length calibration of coarse-grained chromatin polymer models [18]. Beads carry one of several subtypes: a 50-bead super-enhancer block, a promoter-proximal affinity region of adjustable length (*L_p_* = 1–3 beads, 10–30 kb) that switches between states (inactive, induced, and active), and inert chromatin (all beads not assigned to the previous subtypes). Two independent polymers are built from these beads: a left-hand chain (123 beads) carrying the central super-enhancer, and a right-hand chain (246 beads) carrying the promoter and its adjacent gene body. In addition to chromatin, the box contains 370 recruited Pol II (S5P) particles and 550 mobile RNA-binding-protein (RBP) particles. RBP particles are an integral part of forming a realistic chromatin architecture in this simulation: initially, RBPs are not bound by RNA, then gradually converted into RBP-RNA ribonucleoprotein (RNP) complexes during the initial 500 unit time steps. Unbound RBPs do not exhibit repulsion from chromatin and allow initially flexible extension of the chromatin into the simulation space; RNPs and chromatin repel each other, thereby driving chromatin microdomain formation (see [53]). In our visualization, RBP and RNP particles are not shown to improve visibility of all other elements. Ser5P and RBP are given an effective diameter of 0.3 *σ* = 18 nm, whereas RNP, once formed, takes the full chromatin diameter *σ* = 60 nm. The overall particle numbers and the simulation box size are identical across all simulations, only the gene-design parameters vary between runs.

#### Box geometry and initial conditions

All particles are confined within a rectangular “shoe-box” domain of 26*σ* × 19*σ* × 14*σ* (1560 nm× 1140 nm× 840 nm), a volume chosen to approximately match the length scales of sub-micron chromatin-depleted pockets that confine the contacts of genes with Pol II clusters in vivo [53, 93]. The shoe-box domain is bounded by harmonic walls on all six faces. The super-enhancer-bearing chain is anchored by both ends to the left wall and the promoter/gene-bearing chain to the right wall, so that enhancer–promoter contacts require motion across the box.

#### Interaction potentials

All non-bonded interactions are described by one family of pair potentials, a Lennard-Jones potential with a softened core. For two particles at distance *r*, the energy is

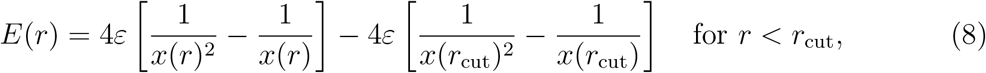

where

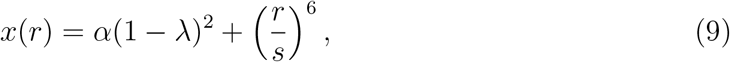

and *E*(*r*) = 0 for *r* ≥ *r*_cut_. The term *α*(1 − *λ*)^2^ keeps the energy finite when two particles overlap. With *λ* = 0.2 and *α* = 0.5, the energy at full overlap is about 27 *ε*. This softened core is needed because reactions change particle types during the simulation. A type change can suddenly place two particles closer together than their new repulsion range. With a hard core, such events would generate large forces and destabilize the integration. The potential is truncated at the cut-off *r*_cut_ and shifted, so that the energy decays continuously to zero at *r*_cut_. The truncation restricts interactions to nearby particles, which avoids a computational cost that scales as *O*(*N* ^2^) with the number of particles *N*. Each pair of species *i* and *j* is characterized by its mean effective diameter *d_ij_*, the interaction strength *ε*, and two scale factors *a* and *b*. These set the length scale *s* = *a d_ij_* (2*/δ*)^1^*^/^*^6^ and the cut-off *r*_cut_ = *b d_ij_ δ*^1^*^/^*^6^, with *δ* = 2 − *α*(1 − *λ*)^2^. This choice places the potential minimum at *r*_min_ = 2^1^*^/^*^6^*a d_ij_*, as for a standard Lennard-Jones potential with diameter *a d_ij_*. Purely repulsive pairs use *a* = *b*, so that the cut-off (≈ 1.09 *a d_ij_*) lies just below the potential minimum and only the repulsive part acts. For these pairs, *a* = 1 gives plain excluded volume, and *a >* 1 gives an increased repulsion range. Attractive pairs use *a* = 1 and *b* = 2.5, which yields a potential well of depth ≈ *ε* at *r*_min_ and a cut-off at ≈ 2.73 *d_ij_*. The potentials were tabulated at 30,000 points on a grid equidistant in *r*^2^ between 0.0001 *σ* and 3 *σ*, and were evaluated during the simulation from a 2000-point linearly interpolated lookup table. The parameters of all species pairs are listed in Table 5.

**Tab. 5:**
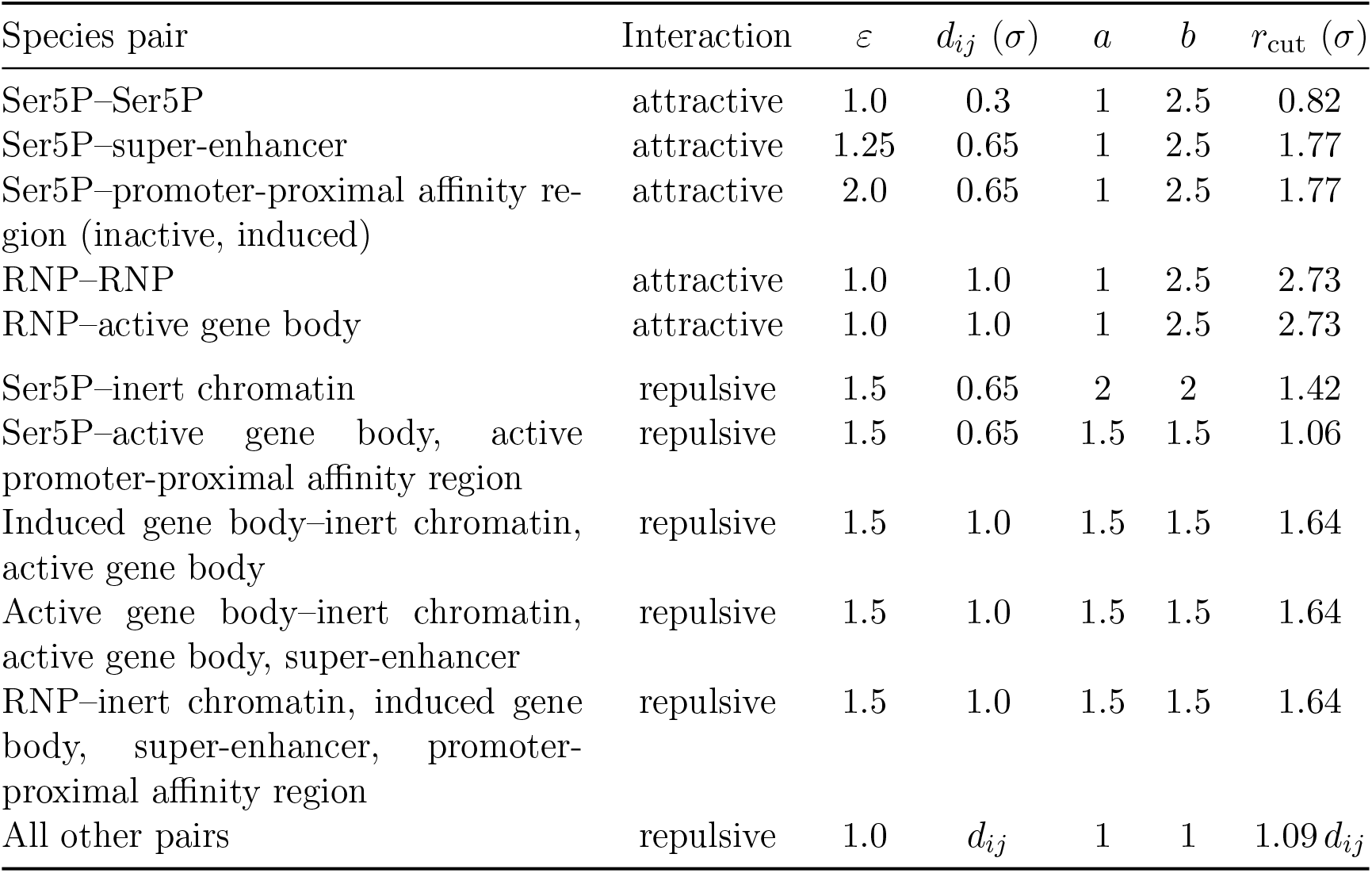
Pair potential parameters of the production phase, from Python step 10 onward. Before step 15, Ser5P interacts with all species through excluded volume only. Effective diameters are *σ* for chromatin beads and RNPs and 0.3 *σ* for Ser5P and RBPs. *d_ij_* is the mean diameter of the two species. Inert chromatin includes the inactive gene body. Energies are given in units of the thermal energy.

| Species pair | Interaction | *ε* | *d<sub>ij</sub>* (*σ*) | *a* | *b* | *r*<sub>cut</sub> (*σ*) |
|---|---|---|---|---|---|---|
| Ser5P–Ser5P | attractive | 1.0 | 0.3 | 1 | 2.5 | 0.82 |
| Ser5P–super-enhancer | attractive | 1.25 | 0.65 | 1 | 2.5 | 1.77 |
| Ser5P–promoter-proximal affinity re-gion (inactive, induced) | attractive | 2.0 | 0.65 | 1 | 2.5 | 1.77 |
| RNP–RNP | attractive | 1.0 | 1.0 | 1 | 2.5 | 2.73 |
| RNP–active gene body | attractive | 1.0 | 1.0 | 1 | 2.5 | 2.73 |
| Ser5P–inert chromatin | repulsive | 1.5 | 0.65 | 2 | 2 | 1.42 |
| Ser5P–active gene body, active promoter-proximal affinity region | repulsive | 1.5 | 0.65 | 1.5 | 1.5 | 1.06 |
| Induced gene body–inert chromatin, active gene body | repulsive | 1.5 | 1.0 | 1.5 | 1.5 | 1.64 |
| Active gene body–inert chromatin, active gene body, super-enhancer | repulsive | 1.5 | 1.0 | 1.5 | 1.5 | 1.64 |
| RNP–inert chromatin, induced gene body, super-enhancer, promoter-proximal affinity region | repulsive | 1.5 | 1.0 | 1.5 | 1.5 | 1.64 |
| All other pairs | repulsive | 1.0 | *d<sub>ij</sub>* | 1 | 1 | 1.09 *d<sub>ij</sub>* |

The resulting attractive and repulsive interactions between species are summarized as an interaction matrix in Fig. 3B. Recruited Pol II (Ser5P) has an affinity to itself, to the super-enhancer, and most strongly to the promoter-proximal affinity region. This reproduces the demixing of inert chromatin from Pol II-enriched regions and the surface condensation of clusters at regulatory elements [130, 53, 93, 52]. Ser5P is repelled from inert chromatin with an increased repulsion range. The interactions of the gene change with its transcriptional state. An inactive gene interacts like inert chromatin. An induced gene body repels inert chromatin and RNPs with an increased range. An active gene body repels inert chromatin, the super-enhancer, other gene beads, and Ser5P with an increased range. This implements the experimentally observed expulsion of active genes from clusters [44, 51, 93, 126]. Upon activation, the affinity-region beads also switch to a state that repels Ser5P. The active gene body attracts RNPs, representing the association of RNA-binding proteins with nascent transcripts. RNPs attract each other and are repelled from inert chromatin, the super-enhancer, and the promoter-proximal affinity region. RBPs interact with all species through excluded volume only.

#### Soft-phase equilibration

All repeats with the same promoter-proximal affinity region length start from the same initial configuration, which is read from a LAMMPS data file. In this configuration, each chromatin chain is laid out as a straight line next to its anchoring wall, while the promoter-proximal affinity region and gene beads are placed at the center of the box. S5P particles are placed uniformly at random in the half of the box that contains the super-enhancer. RBP particles are placed uniformly at random throughout the box. Individual repeats differ in the random seed of the Langevin thermostat and in the random draws of the reaction network.

Each run begins with a soft-start period that relaxes the initial configuration before the production potentials are applied. The soft-start phase covers the first 9 Python steps and is part of the 2000-step trajectory. During this phase, all attractive interactions are switched off. Non-bonded particles interact only through a purely repulsive soft potential, *E*(*r*) = *A* [1 + cos(*πr/r*_cut_)] for *r < r*_c_, where *r*_cut_ is the repulsion range of the pair. The amplitude *A* is ramped linearly from 0 toward 60, so that overlapping particles are pushed apart gradually rather than experiencing the large forces a hard potential would generate. In parallel, the rest length of the chromatin bonds is grown linearly from 0.033 *σ* toward its nominal value of 1.0 *σ*, so that the polymers expand smoothly to their equilibrium spacing. Both ramps are scheduled over 10 Python steps and reach 90% of their end values when the soft-start phase ends. At Python step 10, the soft potential is replaced by the tabulated softened Lennard-Jones potentials (Table 5), and the bond rest length returns to its nominal value. S5P particles interact through excluded volume only until their interactions are switched on at Python step 15. This procedure yields a relaxed, overlap-free starting configuration and prevents numerical instabilities at the onset of the production run.

#### Reaction network and simulation timeline

State transitions of individual particles and chromatin segments (“reactions”) are handled by the Python layer as a reaction network wrapped around the LAMMPS dynamics (Fig. 3C). Reactions are only evaluated after the soft-phase equilibration. In our simulations, phosphorylation and dephosphorylation of not chromatin-bound Pol II is disregarded for simplicity, so that all S5P particles are assumed to be consistently in the Ser5-phosphorylated state and no reaction step is considered explicitly. The interactions between S5P particles are enabled early (Python step 15). RBPs are represented in the simulation as 550 particles and this number is conserved for the entire simulation. RNA-bound RNA-binding proteins (ribonucleoprotein complexes, RNP) are produced by converting existing RBP particles. Starting from Python step 0, a global ramp converts RBP into RNP so that the RNP fraction of the combined pool rises linearly toward a terminal value of 0.9, reached at Python step 500. This ramp is applied uniformly and without reference to the state of the modeled gene, so as to represent ongoing transcription throughout the entire cell nucleus resulting in a global build-up of RNA [53].

The gene is initialized as inactive, and transitions into the induced state at Python step 150. From the induced state, transcriptional activation proceeds in two stages. First, when the number of S5P particles within a counting radius of *r*_count_ = 3*σ* (180 nm; i.e. a 360 nm-diameter sphere) around the promoter position exceeds an activation threshold *T*_act_, the gene becomes eligible for activation. Second, an eligible gene is activated stochastically: at every Python step for which the within-sphere count of S5P particles remains above threshold, the gene is converted to the active state with a fixed per-step probability *P*_act_. This per-step probability is determined as *P*_act_ = 0.6 s · *k*_act_ (linear approximation for short times) by the single activation-rate parameter of the model *k*_act_. On activation all chromatin monomers of the gene body are reassigned to the “active” subtype and become repulsive to Ser5P. The gene body then reverts to the inactive state after a fixed active lifetime of 50 Python steps (30 s), in line with estimates for zebrafish zygotic genes from previous work [45].

#### Design parameters

Table 6 collects the model parameters, separating those that were estimated and then held fixed across all runs from the three gene-design parameters that were varied in a factorial parameter scan. Reduced Lennard-Jones (LJ) units are used internally; the chromatin bead diameter *σ* = 60 nm and the calibrated Python-step duration 0.6 s convert reduced lengths and times to physical units. The factorial scan of three gene-design parameters covered the following values in all possible combinations:

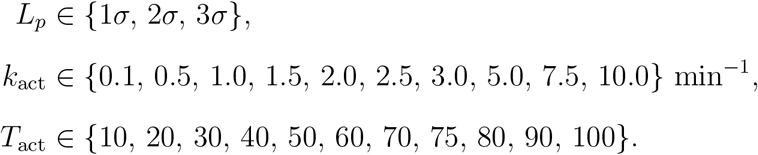

**Tab. 6:** Parameters of the coarse-grained gene–cluster simulation. Fixed parameters were estimated once (see justification below) and held constant across all runs; the three gene-design parameters were varied over the listed ranges in a full factorial scan. Reduced Lennard-Jones (LJ) units are converted to physical units using *σ* = 60 nm and Δ*t*_step_ = 0.6 s.

| Parameter | Symbol | Value | Unit |
|---|---|---|---|
| *Chromatin discretization and particle sizes (fixed)* |  |  |  |
| Genomic size per chromatin bead | — | 10 | kb |
| Chromatin bead diameter | *σ* | 60 | nm |
| Ser5P (Pol II) particle diameter | *σ*<sub>S5P</sub> | 0.3 *σ* = 18 | nm |
| RBP particle diameter | *σ*<sub>RBP</sub> | 0.3 *σ* = 18 | nm |
| RNP particle diameter | *σ*<sub>RNP</sub> | 1.0 *σ* = 60 | nm |
| *Chromatin architecture (fixed)* |  |  |  |
| Chromatin beads (two polymers) | — | 370 | beads |
| Super-enhancer block | — | 50 | beads |
| Gene-body length | — | 5 | beads |
| Simulation box | *L<sub>x</sub>*×*L<sub>y</sub>*×*L<sub>z</sub>* | 26×19×14 (1560×1140×840) | *σ* (nm) |
| *Mobile protein pool (fixed)* |  |  |  |
| S5P particles | *N*<sub>S5P</sub> | 370 | particles |
| RBP particles (initial, conserved) | *N*<sub>RBP</sub> | 550 | particles |
| RNP particles (initial) | — | 0 | particles |
| Terminal RNP fraction of pool | *f*<sub>RNP</sub> | 0.9 | — |
| *Integration and thermostat (fixed)* |  |  |  |
| LJ timestep | Δ*t* | 0.005 | reduced LJ time |
| LAMMPS steps per Python step | *t*<sub>run</sub> | 200 | steps |
| Python-step duration | Δ*t*<sub>step</sub> | 0.6 | s |
| Trajectory length | — | 2000 (∼20) | Python steps (min) |
| Langevin temperature | *T*<sup>\*</sup> | 1 | reduced |
| Langevin damping | — | 0.5 | reduced LJ time |
| *Reaction network and readout (fixed)* |  |  |  |
| Soft-phase duration | *t*<sub>soft</sub> | 10 | Python steps |
| Ser5P interactions enabled | *t*<sub>S5P</sub> | 15 | Python step |
| Induction/activation enabled | *t*<sub>ind</sub> | 150 | Python step |
| Active-gene lifetime | — | 50 (30) | Python steps (s) |
| Ser5P counting radius | *r*<sub>count</sub> | 3 *σ* = 180 | nm |
| Pol II number fraction in clusters | *f*<sub>S5P</sub> | 0.1 | — |
| *Gene-design parameters (varied; ranges scanned)* |  |  |  |
| Promoter-proximal affinity region length | *L<sub>p</sub>* | 1, 2, 3 (60, 120, 180) | *σ* (nm) |
| Activation rate | *k*<sub>act</sub> | 0.1–10.0 (10 values) | min<sup>−1</sup> |
| Activation threshold | *T*<sub>act</sub> | 10–100 (11 values) | S5P particles |

For each combination of parameter values, 60 independent repeats were simulated with different random seeds to comprehensively sample the stochastic activation dynamics.

#### Justification of estimated parameter values

Several fixed parameters are motivated where they are first introduced above:

- The box length is chosen so that a chromatin-depleted pocket of approximately 500–1000 nm diameter along the long axis of the box is obtained, matching the correlation length that quantifies the typical length scale of euchromatin patterning of ≈ 500 nm.
- The chromatin bead diameter is tied to super-resolution estimates of euchromatin compaction.
- The Python-step duration is calibrated against the time chromatin takes to decondense after mitosis.
- The active-gene lifetime matches the transcript-completion time in the measured single-gene traces.
- The constancy of the RBP pool is argued as a deliberate boundary condition, with conversion to RNP reflecting increasing RNA levels from transcription throughout the nucleus.
- The Pol II number fraction *f*_S5P_ is derived from published condensate stoichiometries.

The remaining estimated values are set as follows. The total number of chromatin beads was chosen so that together with considering the bead diameter, a chromatin volume fraction of 6% is obtained. This volume fraction is roughly half the lowest chromatin volume concentration measured for loosely packed interphase chromatin in previous work (∼12%) [90], reflecting the unusually strongly chromatin-depleted euchromatin pockets seen in sphere-stage zebrafish embryo nuclei [53]. The recruited-Pol II and RBP particles are assigned an effective diameter of 0.3 *σ* (18 nm), reflecting that individual protein complexes are substantially smaller than a 10 kb chromatin segment, whereas an assembled RNP is given the full chromatin diameter *σ* to represent the larger nascent-transcript ribonucleoprotein. The numbers of Ser5P and RBP particles (370 and 550) set the bulk concentrations of recruitable Pol II and RNA-binding protein at values that produce clusters of experimentally observed size within the box simulation volume. The LAMMPS timestep Δ*t* = 0.005 and the Langevin thermostat at reduced temperature 1 with damping 0.5 were chosen to keep the tabulated production potentials numerically stable while giving overdamped, diffusive particle motion appropriate to the crowded nucleoplasm.

The unit time step of 0.6 s per Python step is referenced against the fastest reaction in the overall reaction scheme, *k*_act_. The highest rate in the parameter scans is *k*_act_ = 10 min*^−^*^1^ = 1*/*(6 s). The mean waiting time of the fastest reaction is therefore 6 s, which the Python time step of 0.6 s samples ten-fold. This ensures a reliable numerical approximation of the reaction dynamics. In each Python step, activation occurs with probability *k*_act_ · 0.6 s.

The soft-phase duration (9 Python steps) and the induction delay (150 Python steps) allow the randomly seeded configuration to relax and the Pol II clusters to reach a steady size before gene induction is attempted, so that activation is assessed against an equilibrated cluster population. This mirrors our image analysis approach, where only nuclei with features representative of interphase cell cycle stages were considered. The S5P counting radius (*r*_count_ = 3 *σ*, 180 nm) defines the promoter neighborhood over which recruited Pol II is counted toward the activation threshold; its diameter of 360 nm lies at the lower end of the few-hundred-nanometer diameters reported for prominent Pol II clusters [93, 62].

#### Simulation readouts

Three readouts were recorded at every Python step. The first readout is the number of S5P particles within the counting radius *r*_count_ of the promoter position, S5P_raw_. This count uses the same reference bead and radius as the activation rule. The second readout is the transcriptional state of the gene. The third readout is the distance between the super-enhancer and the promoter. The super-enhancer position was taken as the center of mass of its 50 beads. The promoter position was taken as the position of the affinity-region bead adjacent to the first gene-body bead. Each trajectory was then summarized by three numbers. S5P_raw_ was averaged over the Python steps after induction (steps 150 to 2000). The Ser2P readout was computed as the fraction of these Python steps in which the gene was in the active state. The super-enhancer–promoter distance was summarized by its 5-percentile over the Python steps after induction. This percentile reports the closest approaches of the promoter to the center of the super-enhancer. Evaluating all three readouts after induction excludes the initial 90 s, during which the configuration relaxes and Pol II clusters form.

#### Conversion of simulated particle counts to Pol II Ser5P levels

The S5P particles in the simulation represent recruited Pol II that has not yet engaged in elongation. Elongating Pol II on an active gene carries both the Ser5P and the Ser2P mark and contributes to the measured Ser5P signal. The active gene body repels S5P particles, so the particle count does not capture these elongating polymerases. We therefore computed the simulated Ser5P level as

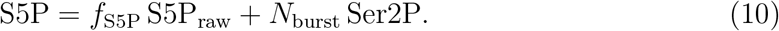

The first term converts the particle count into a Pol II count using the fraction *f*_S5P_ = 0.1 estimated above. The second term adds the elongating polymerases. *N*_burst_ is the number of Pol II complexes engaged on the gene during one transcriptional burst, which we equate with the number of transcripts produced per burst. Because Ser2P is the fraction of time the gene is active, the second term is the time-averaged number of elongating polymerases. We set *N*_burst_ = 20. Single-molecule, reporter, and allele-resolved scRNA-seq measurements in mammalian cells show that burst sizes vary widely between genes, with highly expressed genes producing tens of transcripts per burst [105, 122, 67].

#### Averaging over simulation repeats

In the experiments, readouts for a given gene are averaged over a few hundred nuclei. To obtain comparable simulation readouts, we averaged the per-trajectory readouts over groups of 10 trajectories from the same parameter combination. For each of the 330 parameter combinations, a total of 100 simulation runs were requested on the workstation used for simulations. The first 60 completed runs were obtained from the workstation and averaged in six groups of ten consecutive runs. Ten runs that terminated before completing all 2000 Python steps were excluded from the analysis and replaced by the next completed run of the same parameter combination. This procedure yields 6 averaged data points per combination and thus 1980 data points in total. The averaging reduces the stochastic scatter between individual trajectories. It also removes the discretization of single-trajectory readouts into bands, which arises because particle counts and active-state fractions take only discrete values.

#### Interpolated parameter maps

Parameter maps were computed on a regular grid of 200 × 200 points spanning Ser5P ∈ [0, 20] and Ser2P ∈ [0, 0.20]. Ser5P and Ser2P were standardized to zero mean and unit variance across all averaged data points. The standardization ensures that both readouts contribute equally to distances in the Ser5P–Ser2P plane. For each grid point, the *K* = 50 nearest averaged data points in standardized coordinates were identified with the NearestNeighbors implementation of scikit-learn [95]. The value *ŷ* of a variable at the grid point was computed as a weighted average over these neighbors,

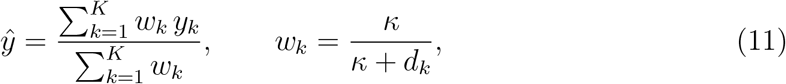

where *y_k_* is the value of the *k*-th neighbor, *d_k_* is its standardized distance to the grid point, and *κ* = 0.25. Maps were computed for the 5-percentile super-enhancer–promoter distance, the affinity-region length, the activation threshold, and the activation rate.

#### Comparison of simulations with microscopy data

Measured Ser5P and Ser2P levels are in arbitrary units and cannot be compared directly with simulated values. Each experimentally obtained readout was therefore transformed to match the mean and standard deviation of the corresponding simulated readout,

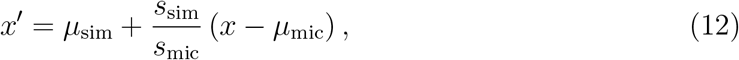

where *µ* and *s* are the mean and standard deviation over all data points of the respective data set. Each of the 40 microscopy data points represents one gene at one developmental stage. For each microscopy data point, a predicted 5-percentile distance was computed as the weighted average over the *K* = 50 nearest simulated data points, using the same weights as for the parameter maps. For this prediction, distances in the Ser5P–Ser2P plane were computed in the transformed but not standardized coordinates. Predicted and measured distances were compared by the Pearson correlation coefficient *r* with a two-sided *P* value. For display, the measured distances were transformed in the same way as the Ser5P and Ser2P levels. This affine transformation does not affect the correlation coefficient.

#### Mutual information between readouts and design parameters

To quantify how strongly each design parameter is coupled to the Ser5P and Ser2P readouts, we estimated the mutual information (MI) between the readouts and each parameter. Discretizing the readouts into histogram bins would impose a fixed resolution and could merge structure in densely populated regions of the gene map. We therefore used a bin-free nearest-neighbor estimator for the MI between a continuous and a discrete variable [64, 110]. scikit-learn implements this estimator for single variables in the function mutual_info_classif [95], and we applied the same construction to the two-dimensional readout. Ser5P and Ser2P were transformed into z-scores, and distances were computed as Euclidean distances in this plane. Each sampled value of a design parameter was treated as one category. For each data point *i*, we determined the distance *d_i_* to its *k*-th nearest neighbor among the *N_y__i_* data points with the same parameter value. We then counted the number *m_i_* of data points of any parameter value within *d_i_*. The MI follows as

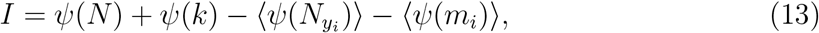

where *ψ* is the digamma function, *N* is the number of data points, and ⟨·⟩ denotes the average over all data points. The number of neighbors *k* sets the resolution of the estimate. We used the conventional value *k* = 3. Because neighborhoods are small where data points are dense, the resolution adapts to the local density of the gene map. Tied readout values were separated by a negligible random jitter of relative magnitude 10*^−^*^10^.

The uncertainty about a parameter is quantified by the entropy *H* of its values over all data points. *H* measures how difficult it is to guess the parameter value of a randomly chosen data point. The MI measures by how much this uncertainty decreases once the readouts are known. MI estimates from finite samples are biased upward. To obtain the chance level, we used a stratified permutation test that respects the factorial design of the parameter scan. Within each combination of the two other design parameters, the values of the tested parameter were permuted among the simulated conditions. All groups of runs that belong to one condition kept a common value. The chance level *I*_0_ is the mean MI over 1000 such permutations. We report the share of the uncertainty that is removed by knowing the readouts,

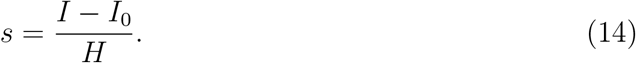

A share of 0 indicates no information beyond chance. A share of 1 indicates that the readouts determine the parameter completely. As a more tangible equivalent, we report the effective number of equally likely parameter values that remain once the readouts are known,

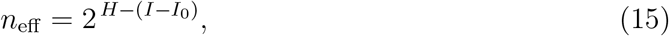

with entropies and MI in bits. Because all parameter values were sampled about equally often, *n*_eff_ approximately equals the number of sampled values when the readouts carry no information, and *n*_eff_ = 1 when they determine the parameter completely. The *P* value is the fraction of permutations with an MI at least as large as the observed one, *P* = (1 + *n_≥_*)*/*(1 + 1000). The same analysis was carried out for Ser5P and Ser2P alone.

### Genome-wide analysis of sequence-based data

#### Data sources and data preparation

Gene annotations for the zebrafish genome build in version danrer11/GRCz11 were obtained from the NCBI database [89, 113, 131]. Published mRNA levels [132] obtained through RNA-Seq for different stages, including dome stage (≈ 4.33 hpf), were used to quantify gene expression. To select genes that are not maternally loaded, we limited the analysis to genes with no mRNA detected at the zygote stage.

ChIP-Seq coverage profiles of Pol II Ser5P (4.3 hpf, 4H8/ab5408 track) [143], H3K27ac (4.3 hpf) [12], H3K4me3 (4.3 hpf) [12], Nanog (4.3 hpf, dome stage) [137, 81], Sox19b (4 hpf) [81], Pou5f3 (4 hpf) [81], as well as coverage for ATAC-Seq (4.33 hpf) [77] and BS-Seq (4 hpf) [99] were generated from bigwig coverage files using pyBigWig. Data aligned to older genome builds were lifted to danrer11/GRCz11 using the liftover tool from CrossMap [144].

GC percentage was obtained for danrer11/GRCz11 through a UCSC genome browser track at 5bp resolution prepared by Hiram Clawson. https://genome.ucsc.edu/cgi-bin/hgTrackUi?hgsid=2321822962_7wbA5WqrftOadyG1S085EHz1chWm&db=danRer11&c=chr8&g=gc5BaseBw We also investigated CpG islands [37] for danrer11/GRCz11 available as a table produced by G. Miklem and L. Hillier, available via the UCSC genome browser. https://genome.ucsc.edu/cgi-bin/hgTables?db=danRer11&hgta_group=regulation&hgta_track=cpgIslandExtUnmasked&hgta_table=cpgIslandExtUnmasked&hgta_doSchema=describe+table+schema

For one-dimensional sequencing data, the mean coverage in an interval of gene length ± 1 kbp was obtained from bigwig files using pyBigWig. We added the extension to include coverage beyond the gene body, for instance around the promoter region. We found that results remained qualitatively the same if no extension was added or a fixed interval (for instance 50 kbp) around the gene middle was used.

Hi-C data (4 hpf) [134] at 5 kbp resolution was used to calculate interaction frequencies between genes and surrounding Pol II Ser5P peaks. The mean, observed and KR-normalized interaction frequencies within a 15 kbp window centered on gene and Pol II Ser5P peaks were summed for all Pol II Ser5P peaks found within ±5 Mbp around each gene. We found that using different window sizes for averaging or using super-enhancer positions detected with ROSE [133, 73] instead of Pol II Ser5P peaks did not change the qualitative appearance of the averaged heatmaps (Fig. S8A,L).

#### Gene map construction and visualization

Genome-wide analysis used 8,897 genes for which data was available for the intervals specified previously. Heatmaps showed the correlations between three genome-wide variables: The y-axis corresponded to the RNA-signal (TPM), the x-axis corresponded to the mean Pol II Ser5P coverage and the z-axis (color-coded) showed other sequence-based signals. This color coded signal was locally averaged to visualize genome-wide trends and correlations. To this end, a uniform 2D grid with 50×50 points was generated to cover the standardized RNA versus Pol II Ser5P space. The color value at each grid point was predicted with a k-nearest neighbor model trained on the 8,897 data points. The model used the 75 data points closest to each grid point for a distance weighted prediction. A continuous coloring for the heatmap was achieved by applying Gouraud shading to the pixelated 50×50 heatmap. This way, all 8,897 genes contribute to a continuous, locally averaged heatmap. To ensure that the resulting visual trends did not contain artifacts introduced by averaging, we compared heatmaps to scatter plots (Fig. S10) that did not employ local averaging. Both plots produced the same trends, confirming that the procedure to generate continuous heatmaps reflected robust trends in the underlying data.

#### Prediction of gene–cluster distance from sequence-based features

To test whether the chromatin and methylation features linked to the three regulatory contributions (BS-seq, H3K27ac, and H3K4me3) relate to microscopically measured gene–cluster distance, we fit an ordinary least-squares model of the 5-percentile gene–cluster distance as a linear function of the three signals, across the eight genes with microscopy and sequencing data at dome-stage (Fig. S11B). Because the gene–cluster distance itself carries an asymmetric bootstrap confidence interval, we assessed the fit with a bootstrap that resamples each gene’s distance 5000 times from a two-piece (split) normal distribution matched to its asymmetric confidence interval. We report the median 95% percentile interval of the resulting *R*^2^. Significance was assessed by an analogous permutation procedure in which the resampled distances were additionally shuffled across genes before refitting, giving a null distribution of *R*^2^ under no true relationship; the reported p-value is the proportion of permuted *R*^2^ values reaching or exceeding the observed *R*^2^.

### Three-state model for gene activation and Kinetic Model Matching

#### Three-state kinetic model

To delineate how epigenetic features contribute to gene activation with or without pronounced cluster association, we asked whether the heatmap patterns obtained from microscopy data, simulations and genome-wide sequence-based data could be explained with a Three-state model. The three-state model together with the pattern-matching procedure built on it is referred to as Kinetic Model Matching throughout this manuscript. The motivation for this choice was that a minimal kinetic description should contain: 1) an inactive state (I) with no or minimal transcription 2) an active state (T) with high transcription 3) a cluster-associated state (A), representing frequent association between a subset of genes and Pol II clusters experimentally and in simulations. For an agnostic perspective, we allowed rates *k_XY_* to drive all possible transitions between the states *X, Y*:

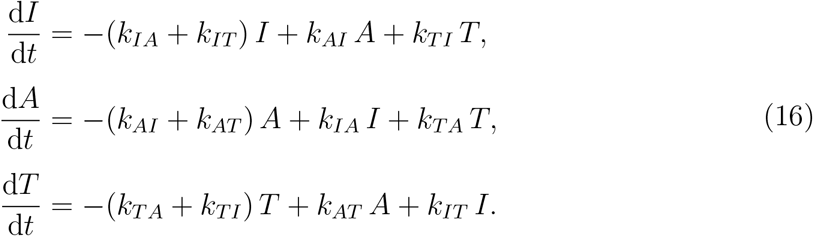

The steady state condition can be expressed as:

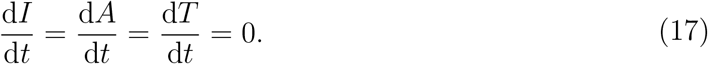

To normalize the probabilities we additionally enforce:

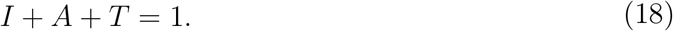

The solution to the three equations is given by:

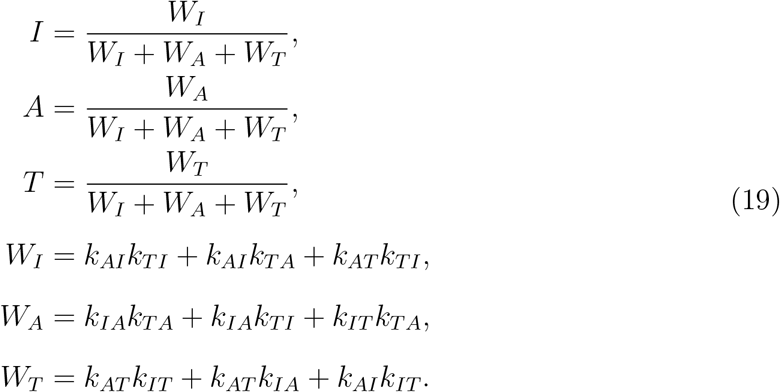

Detailed balance is not imposed in the three-state model because the system is active and may be out of thermodynamic equilibrium.

#### Generating gene-maps from solutions of the model

We sampled 100,000 steady states by randomly drawing rates between 0 and 1 for each *k_XY_*. These 100,000 states were used to populate a plot of transcriptional activity (steady state percentage in state T) versus cluster association (steady state percentage in state A) (Fig. S9). A continuous heatmap showing the correlation with a third, color-coded variable was generated as outlined for genome wide data: A k-nearest neighbor regression was fitted to the 100,000 data points, and used to predict the color values for a 50×50 grid in the A versus T plot. The 75 closest data points to each grid point were used for a distance weighted average. The color values in the A versus T heatmaps represented single rates or linear combinations of rates, to reveal which rates were relevant in which region of the A versus T plot.

#### Example solutions of the model

To showcase representative gene designs from different regions of the gene map, we calculated the average rate constants in three characteristic regions, defined by the steady-state transcriptional activity 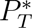 and cluster association 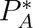. The regions were: non-visiting 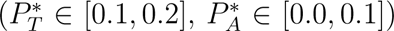, hyperactive visitor 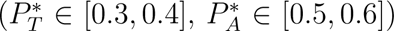, and inactive visitor 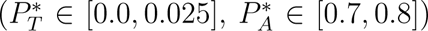. For each region, we averaged the six rate constants over all solutions among the 100,000 previously generated parameter sets whose steady state fell inside the region. We then computed the steady-state solution for each set of mean rates and placed it at its resulting position in the gene map. To illustrate the relative strengths of the three rate combinations discussed in the main text (*k_AT_*, *k_IA_* + *k_TA_* − *k_AT_*, and *k_IT_* + *k_AT_*+ *k_TA_*), we normalized each combination to the range [0, 1] using its minimum and maximum over all 100,000 solutions and plotted the normalized rates in a bar chart.

#### Kinetic Model Matching: comparison to sequencing-based data

Correlations between heatmaps obtained from genome-wide data and from the three-state model were quantified with Pearson correlations between the values of the grid points converted to a 1D vector. Grid points were rescaled to the interval [0, 1], and compared only within the overlap of the convex hulls around the underlying data points. We compared the genome-wide patterns with those generated from 84 handcrafted parameter combinations in the three-state model. Additionally, we performed regression analyses to identify the optimal linear combinations of rates that best describe the genome-wide data. The rates described in the main text consistently emerged as simple yet effective descriptors of the patterns observed in the sequencing based heatmaps (Fig. S8M). The full workflow, a list of all assessed handcrafted parameter combinations, the linear fits, a table with Pearson correlations, and additional tables with structural-similarity and cosine-similarity metrics are archived on Zenodo (see Data availability).

## Data availability

The microscopy data underlying the analysis over developmental stages are available at the following Zenodo repositories:

- Microscopy data for the gene *drll.2*: https://doi.org/10.5281/zenodo.5266592
- Microscopy data for the gene *iscub*: https://doi.org/10.5281/zenodo.5266736
- Microscopy data for the gene *vamp2*: https://doi.org/10.5281/zenodo.5266903
- Microscopy data for the gene *gadd45ga*: https://doi.org/10.5281/zenodo.5268538
- Microscopy data for the gene *foxd5*: https://doi.org/10.5281/zenodo.5266995
- Microscopy data for the gene *klf2b*: https://doi.org/10.5281/zenodo.5268833
- Microscopy data for the gene *ripply1*: https://doi.org/10.5281/zenodo.5268779
- Microscopy data for the gene *zgc:64022*: https://doi.org/10.5281/zenodo.5268683

Intermediate image analysis data and scripts for the image analysis of inhibitor treatment effects on gene–cluster visits (Fig. 2D,E) are provided publicly: https://doi.org/10.5281/zenodo.22014639

The raw data exceed 600 GB total file size and are available upon request.

The image analysis and code underlying this study is openly developed at https://github.com/lhilbert/VisitorGene_PseudoTime; the version used to produce the results shown in Fig. 1 and Fig. 2A–C is archived as a citable snapshot at https://doi.org/10.5281/zenodo.14870263.

The enhancer shoe box simulation code underlying this study is openly developed at https://github.com/lhilbert/EnhancerShoeBox; the version used to produce the results shown in Fig. 3 is archived as a citable snapshot at https://doi.org/10.5281/zenodo.24405744.

A rendered video of a gene–cluster interaction in a shoe box simulation and the underlying still frames of the video are available under https://doi.org/10.5281/zenodo.24404936.

The simulation results of the full parameter sweep and the aggregated readouts underlying Fig. 3 are available at https://doi.org/10.5281/zenodo.24406013.

The code for the bioinformatics analysis of protein levels across development, genome-wide sequencing-based data and the three-state model, documented as a Jupyter notebook, is openly developed at https://github.com/aaron-gad/GenomeAnalysis_KineticModel; the version used to produce the results shown in Fig. 4 is archived as a citable snapshot at https://doi.org/10.5281/zenodo.22831426.

The analysis code comparing gene–cluster distances in zebrafish embryos and zygotic RNA production is archived as a citable snapshot at https://doi.org/10.5281/zenodo.24583977.

All sequencing data analyzed in this study were previously published and are available from the sources cited in the Methods: Pol II Ser5P ChIP-seq [143], H3K27ac and H3K4me3 ChIP-seq [12]; Nanog [137, 81], Sox19b and Pou5f3 ChIP-seq [81]; ATAC-seq [77]; BS-seq [99]; RNA-seq [132]; Hi-C [134]. The protein mass spectrometry data used to compare changes in protein abundance were published in the SI of ref. [28].

Parts of the microscopy data set pertaining to the Sphere stage of development have been analyzed in our previous work [45, 52]. The additional stages Oblong, Dome, 30% epiboly, and 50% epiboly were analyzed only in this study. The pseudo-time analysis approach has also been partially developed in these previous works [45, 52], with additional quality control, analysis refinement steps, and application to the full data set implemented only in this work. To keep this work self-contained, all experimental and analysis procedures are described in full in this study, even though they have been described in parts previously [45, 52]. A previous version of the simulation framework was used to prepare illustrative snapshots in a previous work [52]. A full analysis and investigation of a revised version of the shoe box simulation model was carried out only in this work. The sketches of embryonic development were previously published [62].

## Author contributions

**Conceptualization:** I.W., A.G., R.P., A.P., L.H., V.Z. **Methodology:** I.W., A.G., R.P., T.K., L.H. **Software:** A.G., R.P., E.A.O.-Z., T.K., L.H. **Formal analysis:** I.W., A.G., E.A.O.-Z., T.K., L.H. **Investigation:** I.W., A.G., R.P., E.A.O.-Z., T.K., A.P., S.E.-K., E.K., L.H. **Data curation:** I.W., A.G., T.K., A.P., S.E.-K., E.K., L.H. **Visualization:** I.W., A.G., R.P., E.A.O.-Z., T.K., L.H. **Writing – original draft:** I.W., A.G., L.H. **Writing – review & editing:** I.W., A.G., R.P., E.A.O.-Z., T.K., V.Z., L.H. **Supervision:** V.Z., L.H. **Funding acquisition:** E.A.O.-Z., V.Z., L.H.

## Use of artificial intelligence

Artificial intelligence tools were used for literature search, for refining grammar and expression, reasoning, and drafting and editing of manuscript text, for the refinement of display figures, as well as in drafting, editing, and checking Python and MATLAB program code. The specific tools included Perplexity, Claude, Claude Science, Gemini, CoPilot, GitHub Copilot, MatLab Copilot. All text, figures and program code were reviewed and edited in final form by the human authors, who take full responsibility.

## Acknowledgements

This work was funded by the Helmholtz Association through the program Natural, Artificial, and Cognitive Information Processing (NACIP). IW, TK, VZ, and LH were funded by the Deutsche Forschungsgemeinschaft (DFG, German Research Foundation), project number 419138152, within Priority Programme 2191 (SPP 2191). LH acknowledges support from the Center for Synthetic Genomics, funded by the Carl Zeiss Foundation. EAOZ was supported by the Young Investigator Group Preparation Program of the Karlsruhe Institute of Technology, funded by the Excellence Strategy of the German federal and state governments. We thank Thomas Quail for discussions and Xenia Tschurikow for the illustrations of zebrafish embryo developmental stages. We thank the group of Moritz Kreysing for access to the compute resources used for the simulations. We thank David Zwicker and Stefan Schoenfelder for their comments on the manuscript prior to submission.

## Supplementary Materials

**Fig. S1:**
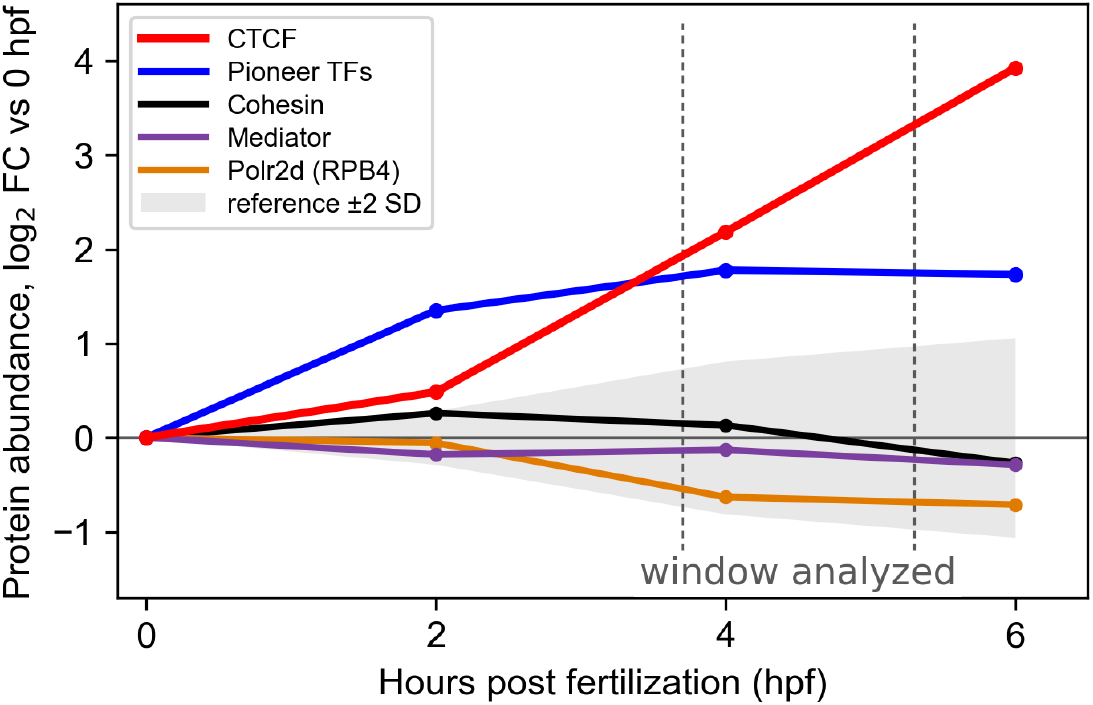
CTCF accumulates through the studied window of zebrafish development while pioneer factors and condensate-forming proteins remain at stable levels. Protein abundance (log_2_ fold change relative to 0 hpf) at 0, 2, 4, and 6 hpf, replotted from Table S1 of [28] (TMT proteomics, n = 4 embryo pools per stage); values are the authors’ own per-protein fold changes. Lines are group means of the proteins quantified at every stage: CTCF; pioneer transcription factors (Nanog, Pou5f3, Sox19b); Cohesin (ring subunits Rad21a and Stag1b, release factor Waplb); Mediator (Med8, Med10, Med11, Med21, Med29); and Polr2d (RPB4), the only RNA polymerase II subunit present in the published data set. Gray, empirical no-change band: ±2 standard deviation of the group means of eight housekeeping complexes (CCT chaperonin, 20S and 19S proteasome, cytoplasmic ribosome, eIF3, mitochondrial ATP synthase, V-ATPase, COPI/COPII coats; 113 proteins). Dashed lines mark the 3.7–5.3 hpf window analyzed in our experiments, given by standard staging. Abundances are total cellular pools, not chromatin-bound fractions. The increase in CTCF abundance qualitatively matches the increase seen in Fig. 3C of ref. [33]. Code for plotting data available on GitHub and on Zenodo (see Data availability).

**Fig. S2:**
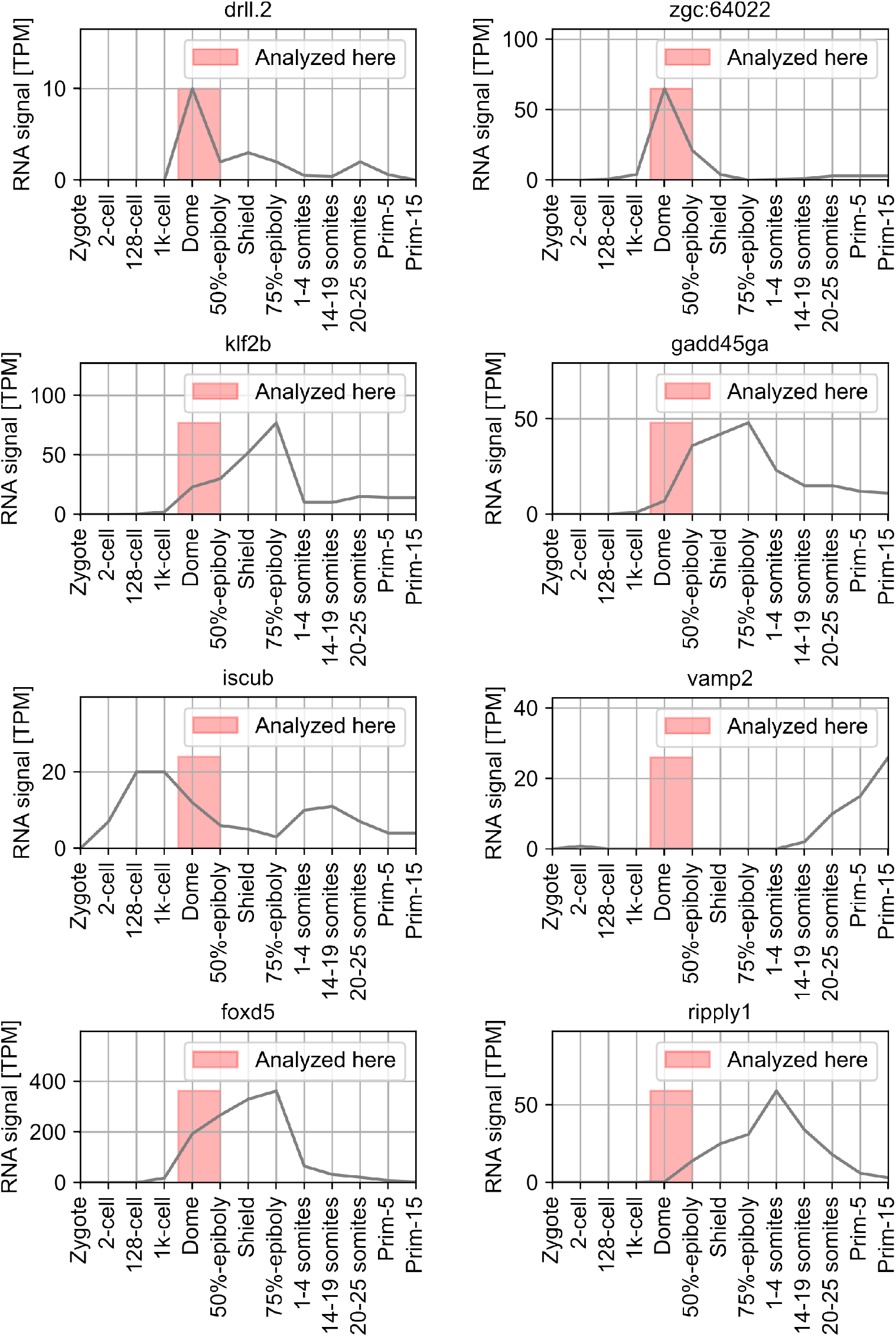
Expression profile for all genes analyzed with oligopaint. Expression profiles of genes analyzed in this study. The data underlying these plots was generated in [132].

**Fig. S3:**
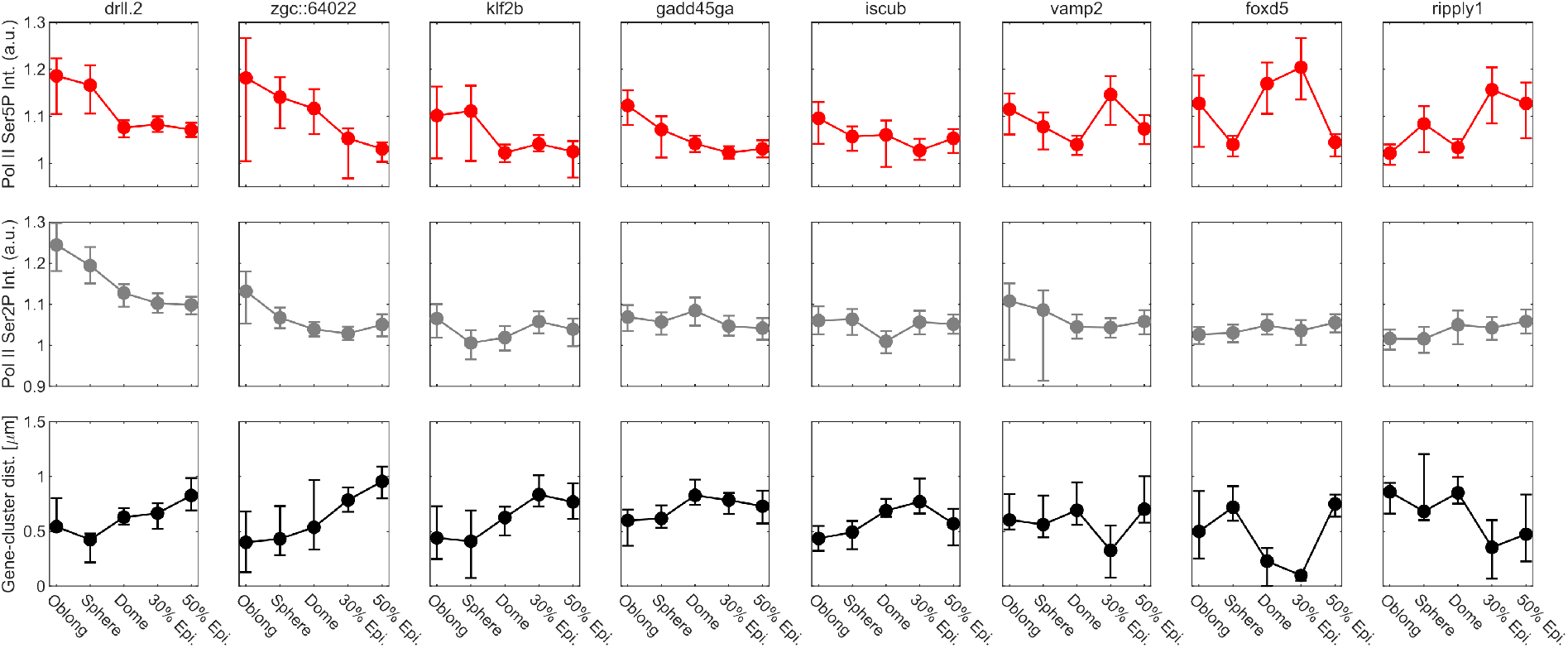
Developmental changes in RNA polymerase II phosphorylation levels and proximity to Pol II clusters for all 8 labeled genes. Pol II Ser5P and Ser2P intensity levels are quantified as mean intensity within the 3D segmentation mask of the labeled gene normalized against the whole-nucleus intensity mean. Gene–cluster distance is the 5-percentile of the observed gene–cluster distances. For number of detected nuclei and labeled gene per gene and stage, see Tab. 2. Data points are median values with 95% confidence intervals.

**Fig. S4:**
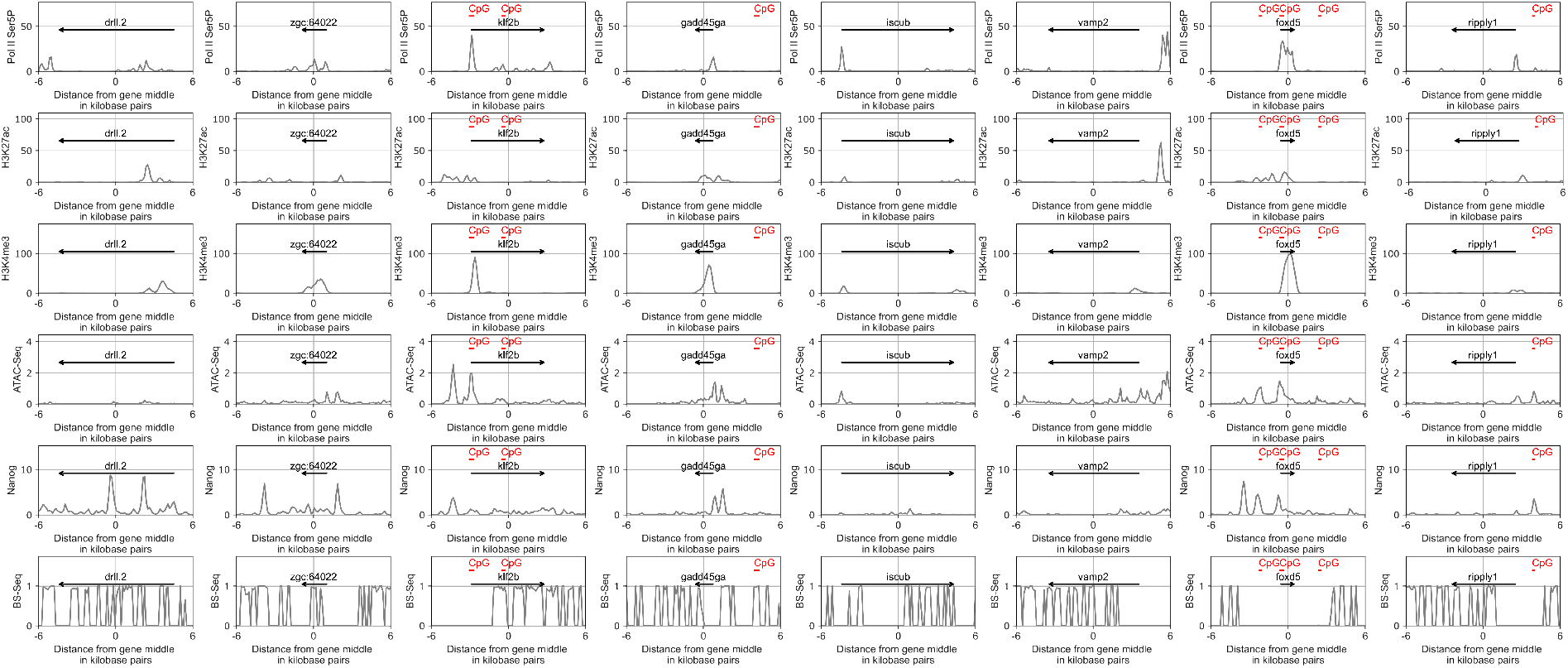
Sequencing based signals for all genes analyzed with oligopaint. Data was downloaded from the sources given in the Methods. Plots show 12 kilobase pair intervals centered around the gene middle. Black arrows indicate orientation and total annotated length of gene. CpG islands are marked as red bars.

**Fig. S5:**
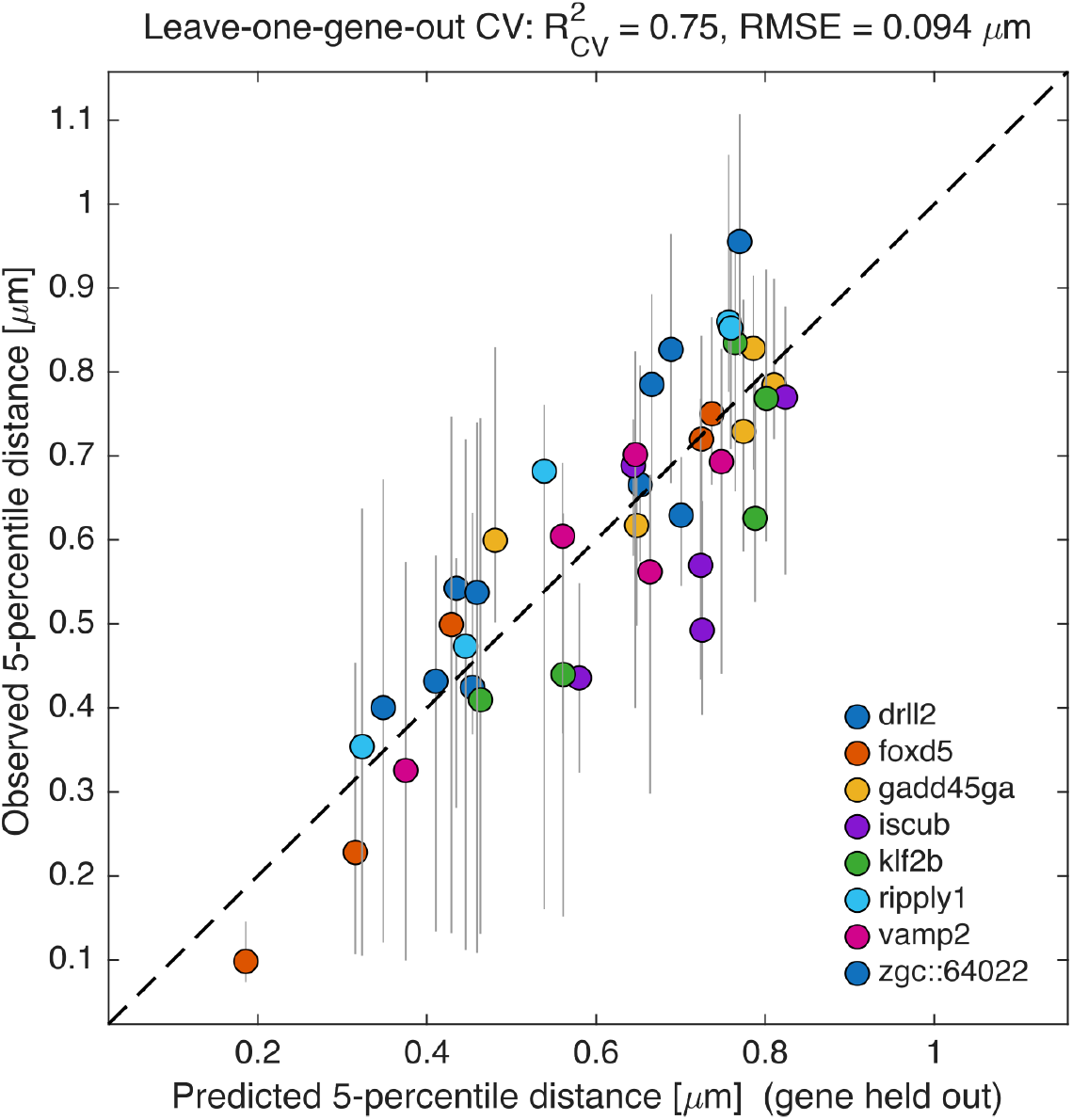
Cross-validation of the linear relation between RNA polymerase II state and gene–cluster distance. Observed against predicted 5-percentile gene–cluster distance *d*, where each gene was withheld from the fit and predicted from the model fitted to the remaining seven genes. Error bars are bootstrap 95% percentile intervals of the measured distance (500 resamples of detected loci within each condition) and are asymmetric, as expected for an extreme quantile; the dashed line is unity. Leave-one-gene-out cross-validation gave 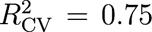 (RMSE 0.094 µm), MAE = 0.078 µm, with coefficients across the 8 folds ranging −3.63 to −3.32 µm (*c_S_*_5_*_P_*) and +1.00 to +1.35 µm (*c_S_*_2_*_P_*).

**Tab. S1:**
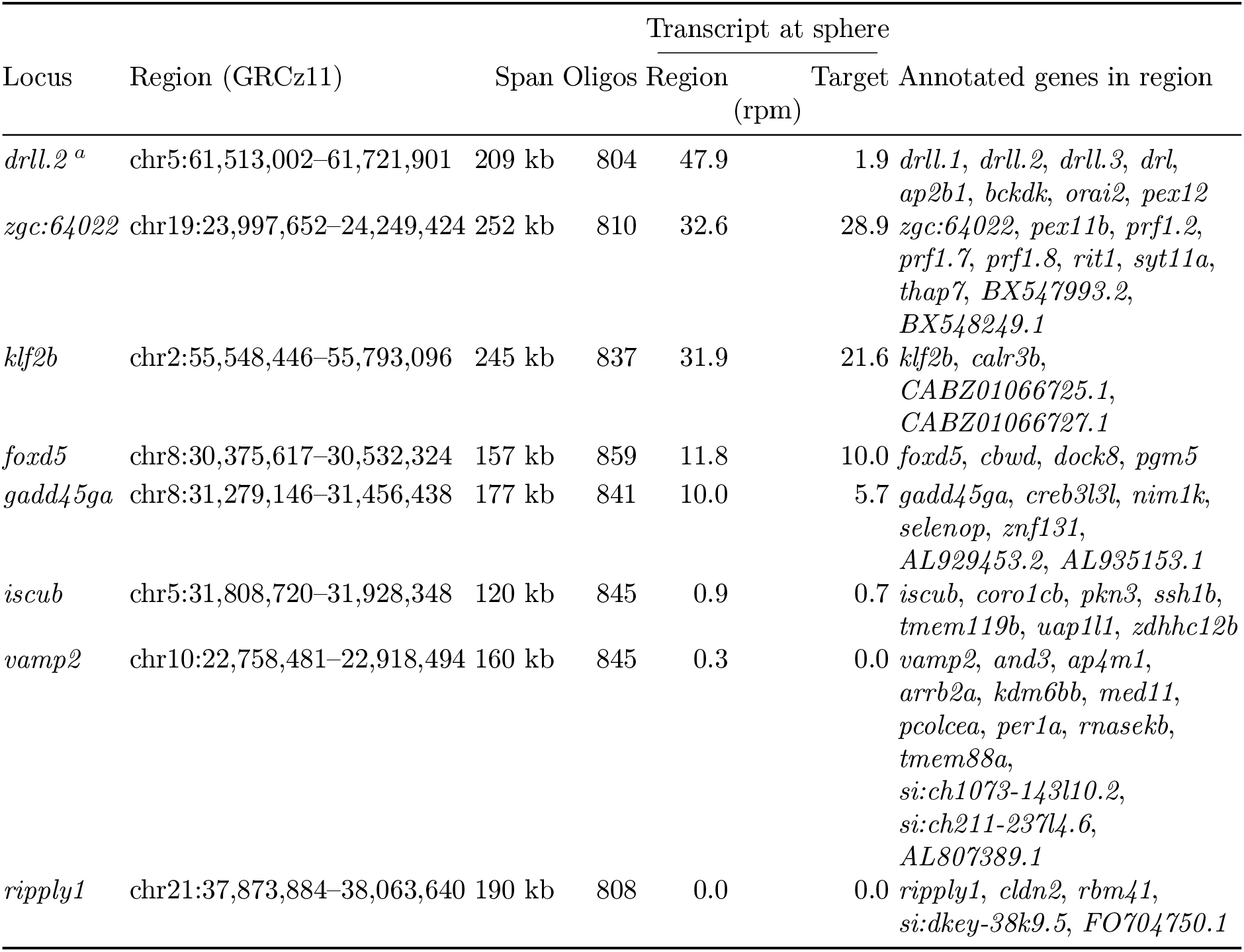
Genomic regions covered by the oligopaint DNA-FISH probe sets, and their zygotic transcript levels. Each probe set tiles 120–252 kb centered on its target locus. Regions were reconstructed on GRCz11 as the annotated target position ± half the measured oligo span; all annotated 3’ counting windows from the original publication [9] falling inside these regions were pooled. Transcript levels are metabolically labeled (zygotic) reads per million at sphere stage (4 hpf, mean of two biological replicates), given for the pooled region and, separately, for the named target gene only. Region values are those used throughout Fig. S6 and the correlation analysis. Rows are ordered by region transcript level; genes within a region are listed target first, then alphabetically. *^a^ drll.1*, *drll.2* and *drll.3* form a tandem array of draculin-like paralogs within 37 kb, not resolvable by DNA FISH and treated as a single locus throughout; *drll.2* appears in the reference annotation under its previous symbol *si:dkey-261j4.4* (ZFIN ZDB-GENE-060531-125).

|  |  |  |  | Transcript at sphere |  |  |
| Locus | Region (GRCz11) | Span | Oligos | Region | Target | Annotated genes in region |
|  |  |  |  | (rpm) |  |  |
|---|---|---|---|---|---|---|
| *drll.2* <sup>*a*</sup> | chr5:61,513,002–61,721,901 | 209 kb | 804 | 47.9 | 1.9 | *drll.1*, *drll.2*, *drll.3*, *drl*, *ap2b1*, *bckdk*, *orai2*, *pex12* |
| *zgc:64022* | chr19:23,997,652–24,249,424 | 252 kb | 810 | 32.6 | 28.9 | *zgc:64022*, *pex11b*, *prf1.2*, *prf1.7*, *prf1.8*, *rit1*, *syt11a*, *thap7*, *BX547993.2*, *BX548249.1* |
| *klf2b* | chr2:55,548,446–55,793,096 | 245 kb | 837 | 31.9 | 21.6 | *klf2b*, *calr3b*, *CABZ01066725.1*, *CABZ01066727.1* |
| *foxd5* | chr8:30,375,617–30,532,324 | 157 kb | 859 | 11.8 | 10.0 | *foxd5*, *cbwd*, *dock8*, *pgm5* |
| *gadd45ga* | chr8:31,279,146–31,456,438 | 177 kb | 841 | 10.0 | 5.7 | *gadd45ga*, *creb3l3l*, *nim1k*, *selenop*, *znf131*, *AL929453.2*, *AL935153.1* |
| *iscub* | chr5:31,808,720–31,928,348 | 120 kb | 845 | 0.9 | 0.7 | *iscub*, *coro1cb*, *pkn3*, *ssh1b*, *tmem119b*, *uap1l1*, *zdhhc12b* |
| *vamp2* | chr10:22,758,481–22,918,494 | 160 kb | 845 | 0.3 | 0.0 | *vamp2*, *and3*, *ap4m1*, *arrb2a*, *kdm6bb*, *med11*, *pcolcea*, *per1a*, *rnasekb*, *tmem88a*, *si:ch1073-143l10.2*, *si:ch211-237l4.6*, *AL807389.1* |
| *ripply1* | chr21:37,873,884–38,063,640 | 190 kb | 808 | 0.0 | 0.0 | *ripply1*, *cldn2*, *rbm41*, *si:dkey-38k9.5*, *FO704750.1* |

**Fig. S6:**
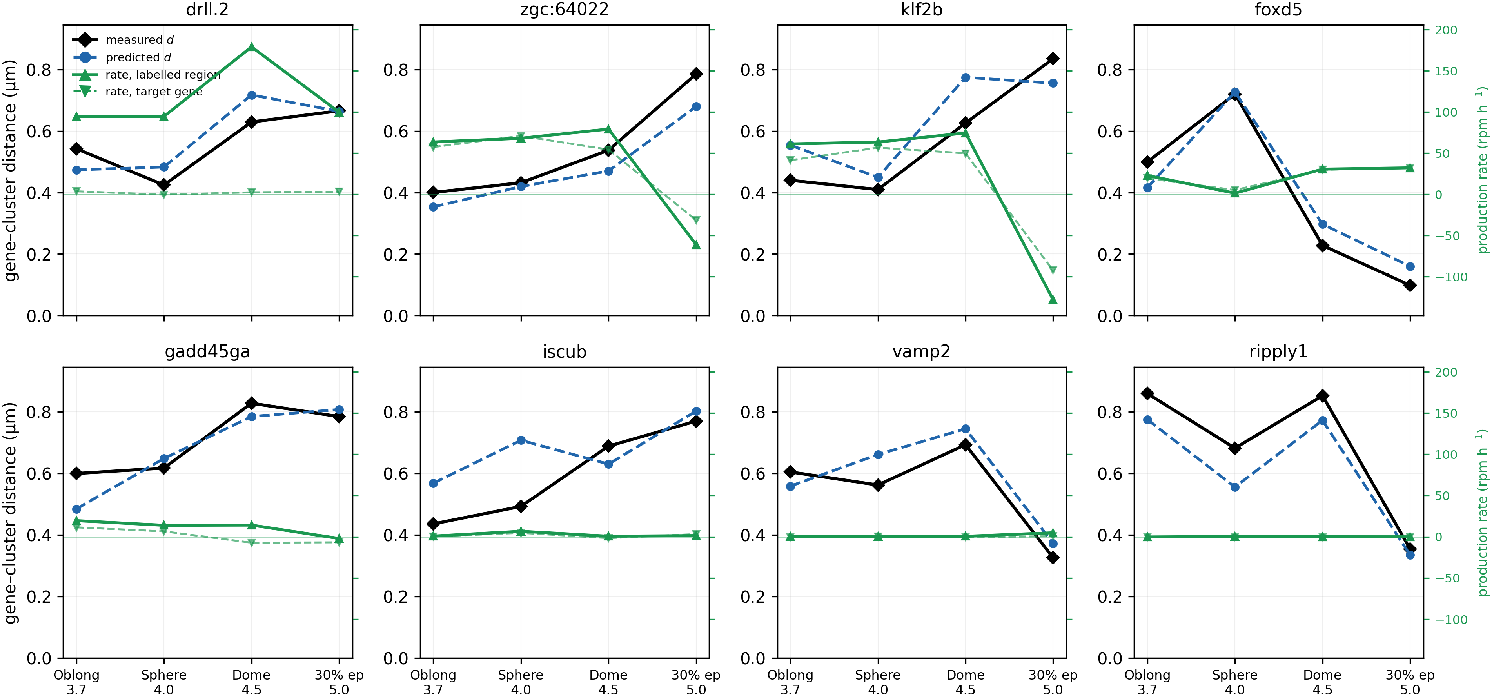
Zygotic transcript production at the imaged loci, compared with measured and predicted gene–cluster distance. One panel per imaged locus, ordered by transcriptional output. Left axis: 5-percentile gene–cluster distance, measured (solid black) and predicted from the plane fit *d* = 0.83 µm + 1.20 µm (*I*_S2P_ − 1) − 3.49 µm (*I*_S5P_ − 1) (dashed blue). Right axis: zygotic transcript production rate from 3’ mRNA SLAMseq [9], for the entire oligopaint DNA FISH-labeled region (solid green) and for the target gene alone (dashed green). Production rate is the forward difference in labeled transcript to the next stage divided by elapsed time, with stages placed at their evaluation times on the SLAMseq sampling grid, oblong 3.7 hpf, sphere 4.0 hpf, dome 4.5 hpf and 30% epiboly 5.0 hpf (see Methods). 50% epiboly is omitted throughout. The 50% epiboly evaluation time of 5.5 hpf is the final sample of the series, so no forward interval exists for that stage. Because 3’ mRNA sequencing measures accumulated rather than nascent transcript, the rate is a net quantity and turns negative where degradation outpaces synthesis, as for *zgc:64022* and *klf2b* after dome. Region and target traces diverge only where the labeled region contains paralogs or neighbors transcribed more strongly than the target. This is extreme for *drll.2*, whose 209 kb region contains the tandem duplicates *drll.1* and *drll.3*; these account for essentially all transcript detection at the locus and make it the most productive region in the panel, whereas *drll.2* alone contributes nearly no transcript count. Region quantification is therefore the appropriate comparison for a probe set that cannot resolve genes within its footprint. For *foxd5* and *zgc:64022* the two traces coincide, confirming the target dominates its region. The panels show the association tested in the text: loci that approach clusters produce transcript faster, most clearly for *foxd5*, whose distance falls to 0.10 µm at 30% epiboly as its production rises. *iscub*, *vamp2* and *ripply1* traverse a comparable range of distances with no detectable production, indicating that proximity is permissive rather than sufficient. Predicted and measured distances track closely throughout (Pearson *r* = 0.89 across all conditions, RMSE 0.086 µm), so Pol II phosphorylation state accounts for most, though not all, of the positional variation.

**Fig. S7:**
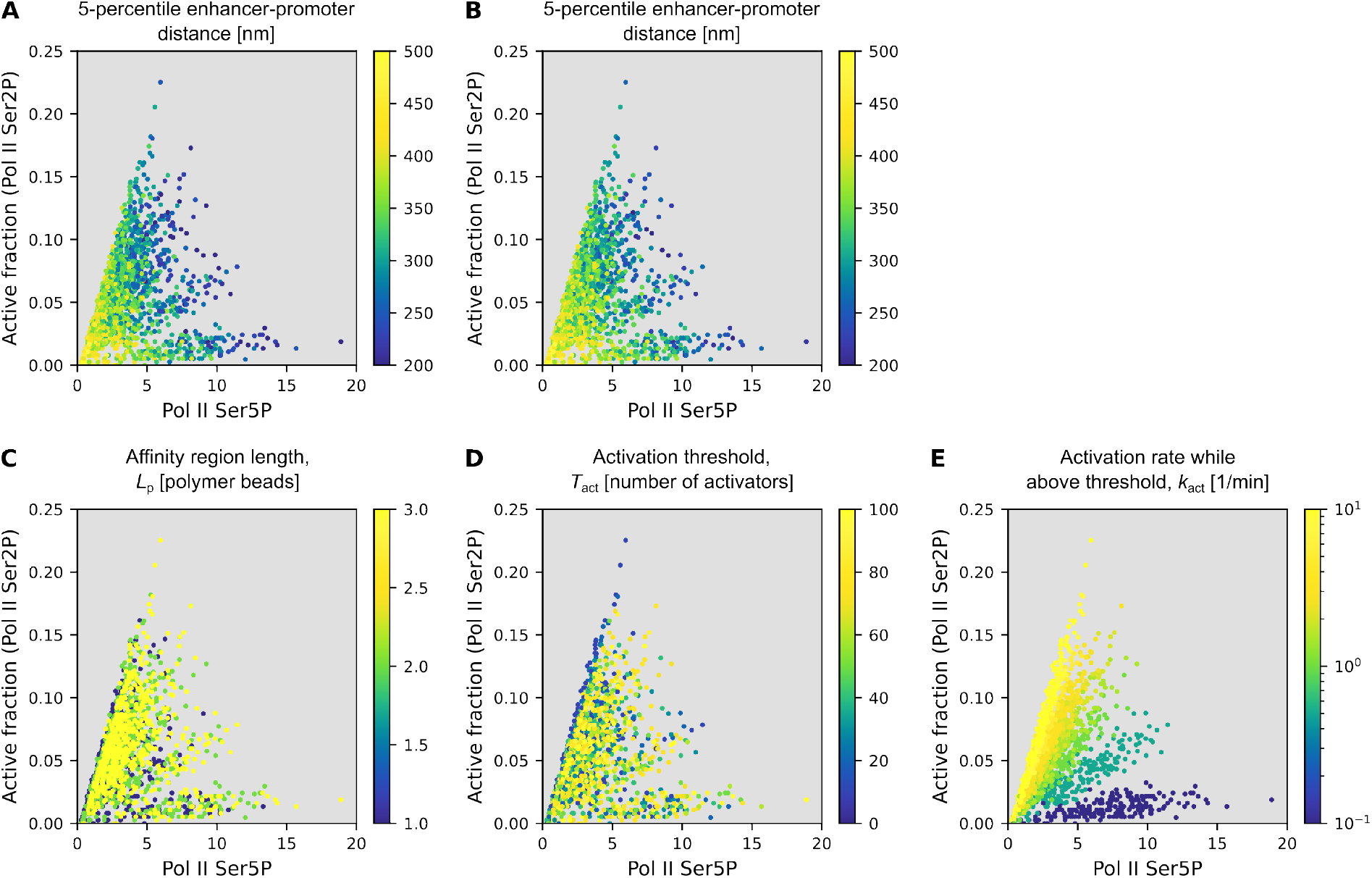
Scatter-plot version of the simulated gene map. Simulation outcomes plotted in the simulated gene map, with the mean Pol II Ser5P count at the promoter on the horizontal axis and the fraction of time spent in the transcriptionally active state, the simulated equivalent of the Pol II Ser2P level, on the vertical axis. Each point corresponds to one group of ten consecutive simulation runs of the factorial design-parameter scan (330 parameter combinations, 60 independent repeats each, averaged in six groups of ten; see Tab. 6). These panels show the group-level data behind the interpolated maps in Fig. 3F–I, confirming that the trends visible after interpolation are present in the simulation output and are not introduced by the interpolation. A) 5-percentile distance between the super-enhancer and the promoter, the quantity compared against the microscopy-based gene–cluster distance in the main text. B) 5-percentile distance between the super-enhancer and the gene body. The gene body is repelled from the cluster upon activation, so this distance reports the separation of the transcribed region rather than of the promoter-proximal affinity region. C–E) The same simulation runs colored by the three gene-design parameters that were varied in the scan: promoter-proximal affinity region length *L_p_* (C), activation threshold *T*_act_ (D), and activation rate *k*_act_ (E, logarithmic color scale). Longer promoter-proximal affinity regions appear correlated with higher Pol II Ser5P and higher active fraction, the activation threshold shows no systematic pattern away from its lowest values, and the activation rate appears anti-correlated with higher Pol II Ser5P.

**Tab. S2:** Mutual information between the simulated readouts and the design parameters. The mutual information *I* was estimated without binning by a nearest-neighbor estimator with *k* = 3 (Methods). *I*_0_ is the chance level, the mean over 1000 stratified permutations of the parameter values. *H* is the entropy of the parameter values. The share *s* = (*I* − *I*_0_)*/H* is the fraction of the uncertainty about the parameter that is removed by knowing the readouts. Values near or below 0 indicate no information beyond chance. *n*_eff_ is the effective number of equally likely parameter values that remain once the readouts are known. *P* values are one-sided and come from the same permutations. Bold *P* values are below 0.05. *N* = 1980 data points, each the mean of 10 simulation runs.

| Parameter (values) | Readout | *I* [bits] | *I*<sub>0</sub> [bits] | *H* [bits] | *s* [%] | *n*<sub>eff</sub> | *P* |
|---|---|---|---|---|---|---|---|
| *L*<sub>p</sub> (3) | Ser5P | 0.049 | −0.002 | 1.585 | 3.2 | 2.90 | **0.003** |
|  | Ser2P | 0.012 | 0.001 |  | 0.7 | 2.98 | 0.254 |
|  | Ser5P + Ser2P | 0.110 | 0.000 |  | 6.9 | 2.78 | < **0.001** |
| *T*<sub>act</sub> (11) | Ser5P | −0.028 | −0.003 | 3.459 | −0.7 | 11.19 | 0.880 |
|  | Ser2P | 0.005 | 0.000 |  | 0.1 | 10.96 | 0.406 |
|  | Ser5P + Ser2P | −0.006 | −0.013 |  | 0.2 | 10.94 | 0.371 |
| *k*<sub>act</sub> (10) | Ser5P | 0.382 | 0.014 | 3.322 | 11.1 | 7.75 | < **0.001** |
|  | Ser2P | 0.375 | 0.013 |  | 10.9 | 7.78 | < **0.001** |
|  | Ser5P + Ser2P | 1.923 | 0.092 |  | 55.1 | 2.81 | < **0.001** |

**Fig. S8:**
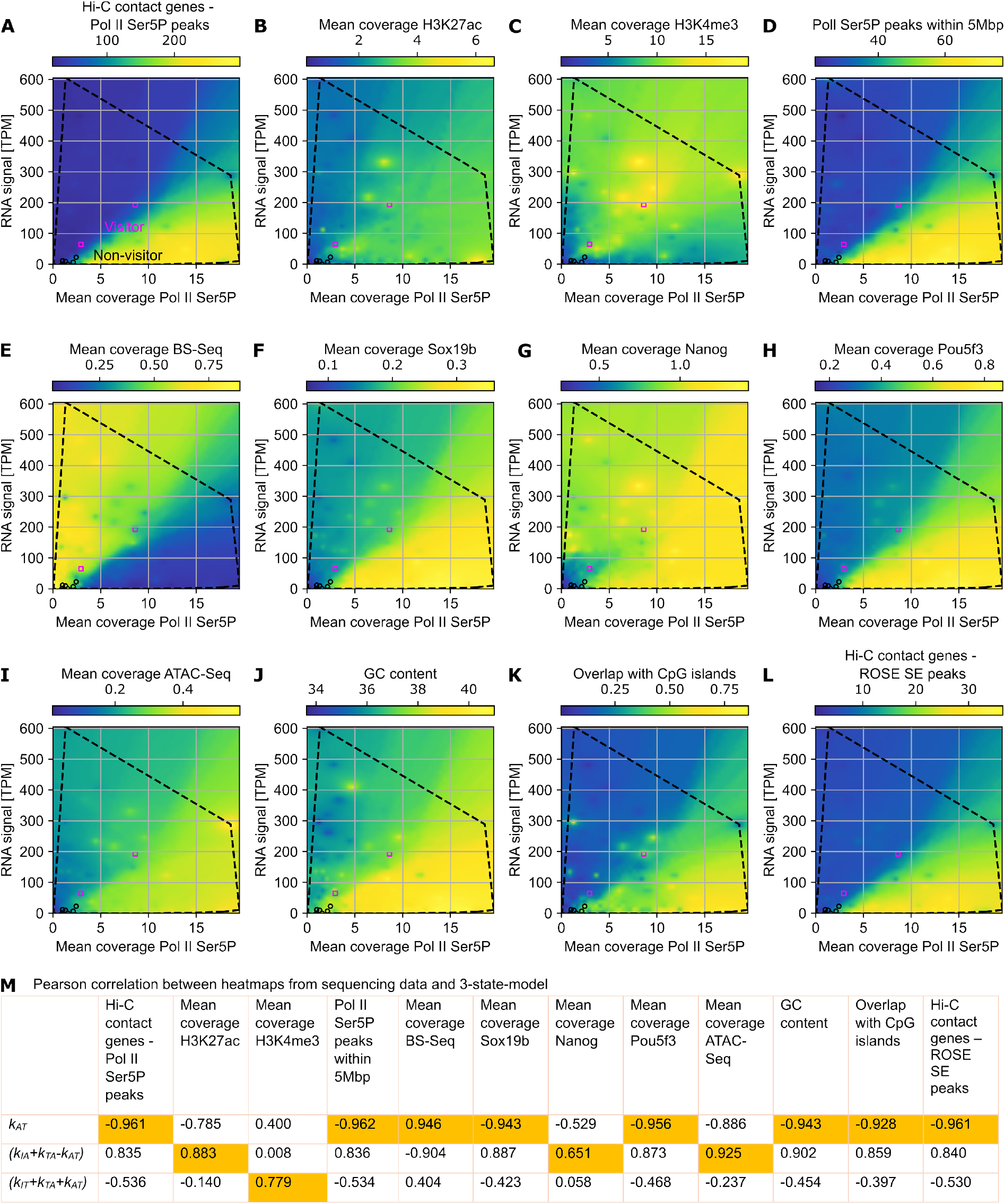
Gene maps for different genomic and epigenetic signals. Sequencing based data from 8,897 genes was used to generate locally averaged heatmaps, correlating genomic and epigenetic features with RNA levels and local Pol II Ser5P recruitment. Panel M shows Pearson correlation between sequence-based, genome wide maps and maps corresponding to rates and rate combinations in the three-state model.

**Fig. S9:**
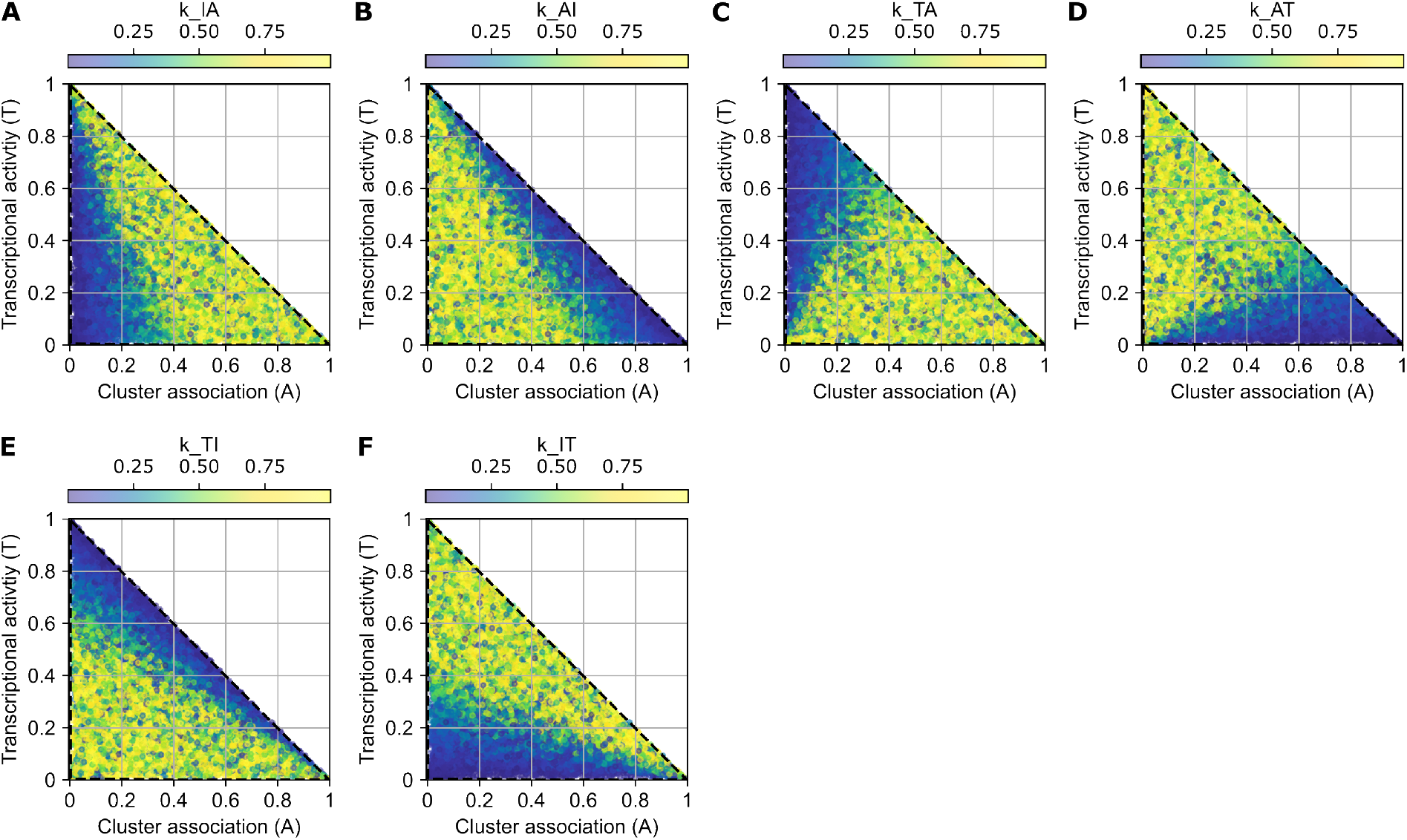
Scatter plot of solutions in the three-state model for gene activation. 100,000 randomly sampled rate combinations *k_i,j_* and resulting steady-state solutions were used to populate the gene map. Each dot corresponds to the steady state probabilities for cluster-associated *A* and transcriptionally active *T* states resulting from one parameter combination. Colors in A-F encode one of the six rates underlying each solution.

**Fig. S10:**
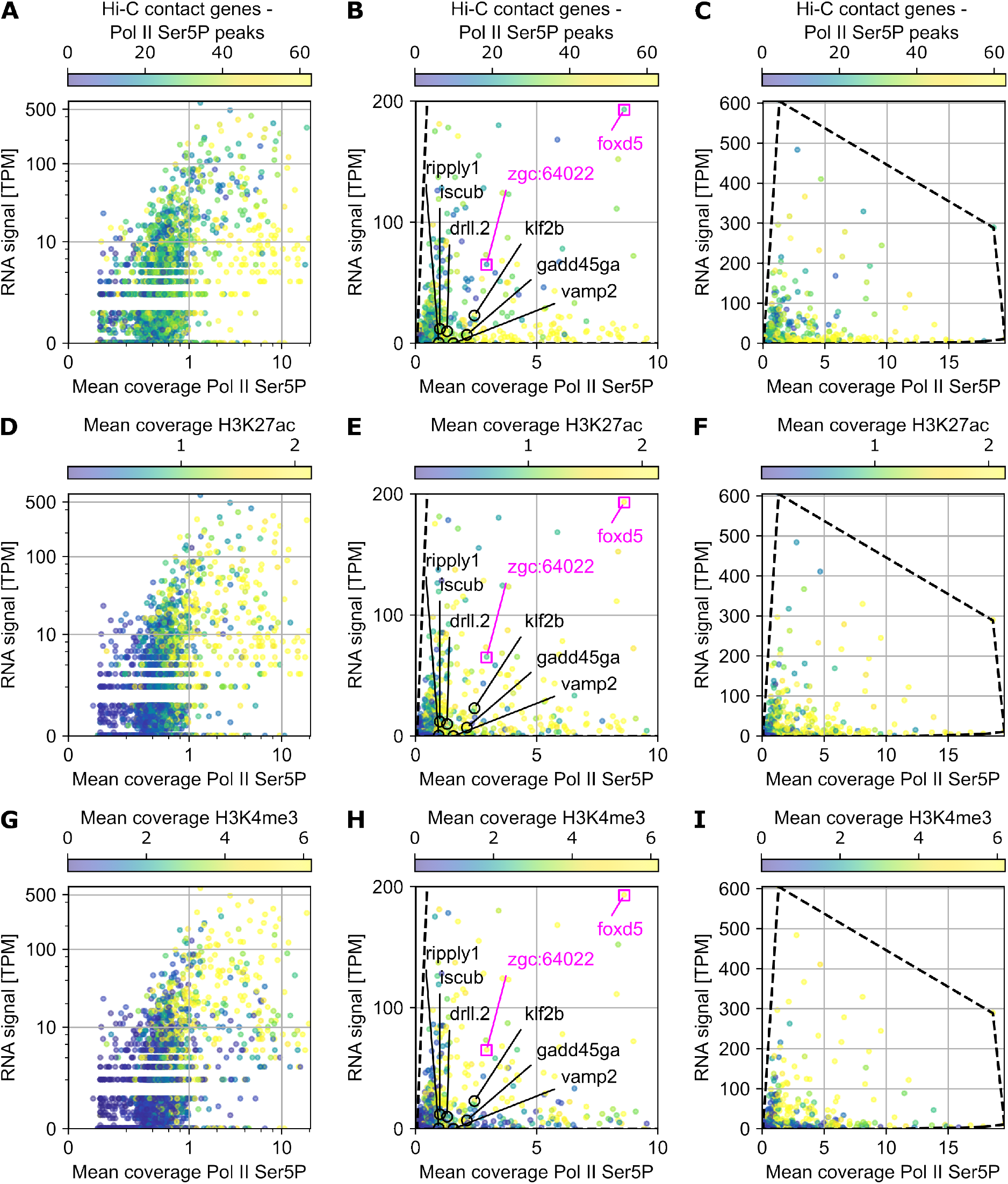
Scatter-plot version of the sequence-based gene map. Scatter plots of analyzed genes in RNA versus Pol II Ser5P map. Colors encode summed Hi-C contacts to surrounding Pol II Ser5P peaks, H3K27ac and H3K4me3 signals. Log-log plots (A, D, G) and zoomed-in section (B, E, H) for easier visualization. Full region covered by genes shown in C, F and I.

**Fig. S11:**
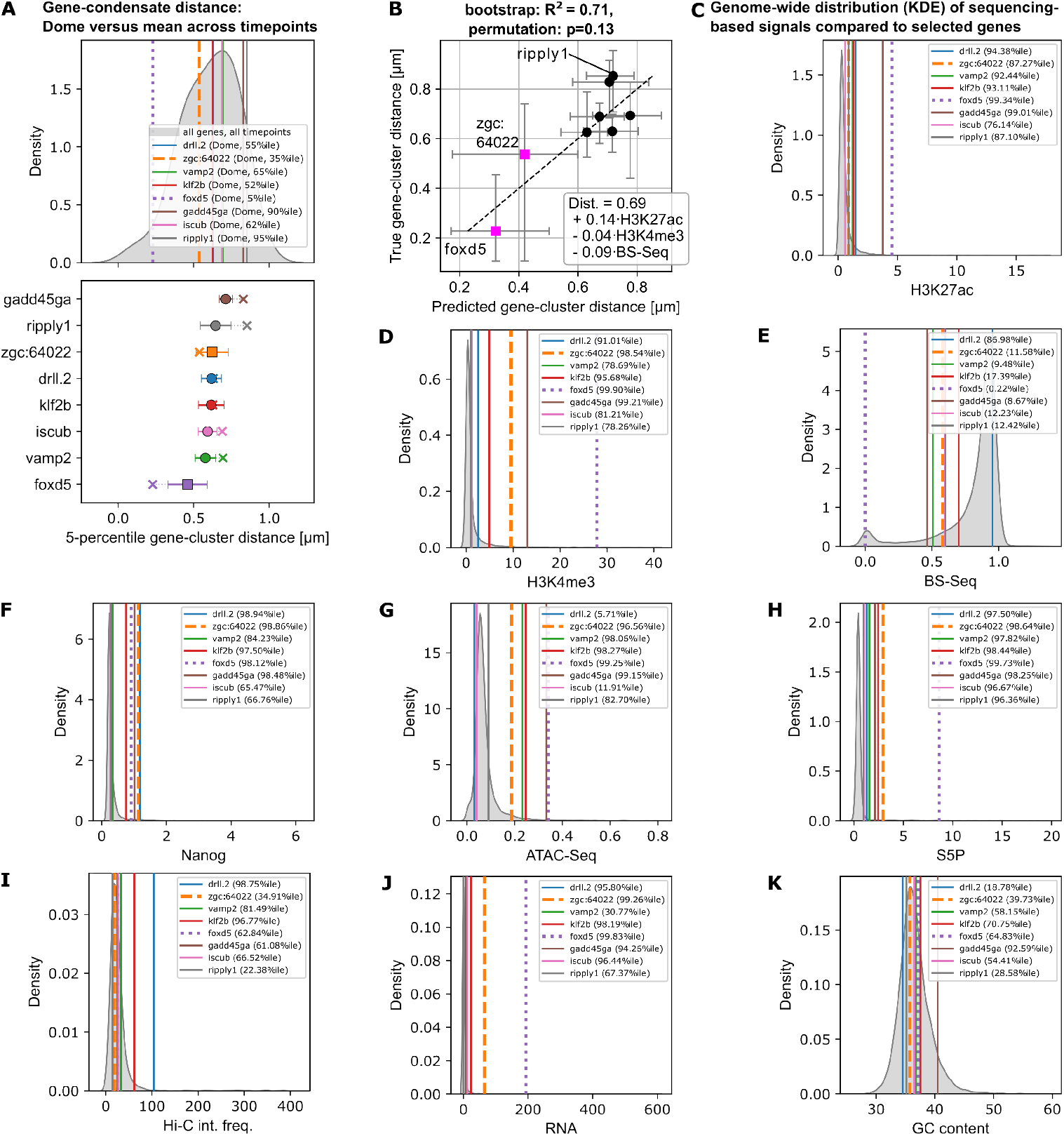
Predictions and genome-wide comparison of sequencing-based signals for selected genes. A) At dome stage, *foxd5* shows the strongest shift toward a low gene–cluster distance, both relative to the mean across all genes and stages (gray) and to its own distribution across stages (purple). *ripply1* shows the strongest shift toward a high gene–cluster distance. Positions and shifts for the remaining six genes are shown for comparison. B) A linear combination of H3K27ac, H3K4me3, and BS-seq signal at dome stage is compared against the eight microscopically measured gene–cluster distances. Genes with a reduced gene–cluster distance (purple) separate from genes with an increased or largely unchanged distance (see panel A). Significance was assessed by bootstrapping (5,000 resamples of the gene–cluster distance) combined with a permutation test on the true y values, giving a bootstrap *R*^2^ and permutation p-value. The fit captures the general trend but does not reach statistical significance (*R*^2^ ≈ 0.73*, p* ≈ 0.13). C–K) Genome-wide distributions of sequencing-based signals, visualized as kernel density estimates. Values for the selected genes with dome-stage microscopy data are shown as vertical lines and quantified by percentile.

